# Sequential physio-molecular thresholds and a conserved individual onset of terminal decline define healthspan and routes to longer life

**DOI:** 10.64898/2026.12.10.772606

**Authors:** Alibek Moldakozhayev, Albina Tskhay, Kejun Ying, Saleem A. Al Dajani, Armand Ovanessians, Glen Pridham, Uri Alon, Jeremy M. Van Raamsdonk, Vadim N. Gladyshev

**Affiliations:** Division of Genetics, Department of Medicine, Brigham and Women’s Hospital, Harvard Medical School, Boston, MA, USA; Broad Institute of MIT and Harvard, Cambridge, MA, USA; Department of Health Sciences, Sargent College of Health and Rehabilitation Sciences, Boston University, Boston, MA, USA; Department of Neurology and Neurological Sciences, Stanford University School of Medicine, Stanford, CA, USA; Knight Initiative for Brain Resilience, Wu Tsai Neurosciences Institute, Stanford University, Stanford, CA, USA; Department of Civil and Environmental Engineering, Massachusetts Institute of Technology, Cambridge, MA, USA; Beth Israel Deaconess Medical Center, Beth Israel Lahey Health, Harvard Medical School, Boston, MA, USA; Department of Molecular Cell Biology, Weizmann Institute of Science, Rehovot, Israel; Sagol Institute of Longevity Research, Weizmann Institute of Science, Rehovot, Israel; Department of Neurology and Neurosurgery, McGill University, Montreal, QC, Canada; Metabolic Disorders and Complications Program, Research Institute of the McGill University Health Centre, Montreal, QC, Canada; Brain Repair and Integrative Neuroscience Program, Research Institute of the McGill University Health Centre, Montreal, QC, Canada; Division of Experimental Medicine, Department of Medicine, McGill University, Montreal, QC, Canada

**Keywords:** Aging, Lifespan, Healthspan, Onset of Terminal Decline, Physiology, Caloric Restriction, Intermittent Fasting, Plasma Multiomics, Mice, Nonhuman Primates

## Abstract

Using over 4 million physio-molecular measurements, we longitudinally followed mice, nonhuman primates, and humans until death. In longer-lived cohorts, health declined later, and centenarians did not decline until their final years. On average, physiological and molecular traits co-varied and declined in a particular order. Individuals of each species, however, had a specific onset of terminal decline characterized by sharp, irreversible weight loss. This onset marked the end of healthspan, after which functions and co-varying traits declined faster and mortality doubled. Intermittent fasting postponed the onset in mice, and caloric restriction postponed the onset and slowed the decline. Metabolic flexibility, motor performance, and plasma lipids predicted only the onset; immune aging, lean mass, and plasma proteins mainly predicted lifespan; and early-life body weight and naïve CD8 T cells predicted both. Thus, the individual onset of terminal decline is a conserved feature of mammalian aging, and targeting it may extend healthy life.

GRAPHICAL ABSTRACT

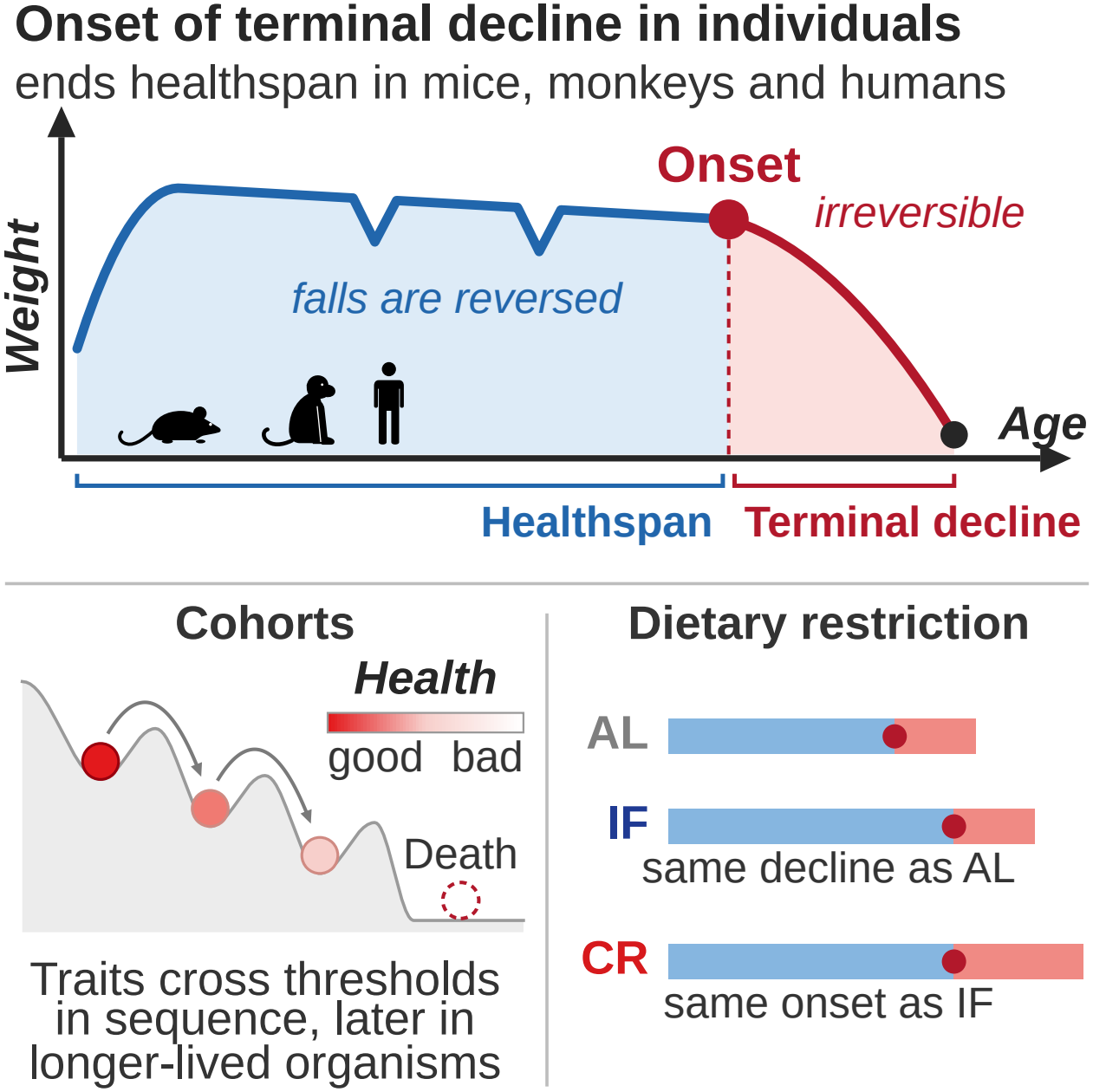

**HIGHLIGHTS:**

- Physio-molecular traits change in a particular order and co-vary during aging
- Mammals have a conserved onset of terminal decline at the individual level
- Individual onset of terminal decline marks the end of healthspan
- Dietary restriction delays the onset in mice; caloric restriction also slows decline

## INTRODUCTION

Analysis of lifespan is a standard way to assess whether an intervention extends lifespan, but this assay only records the time of death. A longevity intervention may extend lifespan by delaying the loss of a healthy state, by prolonging survival after that state is lost, or both. Survival curves alone cannot distinguish these effects.

The literature on longevity interventions reflects this ambiguity. Dietary restriction (DR), such as caloric restriction (CR) or intermittent fasting (IF), extends lifespan in many species^1–3^, including primates^4,5^, with effects that depend on sex and genetic background^6,7^. In rodents, DR lowers the rate at which mortality risk rises with age (Gompertz slope), while leaving baseline vulnerability unchanged, which is usually interpreted as slower aging^8^. However, in nematodes, a lower Gompertz slope was recently linked to a longer period of end-of-life decrepitude^9^. In flies, mortality risk falls to the restricted level within two days of DR, which points instead to a change in baseline vulnerability^10^. Deep phenotyping of mice likewise suggested that longevity interventions shift the baseline levels of measured traits without changing how fast they change^11^. At the same time, these are all summaries of populations, mostly measured at fixed ages, and they do not show which part of an individual life has changed.

Here we followed individual aging trajectories until death using longitudinal data in mice, nonhuman primates, and humans. We characterized the healthy state and its decline using the physiological traits and plasma molecules measured longitudinally in each cohort: body weight in all cohorts and, depending on the cohort, body composition, energy metabolism, voluntary activity, strength, frailty, body temperature, bladder function, blood cells, blood chemistry, and levels of plasma proteins, metabolites, and lipids. These traits declined in a particular order in mice and monkeys, and many declines were shared between them. In mice, decline started with the depletion of body structure and immune reserves, continued with the rise in frailty, and ended with falls in body temperature, voluntary activity, food intake, and bladder function. Plasma molecules also changed before death in a particular order and formed co-varying modules with physiological traits. These modules were linked in time: within mice, body size and composition predicted later changes in activity, energy use, and plasma lipids. On average, shorter-lived individuals went through the same decline as longer-lived ones, only earlier. This was observed for physiological traits in mice and rhesus monkeys, for body weight in humans, and for plasma proteins, metabolites, and lipids in mice. However, individuals in each species did not follow these gradual average changes: most of them maintained a stable, relatively healthy physiological state until a specific onset of terminal decline, after which they rapidly lost weight without recovery until death. Multiple physiological and molecular systems deteriorated faster after the onset than before it, indicating an accelerated loss of function during terminal decline. Locating the onset of terminal decline in individuals allowed us to divide the aging trajectory into two phases: the time before the onset of terminal decline, i.e., essentially a healthspan, and the terminal decline itself. Finally, we show how lifespan can be extended by affecting one or both of these phases.

## RESULTS

To follow aging trajectories leading to decline and, ultimately, death, we analyzed longitudinal data from mice, nonhuman primates and humans (**Figure 1A**). These included (i) genetically diverse female mice^12^ fed ad libitum (AL), fasted for one or two days per week (1D and 2D IF, respectively) or restricted in calories by 20% or 40% (20% and 40% CR, respectively) until natural death in the Dietary Restriction in Diversity Outbred mice (DRiDO) study^13,14,15^; (ii) C57BL/6J and UM-HET3 mice of both sexes in the Study of Longitudinal Aging in Mice (SLAM)^16,17^; (iii) AL rhesus monkeys of the Wisconsin CR study^4,5,18^, rhesus monkeys, common marmosets and vervets from the Primate Aging Database^19^; and (iv) two human cohorts from the Health and Retirement Study (HRS)^20^ and the UK Biobank^21,22^. Body weight was measured most often across species, ranging from every 7–10 days in DRiDO to visits years apart in HRS and the UK Biobank (**Figure 1A**). In each cohort, we first described how each measured trait changes, on average, as death approaches, and then examined the decline in individuals from their own weight records.

**Figure 1.**
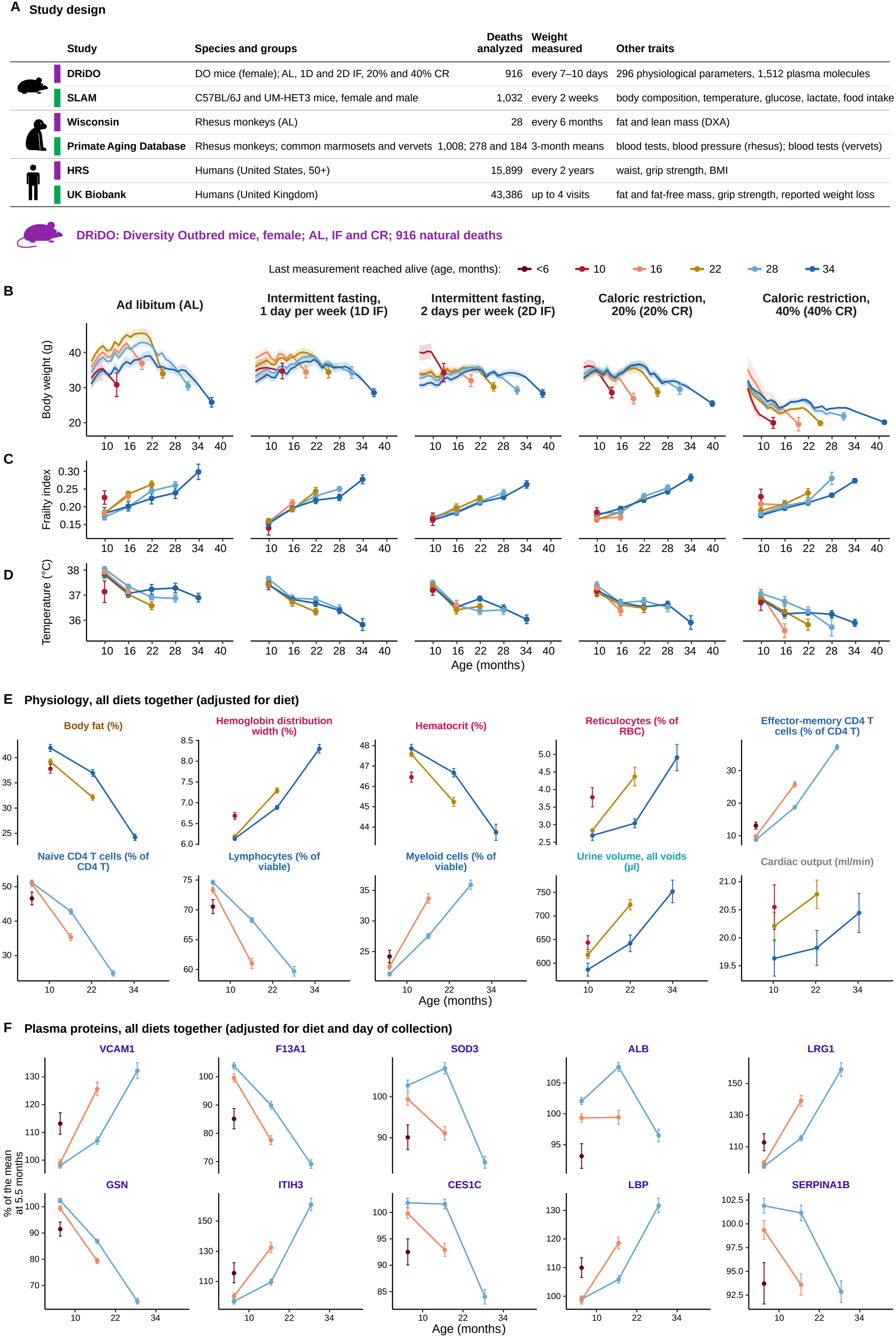
Longer-lived mouse cohorts reach the same physiological and molecular states later. (A) Cohorts analyzed, with the number of deaths analyzed, the interval between weight measurements and the other traits analyzed. DRiDO, Dietary Restriction in Diversity Outbred (DO) mice; SLAM, Study of Longitudinal Aging in Mice; HRS, Health and Retirement Study; AL, ad libitum; 1D and 2D IF, intermittent fasting for one or two days per week; 20% and 40% CR, caloric restriction; DXA, dual-energy X-ray absorptiometry. DRiDO physiological parameters: 167 traits, 22 single items of the frailty index and 107 gut microbiome features; plasma molecules: 637 proteins, 523 metabolites and 352 lipids, measured at about 5.5, 16.6 and 28.5 months of age. Deaths analyzed: natural deaths in DRiDO; deaths at 15 years of age or older (rhesus monkeys) or at the scaled old age of each species (marmosets and vervets) in the Primate Aging Database, whose weights and blood tests are averages over 3-month intervals; age-related deaths of AL monkeys in the Wisconsin study; decedents with weight measurements in HRS; decedents who did not die of external causes in the UK Biobank. Bar colors, data sources (purple, the first and green, the second cohort of each species); the species icons in the other figures have the color of their source and are labeled with the cohort. (B–D) Body weight (B), frailty index (C) and body temperature (D) of DO mice by age in each diet. Line colors, the last measurement the mice reached alive (key above B). (B) Mice that died from 10 months of age, grouped by age at death (10–16, 16–22, 22–28, 28–34 and ≥34 months, colored as the last frailty measurement before death). Each line follows the monthly mean weight (± SEM) of a group from 6 months of age to the start of its interval, when all of its mice were alive, and ends at the mean (± SEM) of their last weights (median 6 days before death), placed at the mean age at death. (C and D) Each line connects the means (± SEM) of mice that reached a given frailty measurement alive and died before the next one; the last line follows the mice that reached the last measurement. Only mice with a value at every measurement from 10 months of age up to their last were included, and mice that died within 7 days of their last measurement were excluded. n = 888 (B) and 856 (C and D) mice. (E) Ten parameters from the other assays, all diets together, adjusted for diet (value minus the mean of its diet at that measurement plus the mean of all mice at that measurement), in the units of each parameter (values released as ln or logit back-transformed); lines as in (C) and (D), groups with at least 5 mice. Immune cells were first measured at 5 months, before the diets began at 6 months (<6 in the key, mice whose last measurement came before the diets). Body fat, hemoglobin distribution width, hematocrit, reticulocytes, effector-memory and naïve CD4 T cells, lymphocytes, myeloid cells, urine volume and cardiac output each differed between mice that died before the next measurement and mice of the same diet alive at the next measurement (0.16–0.56 SD; Table S1C). Name colors, physiological groups as in Figure 2: body composition (DXA at about 10, 22 and 34 months), red blood cells (blood counts at 11, 23 and 35 months), immune cells (flow cytometry at 5, 16 and 28 months), bladder function (voiding assay at about 10, 22 and 34 months) and heart (echocardiography at about 10, 22 and 34 months). Cell types are given as % of their parent population (WBC, white blood cells; RBC, red blood cells). n = 864 (body composition), 856 (blood counts), 901 (flow cytometry), 732 (voiding) and 857 (echocardiography) mice. (F) The ten plasma features with the largest differences between mice that died before the next sample and mice of the same diet alive at the next sample (0.40–0.55 SD; p.adj ≤ 3 × 10⁻⁸; Table S1C), among the features measured in at least half of the samples, near-duplicates shown once (F13A1 for F13B, the other subunit of coagulation factor XIII); all ten are proteins, named by their gene symbols. All diets together, adjusted for diet and weekday of collection as in (E), as % of the mean of all mice at the 5.5-month sample (geometric means ± SEM). Plasma was collected at about 5.5 (before the diets began), 16.6 and 28.5 months of age; lines as in (C) and (D) (key; 100, 341 and 464 mice). n = 870–905 mice. p.adj, Benjamini–Hochberg adjustment within traits, frailty items, gut microbiome features, and plasma proteins, metabolites and lipids (linear models of the value in SD units of each measurement with diet, measurement and their interaction, and for plasma also diet × weekday of collection; standard errors clustered by box). The other 64 parameters with a difference (p.adj < 0.05) and 274 more plasma features (284 of 1,512 differed) are shown in Figure S1. See also Figure S1 and Table S1.

We first focused on the DRiDO study. DR extended median lifespan from 25.2 months under AL to 34.3 months under 40% CR^13^, and all ten pairwise differences in overall survival and maximum lifespan remained significant after accounting for housing boxes, the unit of randomization^13,14^ (**Table S1A**). Lifespan increased with the intensity of dietary restriction, the hazard ratio (HR) did not change significantly with age in any comparison, and deaths simply began to accumulate later (**Table S1A**). DR shifted deaths to later ages on average, but the survival curve does not show which part of individual life it extended.

### Longer-lived mouse cohorts reach the same physiological and molecular states later

Aging studies usually compare different animals of different ages, or the same animals at various ages. Animals of the same chronological age, however, may differ in their phenotypes and in how long they have left to live. We therefore tracked body weight (**Figure 1B)**, the frailty index^23^ (**Figure 1C)** and body temperature (**Figure 1D)** in each diet, grouping mice by the last measurement they reached alive so that each line follows a distinct subgroup of animals. If these traits depended only on age, the trajectories of these groups would overlap within each diet.

Instead, they were offset by lifespan, and mice that died earlier generally reached physiological states that longer-lived mice reached at later ages. Close to death, mice weighed on average 12% less than animals of the same diet that died later (**Figure 1B; Table S1B**). At a given age, mice that died before their next test had 10% less fat and 7% higher frailty than mice of the same diet that survived, whereas fasting glucose (+2%) and lean mass (+5%) differed less (**Table S1B**).

To test this across all measured traits, we compared mice that died before the next measurement with mice of the same diet that were alive at the next measurement for every DRiDO parameter measured three or more times. Mice that died before the next measurement differed from mice that lived in 77 of 296 parameters (66 of 167 traits, 8 of 22 single items of the frailty index and 3 of 107 gut microbiome features; p.adj < 0.05; **Table S1C**). Of the 30 largest differences, 0.26–0.56 SD, 28 were in red blood components (a wider distribution of red cell size and hemoglobin content, lower hematocrit and more reticulocytes), immune cells (more effector-memory and fewer naïve T cells, fewer lymphocytes and more myeloid cells), body composition (lower body fat and fat-to-lean ratio) and bladder function (more voids and a larger urine volume in a 4-hour voiding assay). With the difference between diets at each test removed, mice that died after each measurement had already reached values that longer-lived mice reached later (**Figures 1E** and **S1A**). This does not necessarily mean that shorter-lived mice stopped earlier on the same path: each line ends at the last measurement before death, which came up to a year before death, and longer-lived mice were measured at older ages, when these parameters had also changed with age. The difference between mice that died before the next measurement and mice that lived on did not depend on diet in 73 of the 77 parameters; it did in lean mass, the frailty index, cataracts and tremor (diet × death interaction, p.adj < 0.05; **Table S1C**). Plasma molecules demonstrated the same pattern. Mice that died before the next measurement differed from mice that lived in 284 of 1,512 plasma features (201 proteins, 72 metabolites and 11 lipids; p.adj < 0.05; **Table S1C**). Among the features, the largest differences, 0.40–0.55 SD, were in proteins: mice that died earlier had higher VCAM1, LRG1, ITIH3 and LBP and lower coagulation factor XIII (F13A1 and F13B), SOD3, albumin, gelsolin, CES1C and SERPINA1B (**Figures 1F and S1B**). Therefore, on average, mice that die earlier reach the same physiological and molecular states earlier.

### Physiological traits and plasma features cross their thresholds in a particular sequence before death

To understand whether physiological and molecular declines happen in a certain order, we expressed each available measurement as time before death and fitted a mixed model in which a trait changes, on average, from its age- and diet-matched level as death approaches. The matched level is the level expected for a mouse of the same age and diet that is not approaching death.

The change from this level grows exponentially as death approaches, and its time constant τ sets how early it starts: the larger τ, the earlier the change. To compare the timing of different traits, we took the time before death at which one tenth of the final change had been reached as the onset of the average change. We fitted this model to every trait measured three or more times, using the values released by the original study. These included 167 traits from body weight and composition, fasting and non-fasting glucose, metabolic cages (food and water intake, gas exchange, and walking, rearing and wheel running in the cage), voluntary wheel running over 36 hours, grip strength, rotarod (the time a mouse stays on an accelerating rotating rod), frailty, blood counts, blood immune cells by flow cytometry, echocardiography, acoustic startle and bladder function (the number and volume of urine spots left on blotting paper over 4 hours). Of the 167 traits, 96 changed before death (p.adj < 0.05), 92 of them with an onset within the measured range of 36 months before death (**Figure S2; Tables S2A and S2B**). Of the 22 single items of the frailty index, 12 changed before death, and so did 3 of the 107 gut microbiome features (**Figure S2**; **Table S2B**). Fitted in the same way, 665 of the 1,512 plasma features changed before death (336 proteins, 190 metabolites and 139 lipids; p.adj < 0.05), 653 of them with an onset within the measured range, 318 rising and 335 falling (**Figure S3**; **Table S2B**).

Physiological traits began to change at different times before death, and in each of them, the change accelerated as death approached (**Figures 2A–2F and S2**; **Tables S2A and S2B**). For example, the fraction of effector-memory cells among CD4 T cells started to rise 25.3 months before death and was 21 percentage points (95% CI 15–27) above the matched level at death (**Figure 2A**; **Table S2B**). The average weight of mice began to fall 19.6 months before death and was 7.1 g (19%; 6.3–7.9 g) below the matched level at death (**Figure 2B**; **Table S2A**). In stool sampled about every 6 months, *Escherichia* began to rise and two uncultured genera to fall 11– 17 months before death **(Figures 2C and S2**; **Table S2B**), whereas diversity and overall composition did not change. Frailty started to rise about 8 months before death (**Figure 2D**), and body temperature started to fall only in the last 2–3 months before death and fell by 1.8 °C (**Figure 2E**). Food intake began to fall only in the last month and fell by 64% (**Figure 2F**).

**Figure 2.**
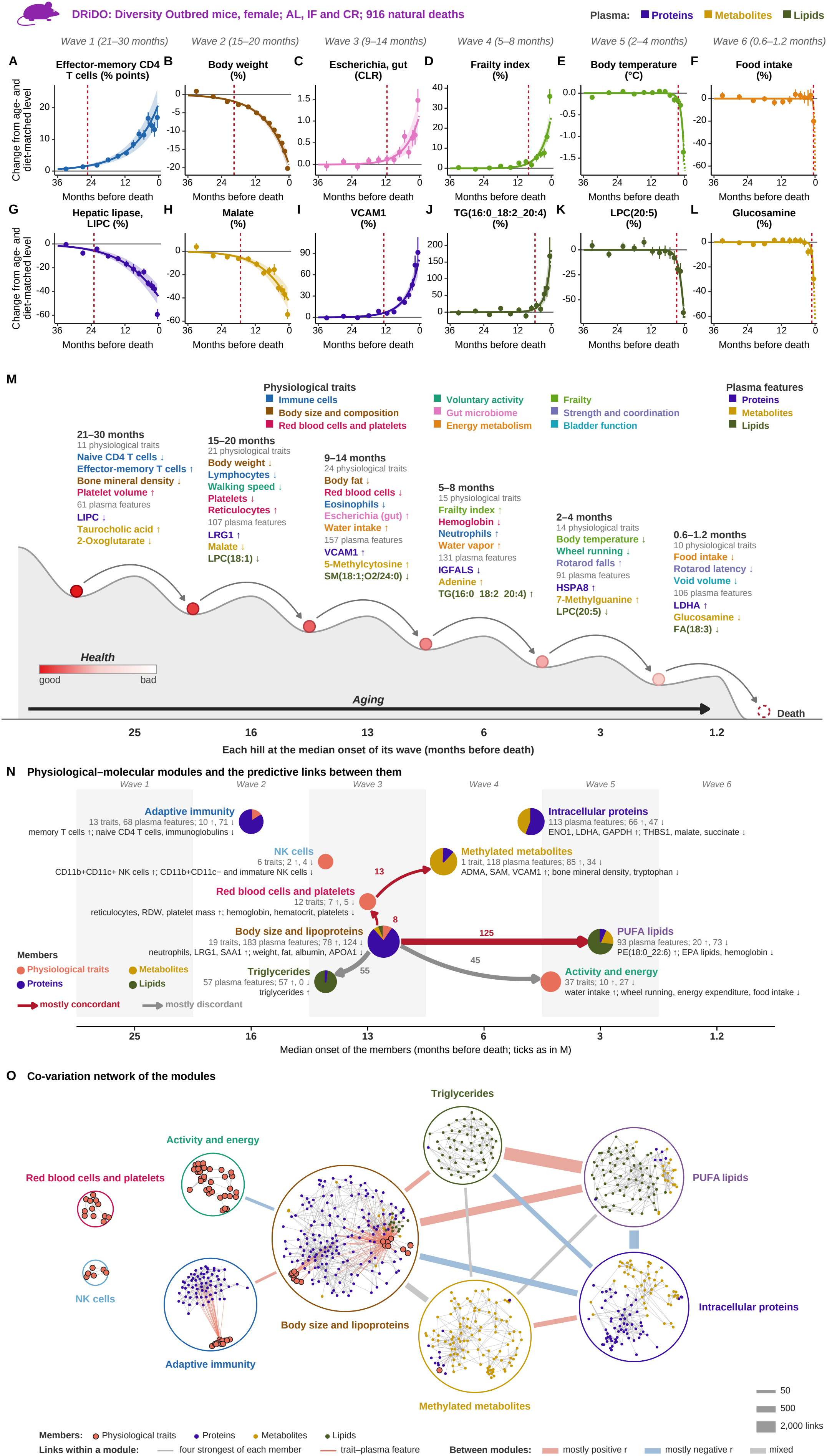
Physiological traits and plasma features cross their thresholds in a particular sequence before death and form co-varying modules. (A–L) Change from the age- and diet-matched level by months before death of one physiological trait (A–F) and one plasma feature (G–L) from each of the six waves of (M), all diets together; columns, waves, the earliest on the left: effector-memory CD4 T cells (A; % of CD4 T cells), body weight (B), Escherichia in the gut microbiome (C; centered log-ratio, CLR), frailty index (D), body temperature (E), food intake (F; metabolic cages), hepatic lipase (G; LIPC), malate (H), VCAM1 (I), the triglyceride TG(16:0_18:2_20:4) (J), the lysophosphatidylcholine LPC(20:5) (K) and glucosamine (L). Points, means (± SEM) in bins of time before death of values minus the fitted non-terminal part of the model; line and band, fitted change B·exp(−t/τ) with 95% CI, dotted where extrapolated beyond the latest bin; red dashed line, onset of the average change (10% of the change at death), which is not the onset of individual mice (Figure 5). Colors, physiological groups (A–F) and plasma proteins, metabolites and lipids (G–L; key at the top). Body weight and frailty index, % of the matched level in the last 6 months of life; food intake, % of the matched level near death; body temperature, °C; effector-memory CD4 T cells, percentage points (from the released logit values at the matched level near death); plasma features, % of the matched level (log2 values back-transformed). n = 916 (A, B and L), 891 (C), 914 (D and E), 915 (F, J and K), 660 (G), 910 (H) and 905 (I) mice. (M) The sequence of terminal changes, drawn as a ball moving down a cascade of basins (schematic). The 92 DRiDO traits and 3 gut microbiome features with an onset of the average change within the measured range (36 months or less before death) were grouped into six waves by k-means clustering of the logarithm of the onset (k = 6, started at the quantiles; the onsets form a continuum, which the waves divide, STAR Methods); the microbiome features and the 653 plasma features with an onset within the measured range joined the nearest wave. Each basin is one wave, and the hill after it, the threshold, stands at the median onset of the wave (months before death, axis; hills evenly spaced); above each hill, the range of the onsets of its wave, its numbers of physiological traits and plasma features and its named traits and features. After the last hill the ball falls to death (white, dashed). The ball is paler and the basins are shallower after each threshold; arrow at the bottom, aging; ball color and key on the left, health, from good (red) to bad (white). Named in each wave, some of the traits whose onset was most certain (95% CI of the onset between the median onsets of the neighboring waves; 68 of the 95), colored by physiological group, and below them three of the most certain plasma features (293 of the 653), including those of (G)–(L), colored by type (keys at the upper right; proteins named by their gene symbols), with the direction of their change. Effector-memory T cells, CD4 and CD8; body fat, % of tissue mass (DXA); water vapor, water vapor output in the metabolic cage; void volume, volume of primary voids. Only the grouping, the ranges, the medians, the numbers and the named traits and features come from the data. Every onset is given in Figures S2 and S3 and Table S2B; the four traits with an onset beyond the measured range (naïve CD8 T cells, 53 months; energy expenditure in the light phase, 46 months; NKG2D⁺ CD8 T cells and VCO₂ in the light phase, 37 months) are given in Table S2B only. (N) Modules of co-varying physiological traits and plasma features on the onset axis of (M), and the predictive links between them. The 92 traits and 653 plasma features with an onset within the measured range were correlated across mice (deviations from the average terminal change, standardized within trait, plasma sample and diet, and for plasma also weekday of collection; physiological tests assigned to the nearest plasma sample; Pearson r over 2,452 mouse-samples); pairs with |r| ≥ 0.2 and p.adj < 0.001 (Benjamini–Hochberg across all pairs) formed a graph, whose communities were found by consensus Louvain clustering (200 runs): 9 modules with 88 traits and 632 plasma features. Each module is drawn at the median onset of its members (ticks at the median onsets of the waves of M; log scale between them) as a pie of its members (physiological traits, proteins, metabolites and lipids; area by number), with the number of members, how many rise (↑) and fall (↓) before death, and examples of each, rising first: physiological traits, then the best-known plasma features among the most connected third of the module (EPA lipids, lipids with a 20:5 chain); names in the module color. Arrows, within-mouse predictive links between members of two modules, tested as in Figures S4B and S4C for every ordered pair of traits and plasma features (384,915 pairs; Benjamini–Hochberg across all), with p.adj < 0.001 (735 links), shown for module pairs with at least 8 links and at least 1.5 times the overall rate of links; width and number, links between the two modules; red, mostly concordant (at least 60%); gray, mostly discordant. Body size and lipoproteins → PUFA lipids, 125 links (113 concordant); → triglycerides, 55 (none concordant); → activity and energy, 45 (19); → red blood cells and platelets, 8 (8); red blood cells and platelets → methylated metabolites, 13 (13). Modules and links within each diet are shown in Figures S4D and S4E, and module scores by age, time before death and lifespan quartile in Figures S5U and S5V. All modules and links are given in Table S2C. (O) Co-variation network of the modules of (N). Nodes, the 720 module members (88 physiological traits, outlined, and 632 plasma features), colored by type as in (N); edges, correlations with p.adj < 0.001 and |r| ≥ 0.2, as in (N) (17,257 pairs among the members, 10,813 within modules). Within each module, the four strongest edges of each member (gray) and every edge between a physiological trait and a plasma feature (coral; 231: 206 in body size and lipoproteins, 24 in adaptive immunity and 1 in methylated metabolites) are drawn; between modules, one band for each pair with at least 30 edges (width, number of edges; red, at least two-thirds with r > 0; blue, at most one-third; gray, mixed). Each module is laid out separately (Fruchterman–Reingold on |r|; distances from the center equalized by rank, disc area proportional to the number of members), and the discs are placed so that the bands do not cross other modules. See also Figures S2–S5, Table S2 and Video S1.

Plasma features also began to change at different times: hepatic lipase (LIPC) began to fall 23.0 months before death and fell by 44% by death (**Figure 2G**), and malate started to fall 17.3 months before death and fell by 43% (**Figure 2H**). VCAM1 rose from 12.7 months before death, by 83% by death (**Figure 2I**), and the triglyceride TG(16:0_18:2_20:4) from 5.8 months, by 186% (**Figure 2J**). The lysophosphatidylcholine LPC(20:5) and glucosamine began to fall only in the last 2.9 and 1.2 months, by 69% and 62%, respectively (**Figures 2K and 2L**). Notably, these population-level onsets mix individual onsets and reflect the spread of individual declines.

Across all physiological parameters and plasma features, the population-level onsets formed a particular sequence of declines (**Figures S2 and S3**). Grouped by their onsets, together with the gut microbiome features that changed before death, the physiological traits declined in six major waves (**Figure 2M**), named below by the traits whose onset was the most certain. Their onsets did not fall into separate groups but formed a continuum (Hartigan’s dip test, p = 0.23), and the waves divide this continuum: six waves described the onsets best (gap statistic), and the three latest waves were the same with five, six or seven waves. Eleven traits changed 21–30 months before death (fewer naïve CD4 T cells, more effector-memory T cells, lower bone mineral density and larger platelets), 21 traits changed 15–20 months before death (lower body weight, fewer lymphocytes and platelets, slower walking in the metabolic cage and more reticulocytes), 24 traits changed 9–14 months before death (less body fat, fewer red blood cells and eosinophils, more gut *Escherichia* and higher water intake), 15 traits changed 5–8 months before death (a higher frailty index, less hemoglobin, more neutrophils and more water vapor output), 14 traits changed 2–4 months before death (lower body temperature, less wheel running and more immediate falls from the rotarod) and 10 traits changed only 0.6–1.2 months before death (lower food intake, a shorter time on the rotarod and a smaller volume of urine voided). The 653 plasma molecules (proteins, metabolites and lipids) with an onset within the measured range joined the nearest of these waves, 61, 107, 157, 131, 91 and 106 of them from the earliest wave to the latest. Among them were falling hepatic lipase and 2-oxoglutarate and rising taurocholic acid in the first wave, rising LRG1 and falling malate and LPC(18:1) in the second, rising VCAM1 and 5-methylcytosine and falling SM(18:1;O2/24:0) in the third, falling IGFALS and rising adenine and TG(16:0_18:2_20:4) in the fourth, rising HSPA8 and 7-methylguanine and falling LPC(20:5) in the fifth, and rising LDHA and falling glucosamine and FA(18:3) in the last.

Single components of the frailty index also changed in sequence (**Figures S2** and **S4A; Table S2B**). The 12 items that worsened before death did so at different times: alopecia and coat condition from about 2 years before death, palpable tumors from 12 months, tremor, kyphosis, gait disorders, the righting reflex and dermatitis from 6–9 months, and breathing, the menace reflex, body condition and piloerection only in the last 2–4 months.

For 68 of the 95 physiological traits and microbiome features and 293 of the 653 plasma features with an onset of the average change within the measured range, the 95% CI of the onset lay between the median onsets of the neighboring waves; the onsets of the others, such as forelimb grip strength (23.0 months before death; 95% CI 1.2–69.1) and the dark-to-light ratio of wheel-running time (25.3 months; 3.5–69.1), were too uncertain to place in one wave. In 50 bootstrap resamples of housing boxes, the onset of 49 of the 96 traits that changed before death stayed in the same window (more than 12, 6–12 or less than 6 months before death) in at least 80% of resamples (**Table S2B**). The order of groups was more stable: in the same resamples, the median onset of immune cells, body composition and red blood cells came before that of energy metabolism and of frailty and temperature in all 50 resamples, before voluntary activity (wheel running and walking) in 48 and before strength and coordination (grip strength and rotarod) in 42–44. Each system therefore stayed stable and then crossed its own threshold, in turn.

### Body weight and composition predict later changes in other mouse systems, and physiological traits and plasma features form co-varying modules

Because physiological systems changed at different times, an earlier change in one system could set off the later changes in others. We tested this within individual mice: for each pair of traits from different physiological groups, we asked whether the deviation of one trait at a measurement predicted the change of the other trait over the next 3–15 months, beyond its previous value, diet, and the time left before death. Of 5,334 pairs, 299 were linked at p.adj < 0.05 and 105 at p.adj < 0.001 (**Table S2C**), 96 of them between traits with an average onset within the measured range (**Figure S4B**). In 56 of the 96 links, a deviation of the predicting trait in the direction of its own terminal change predicted a later change of the other trait in the direction of its terminal change. For example, mice with body weight, bone mineral density, tissue mass, or fat values lower than others on the same diet later changed more in energy metabolism, in the direction observed before death (18 of 18 links), and mice with lower hemoglobin or wider red cell distribution later lost more naïve CD4 T cells. The strongest links mostly ran forward in the order of average onsets: the predicting trait changed first in 70 links, later in 24, and at the same time in 2 (sign test p = 2.2 × 10^−6^). This order, however, came mainly from body weight and composition, which changed early and predicted wheel running and walking speed, energy metabolism, and grip strength and time on the rotarod (54 of the 70 forward links), whereas the other 33 links ran forward and backward equally often (16 and 16). Red blood cell traits, for example, predicted immune traits that had changed earlier on average (6 of 8 links), and none of the 96 links started from an immune trait, although immune traits changed first. Links from body size to voluntary activity also ran against the direction of terminal changes: heavier mice later became less active, whereas both weight and activity fall before death (30 of 38 links). Thus, the systems are coupled within each mouse, but the changes before death do not form a chain started by the earliest change. Instead, the direction from earlier to later affected systems came mainly from body weight and composition.

Plasma features were also temporally linked within mice. Plasma was sampled at about 5.5, 16.6 and 28.5 months of age, and for each pair of features from different assays, we asked whether a feature that was higher or lower in a mouse than in other mice on the same diet at one sample predicted how another feature changed in that mouse by the next sample, 11–12 months later. Of 260,988 such pairs among the 653 plasma features with an onset within the measured range, 221 were linked at p.adj < 0.001 (**Figure S4C**; **Table S2C**). Of these 221 links, 145 were in the direction of the terminal changes, and most ran forward in the order of average onsets (134 forward, 83 backward and 4 at the same time; sign test p = 6.5 × 10⁻⁴).

To identify which physiological traits and plasma features vary together, we calculated how far each mouse deviated from the average terminal change for each trait and feature at each of the three plasma samples, matching physiological tests to the nearest sample. We then correlated these deviations across mice and grouped traits and features that were significantly correlated with each other (|r| ≥ 0.2 and p.adj < 0.001) into modules (**Figure 2N**). Nine modules held 88 of the 92 physiological traits and 632 of the 653 plasma features with an onset of the average change within the measured range, and the median onset of their members ranged from 16.1 months before death in adaptive immunity (13 T- and B-cell traits and 68 plasma proteins, mostly immunoglobulin chains) to 2.9 months in polyunsaturated (PUFA) lipids. In between were NK cells and triglycerides (median onset = 13.8 months), red blood cells and platelets (12.7 months), body size and lipoproteins (19 physiological traits, including body weight, fat and grip strength, and 183 plasma features, including apolipoproteins, coagulation and acute-phase proteins and albumin; median onset = 11.5 months), methylated metabolites (8.1 months), intracellular proteins and glycolysis (4.6 months) and activity and energy (4.0 months). Within modules, most correlations between a physiological trait and a plasma feature were in body size and lipoproteins (206 of 231) and adaptive immunity (24). Between modules, the most correlated pairs joined triglycerides and PUFA lipids (2,453 pairs, mostly positive). Both lipid modules were positively correlated with body size and lipoproteins and negatively with intracellular proteins. Activity and energy were negatively correlated with body size (**Figure 2O**).

We then tested links between traits and plasma features in both directions, together with the links within each, 384,915 pairs in all, of which 735 were linked at p.adj < 0.001. Physiological traits predicted later changes in plasma features about four times as often as the reverse (233 of 59,272 and 57 of 59,138 pairs; 208 of the 233 from body weight and composition), but links between physiological traits and plasma features ran forward and backward about equally often (143 and 138; sign test p = 0.81). The most frequent links between modules started from body size and lipoproteins and ran to PUFA lipids (125 links, 113 concordant), triglycerides (55, none concordant), activity and energy (45, 19 concordant) and red blood cells and platelets (8, all concordant). Red blood cells and platelets predicted methylated metabolites (13, all concordant; **Figure 2N**). Modules and links were mostly the same in each diet: rebuilt within each diet, six of the nine modules stayed largely together in every diet (95% of their members on average and at least 74% in each diet), whereas body size and lipoproteins split under 2D IF and 20% CR, NK cells under AL and 1D IF, and intracellular proteins under all except 20% CR (Figure S4D). Of the 735 links, 694 (94%) kept their direction in all five diets, and 28 (4%) differed between diets, mostly links of body fat and wheel running (**Figure S4E**). Thus, plasma molecules changed together with physiological traits in the same mice and, within mice, followed changes in body weight and composition.

### The changes in physiological traits and plasma features separate by age and superimpose by time before death

When mice were grouped into four lifespan quartiles, the mean body weight (**Figures S5A and S5B**) and frailty index (**Figures S5C and S5D**) of the quartiles diverged when plotted by age but superimposed onto one curve when plotted by months before death. The pattern was similar across diets, as illustrated by the example of body weight plotted by age and by months before death for each diet separately (**Figures S5E–S5N**). To test this in each physiological trait and plasma feature, we compared the shortest- and the longest-lived quartiles at the same age and at the same time before death, in units of the average change at death. At the same age, the shortest-lived quartile had changed more in 90 of the 92 physiological traits (p.adj < 0.05 in 58; median 0.34 of the change at death; **Figure 3A**) and in 636 of 648 plasma features (p.adj < 0.05 in 374; median 0.30; **Figure 3B**). At the same time before death, no trait or feature differed significantly between the quartiles (all p.adj > 0.98), and the differences were small (medians 0.03 and 0.02 of the change at death; **Figures 3A and 3B**; **Table S2D**). Taken together, the physiological traits separated by age and superimposed by time before death, and the difference was larger at the same age than at the same time before death in 90 of the 92 traits (**Figures S5O–S5Q**). The same was observed for 638 of the 648 plasma features (**Figures S5R–S5T**). Therefore, on average, longer-lived mice passed through a similar decline, just later.

**Figure 3.**
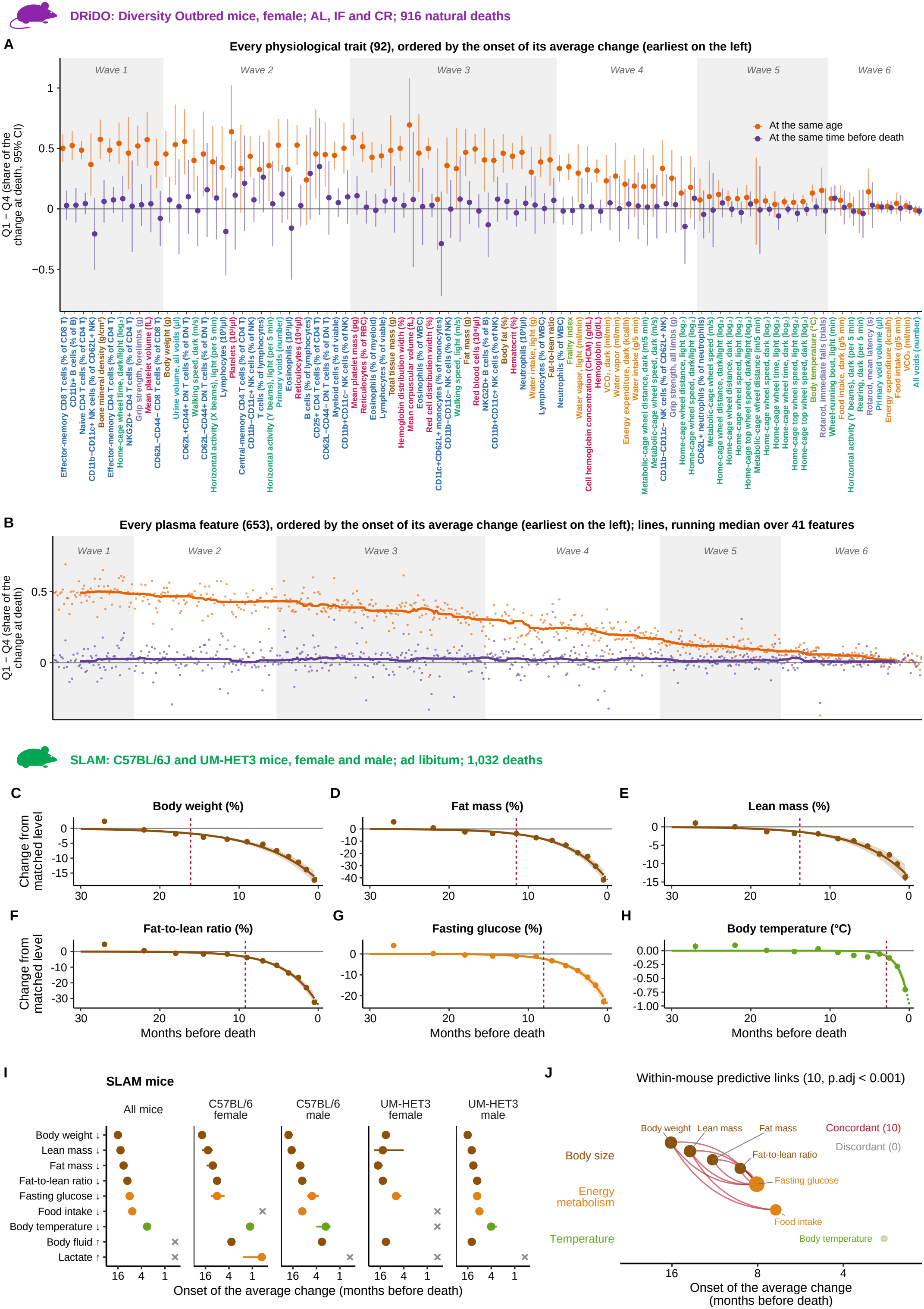
The changes in physiological traits and plasma features separate by age and superimpose by time before death, and terminal changes in the SLAM mouse cohort. (A and B) Difference between the shortest- and the longest-lived lifespan quartile (11–23 and 35–54 months) of DRiDO mice at the same age (orange) and at the same time before death (purple) in every physiological trait (A; 92) and plasma feature (B; 653) with an onset of the average change within the measured range, ordered by onset (earliest on the left; shading, the waves of Figure 2M). Values minus the fitted non-terminal part of the model were divided by the average change at death of each trait or feature (0, age- and diet-matched level; 1, average change at death), and the difference was estimated as a linear trend across the four quartiles, expressed as Q1 − Q4, among measurements in the same 3-month age bin or in the same bin of time before death (bins of Figure 2), in cells of quartile and bin with at least 10 measurements, with standard errors clustered by mouse. (A) Each trait with 95% CI; names colored by physiological group. (B) Each feature with both estimates (648; points) and the running median over 41 features (lines). At the same age, the shortest-lived quartile had changed more in 90 of the 92 traits (p.adj < 0.05 in 58; median 0.34 of the change at death) and in 636 of the 648 features (p.adj < 0.05 in 374; median 0.30); at the same time before death, in 63 traits and 431 features (p.adj < 0.05 in none; medians 0.03 and 0.02); Benjamini–Hochberg across traits and across features. The difference at the same age is smaller for traits with a late onset, which change only close to death. The quartiles by age and by time before death are shown in Figure S5. n = 857–916 mice per trait and 90–916 per plasma feature. (C–H) Change of body weight (C), fat mass (D), lean mass (E), fat-to-lean ratio (F), fasting glucose (G) and body temperature (H) before death in SLAM mice (C57BL/6J and UM-HET3, both sexes, fed ad libitum), all strains and sexes together with strain-and-sex-specific age curves; points, lines and colors as in Figure 2. Changes are shown as % of the age-, strain- and sex-matched level in the last 6 months of life, except body temperature (°C). n = 1,017 (C), 1,005 (D–F), 1,002 (G) and 587 (H) mice that died. The same parameters by strain and sex are shown in Figure S6, and by lifespan quartile in Figure S7. (I) Onset of the average change before death (t10; 95% CI from the profile likelihood of τ) of the nine SLAM parameters in all mice (with strain-and-sex-specific age curves) and in each strain and sex; arrows, direction of the change; colors, physiological groups; ×, no terminal change in that group (95% CI of the change at death including 0, or τ at the upper end of the grid). n = 1,017 (body weight), 1,005 (body composition), 1,015 (food intake), 1,002 (glucose), 870 (lactate) and 587 (body temperature) mice that died. (J) Within-mouse predictive links between SLAM traits of different physiological groups, drawn as in Figure S4B: the 7 traits with a terminal change in all mice (I), placed by the onset of their average change (x axis, log scale) and group (y axis); point size, number of links; pale point, no link. Arrows, links: the deviation of trait A predicted the change of trait B 3–6 months later, beyond the previous value of B, strain and sex, age and the time left before death (values averaged by month of age, as deviations from the mean of the same strain and sex in the same 3-month age band; standard errors clustered by cage), with p.adj < 0.001 (10 of the 28 pairs of traits from different groups and assays, Benjamini–Hochberg across the 28; 13 with p.adj < 0.05); all 10 concordant (red; as in Figure S4B). n = 957–1,012 mice per linked pair. Every pair tested is given in Table S3B. See also Figures S5–S7 and Tables S2 and S3.

We next tested whether co-varying modules followed the time before death or age. To track each module as a whole, we scored it in each mouse at each of the three available plasma samples as the average of the standardized values of its members, with members that ran opposite to the rest of the module flipped in sign, and with the score oriented to rise with age (**Figure S5U**; **Table S2E**). At the same age, the scores of red blood cells and platelets and methylated metabolites were higher in shorter-lived mice (r = 0.28 and 0.16 across the four lifespan quartiles), whereas at the same time before death they differed little (r = −0.04 and 0.01), so these modules changed with the time before death. The scores of triglycerides, PUFA lipids, and activity and energy differed little at the same age (r = −0.04, −0.02 and −0.02) but were lower in shorter-lived mice at the same time before death, when these mice were younger (r = −0.24, −0.10 and −0.13), so these modules changed with age (**Figures S5U and S5V**). Body size and lipoproteins changed mainly with the time before death (r = 0.23 at the same age and −0.10 at the same time before death), NK cells mainly with age (r = 0.11 and −0.26), and adaptive immunity with both (r = 0.10 and −0.09). When the scores were modeled on age and time before death together, time before death explained 13–20% of the variance of red blood cells and platelets, methylated metabolites, and body size and lipoproteins beyond age (age explained 0.1–1.2%), and age explained 1.6–9.0% of the variance of NK cells, triglycerides, PUFA lipids, and activity and energy (time before death explained 0.3–1.8%; **Table S2E**). Thus, some modules of co-varying physiological traits and plasma features followed age, while others followed the approach to death.

### Terminal changes in the SLAM mouse cohort

To test whether these findings hold in another cohort, we analyzed SLAM^16,17^, in which 1,032 of 2,581 C57BL/6J and UM-HET3 mice of both sexes fed AL were longitudinally followed until death. On average, their traits changed before death in an order similar to that in DRiDO (**Figures 3C–3I; Table S3A**). Body weight reached a tenth of its terminal change (the onset of the average change) 16.1 months before death and fell by 6.8 g (17%; 95% CI 5.9–7.6 g; **Figure 3C**), which is close to the 19.6 months and 7.1 g fall in animals from the DRiDO study. Body weight decline was followed by lean mass (13.8 months), fat mass (11.5 months; **Figures 3D** and **3E**), the fat-to-lean ratio (9.2 months; **Figure 3F**), fasting glucose (8.1 months; **Figure 3G**), food intake (6.9 months) and body temperature (2.9 months; **Figure 3H**). Unlike in DRiDO, lean mass and glucose also fell before death, by 2.9 g and 34 mg/dl, respectively. Food intake fell by 7% overall and only in males, body fluid rose in C57BL/6 mice and UM-HET3 females but fell in UM-HET3 males, and lactate changed only in C57BL/6 females (**Figure 3I; Table S3A**). The order was largely similar in each strain and sex (**Figures 3I and S6A–S6I**). Within individual mice, body size and composition were again linked to energy metabolism, here represented by fasting glucose and food intake (13 of 28 pairs of traits at p.adj < 0.05, all in the direction of the terminal changes; **Figure 3J**; **Table S3B**). As in DRiDO, mice with lower body weight, fat mass, lean mass or fat-to-lean ratio later had lower fasting glucose and ate less (7 links), but unlike in DRiDO, the links also ran the other way, from fasting glucose and food intake to later body size and composition (6 links). Body temperature was not linked to any trait. On average, mice with shorter lifespans passed through the same decline earlier for body weight (**Figures S7A** and **S7B**), the fat-to-lean ratio (**Figures S7C** and **S7D**), fat mass (**Figures S7E** and **S7F**), lean mass (**Figures S7G** and **S7H**), fasting glucose (**Figures S7I** and **S7J**), and body temperature (**Figures S7K** and **S7L**).

### Monkeys show a similar terminal decline, and each system crosses its threshold in turn

We next asked whether monkeys, whose lives last decades, show the same terminal changes. To test this, we analyzed the Primate Aging Database^19^, which holds body weights and blood tests recorded during routine care of primates at several centers. Causes of death were not recorded, so we analyzed the 1,008 Indian-origin rhesus monkeys from five centers that died at 15 years of age or older. Relative to the age- and sex-matched trajectory of each monkey, body weight reached a tenth of its terminal change (the onset of the average change) 6.8 years before death and fell by 0.77 kg (95% CI 0.48–1.07 kg) by death, 7.7% below the matched level (**Figure 4A; Table S4A**). By center, the fall ranged from 5–6% to 16–17%. Of 51 blood and physiological measurements recorded in enough monkeys to be fitted, 25 changed before death (**Figures 4B–4K and S8A–S8O; Table S4A**). Glucose rose first (10.5 years before death, in males only), followed by body weight (6.8 years), diastolic blood pressure (6.7 years), the neutrophils (**Figure 4B**), the ratio of blood urea nitrogen (BUN) to creatinine and the fall in lymphocytes and monocytes (5.5–6.4 years). Red blood cell indices, hemoglobin, hematocrit, albumin, total protein and calcium fell 2–3 years before death (**Figures 4C–4F**), white blood cells rose and cholesterol fell in the last 2 years (**Figures 4G and 4H**). The lymphocyte fraction, basophils and red blood cells fell, and alkaline phosphatase and BUN rose in the last 1.2 years (**Figures 4I and 4J**). Creatinine, liver enzymes, potassium, triglycerides and rectal temperature did not have terminal changes. Sixteen of the 25 measurements changed in both sexes, including body weight, the BUN-to-creatinine ratio, mean corpuscular volume, mean corpuscular hemoglobin, hemoglobin, hematocrit, the red blood cell count and the lymphocyte fraction, whereas the rise in glucose was confined to males and the changes in the neutrophil and monocyte fractions to females (**Figure 4K**). Within single monkeys, 33 of 281 pairs of measurements from different groups were linked at p.adj < 0.05, and only 12 of them in the direction of the terminal changes; the largest set, 11 links, ran between red-cell measures and plasma proteins, all in the negative direction (**Figure S8P; Table S4B**).

**Figure 4.**
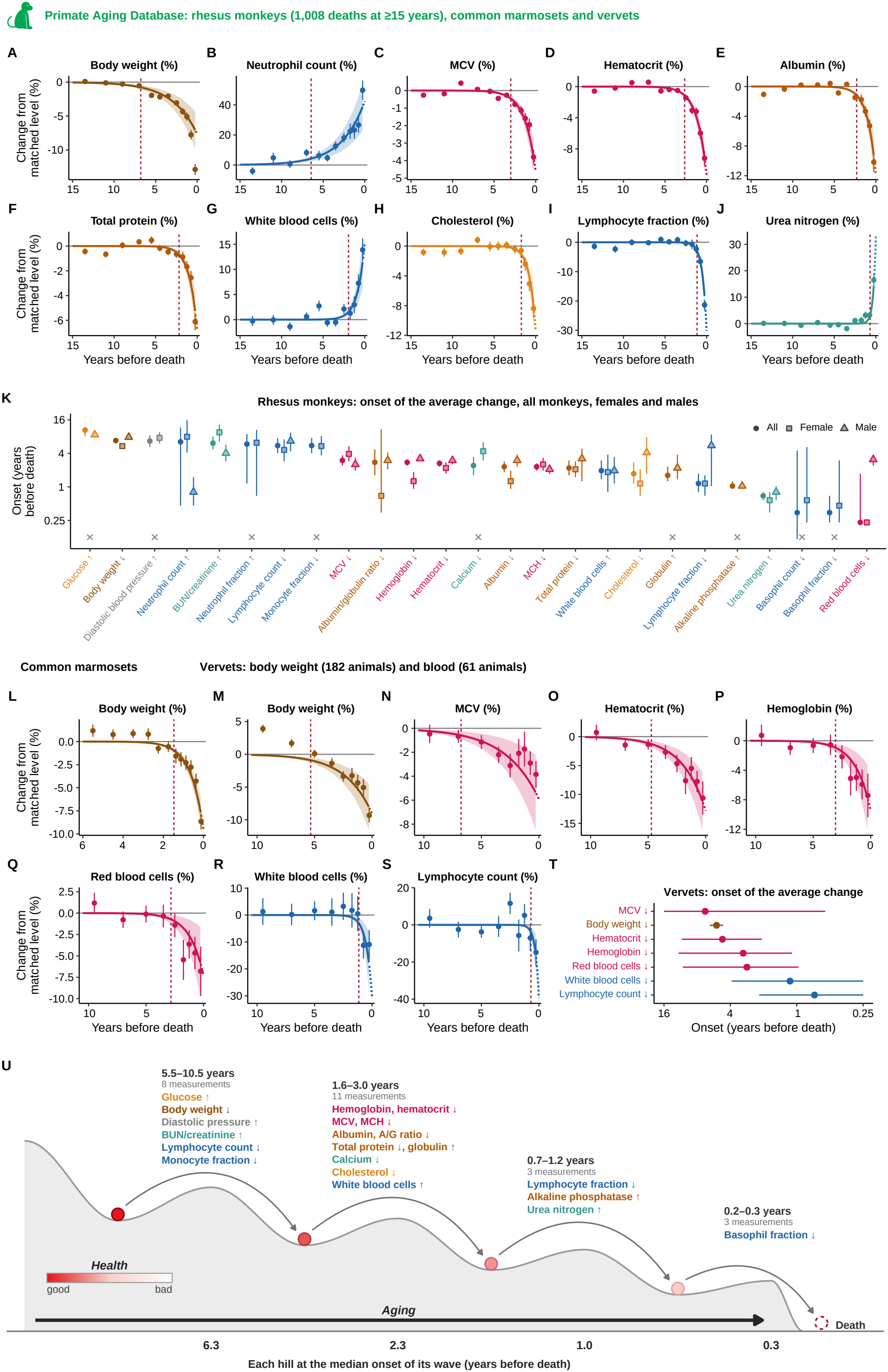
Monkeys show a similar terminal decline, and each system crosses its threshold in turn. (A–K) Rhesus monkeys of the Primate Aging Database that died at 15 years of age or older (Indian origin, five centers; measurements from 10 years of age, averaged over 3-month intervals). (A–J) Change of body weight (A), neutrophil count (B), mean corpuscular volume (C; MCV), hematocrit (D), albumin (E), total protein (F), white blood cells (G), cholesterol (H), lymphocyte fraction (I; % of white blood cells) and urea nitrogen (J; BUN) before death, all monkeys together with center, sex and sex-specific age curves, ordered by onset: body weight and the nine other measurements with the strongest terminal change (largest ratio of the change at death to its SE), near-duplicates shown once (hemoglobin and red blood cells with hematocrit, MCH with MCV, albumin-to-globulin ratio with albumin, fractions with counts of the same cells). Points, means (± SEM) in bins of years before death (at least 20 measurements) of values minus the fitted trajectory of each monkey without the terminal change (fixed effects, random intercept and age slope); lines and colors as in Figure 2. Changes are shown as % of the mean fitted age- and sex-matched level at the last measurement. The other 15 measurements with a terminal change are shown in Figure S8, and every measurement by lifespan quartile in Figures S8Q and S8R. n = 900 (A), 158 (B), 283 (C), 324 (D), 309 (E), 373 (F), 328 (G), 342 (H), 314 (I) and 371 (J) monkeys. (K) Onset of the average change before death (t10, years; 95% CI from the profile likelihood of τ) of the 25 of 51 measurements with a terminal change, in all monkeys (circles), females (squares) and males (triangles), ordered by the onset in all monkeys; arrows, direction of the change; colors, physiological groups; ×, no terminal change in that sex (95% CI of the change at death including 0). n = 64–900 monkeys per measurement (Table S4A). (L–T) Common marmosets (L; body weight, 270 animals) and vervets (M–S; body weight, 182 animals, and the six blood measurements with a terminal change within the measured range, 61 animals with blood tests) of the Primate Aging Database that died at the scaled old age of each species: change from the age- and sex-matched level (% of the level at the last measurement) by years before death, fitted as for rhesus monkeys with ages and the τ grid scaled to the lifespan of each species (STAR Methods); vervet blood measurements ordered by onset. Points, means (± SEM) in bins with at least 10 measurements; lines and colors as in (A)–(J). (T) Onset of the average change (t10, years; 95% CI) of the seven vervet measurements of (M)–(S). Vervet chloride, with an onset 16 years before death, beyond the measured range, is given in Table S4A. (U) The sequence of terminal changes in rhesus monkeys, drawn as in Figure 2M (schematic): the 25 measurements of (K) grouped into four waves by k-means clustering of the logarithm of the onset (k = 4, the number with the highest gap statistic; STAR Methods), with the range of the onsets and the number of measurements of each wave above its hill; hills at the median onsets (years before death; evenly spaced). Named, the measurements whose onset was most certain (21 of the 25; as in Figure 2M), related measurements paired on one line, with the direction of their change, colored as in (K) (glucose rose in males only; A/G, albumin-to-globulin ratio; BUN, blood urea nitrogen; MCH, mean corpuscular hemoglobin; MCV, mean corpuscular volume). See also Figure S8 and Table S4.

Two other species, common marmosets and vervets, had more than 100 deaths at old age with enough weights, while no other species in the Primate Aging Database had more than 52 such deaths. With the age limits and time parameters scaled to the lifespan of each species, body weight fell by 9.6% in marmosets and 9.1% in vervets by death, reaching a tenth of its terminal change 1.5 and 5.3 years before death (**Figures 4L and 4M**). In the 61 vervets with blood tests, 8 of 43 measurements changed before death (**Table S4A).** Red blood cell indices changed before white blood cells and lymphocytes: mean corpuscular volume changed from 6.8 years (**Figure 4N**), hematocrit changed from 4.7 years (**Figure 4O**), hemoglobin changed from 3.1 years (**Figure 4P**), and red blood cells changed from 2.8 years before death (**Figure 4Q**). White blood cells and the lymphocyte count changed only from 1.2 and 0.7 years before death (**Figures 4R and 4S**; onsets compared in **Figure 4T; Table S4A**).

Grouped by their average onsets, as in DO mice, the 25 measurements of rhesus monkeys happened in four waves, named here by the measurements whose onset was most certain (21 of the 25; **Figure 4U**). Glucose rose first (in males), 10.5 years before death. Body weight, diastolic blood pressure, the BUN-to-creatinine ratio, the lymphocyte count and the monocyte fraction changed 5.5–6.8 years before death, red blood cell indices, albumin, globulin, total protein, calcium, cholesterol and white blood cells changed 1.6–3.0 years before death, and the lymphocyte fraction, alkaline phosphatase, urea nitrogen and basophils changed only in the last 1.2 years. Of the 19 measurements recorded in both species, 8 changed in the same direction in monkeys and DO mice (body weight, hemoglobin, hematocrit, red blood cells, and the counts and fractions of lymphocytes and neutrophils), but the order of their onsets differed. As in DO mice, each group of measurements remained stable and then crossed its own threshold. Glucose was the main exception: it rose before death in monkeys, fell in SLAM mice and did not change in DO mice.

As in mice, rhesus monkeys of the shortest-lived quartile had changed more than those of the longest-lived quartile at the same age, in 19 of the 24 measurements with a terminal change (p.adj < 0.05 in body weight, hematocrit, hemoglobin and the monocyte fraction), but not at the same time before death (14 of 24; p.adj < 0.05 only in red blood cells, which had changed more, and glucose, which had changed less; **Figures S8Q and S8R**; Table S4D).

In 28 Wisconsin AL rhesus monkeys that died of age-related causes^4,5,18^, weight in the last year of life was lower than 2–4 years before death (paired p = 0.009; 26 monkeys weighed in both periods), and the fitted fall by death was 2.1 kg (95% CI 0.5–3.7 kg), 16% of the age- and sex-matched level, which is close to the 17–19% lost by mice (**Table S4C**). Lean mass also fell by 0.8 kg (0.2–1.4 kg), whereas the falls in fat mass and in the fat-to-lean ratio did not reach significance (**Table S4C**). A terminal loss of weight of similar relative size to that of mice thus occurs in primates as well.

### The onset of terminal decline in individual mice of the DRiDO cohort

To assess aging of individual mice, we located the onset of individual terminal declines retrospectively from body weight. Body weight was the only trait measured often enough to locate an onset in each mouse, and it was one of the earliest traits to change before death. For each mouse, we located the onset with a fixed set of criteria, defining the onset rule: we took the last age at which smoothed weight was still within 3% of its highest value, provided that weight then fell by at least 5% and did not come back before death (equation (6); **Figure 5A**). A fall of at least 5% followed by a regain of at least 10% restarted the search from the low point of that fall. Because the onset rule is referenced to each animal’s own peak, the lower weight of restricted mice did not affect it. The onset detection had a high concordance with human reviewer readings: the onset rule made the same call as two reviewers in 133 of 148 mice (90%) during its development and in 39 of 50 mice (78%) in the blinded test (**Table S5A**). The search started at 15 months of age in all diets, when the weight response to the diets had ended, including the fall under 40% CR (**Figure S9A**).

**Figure 5.**
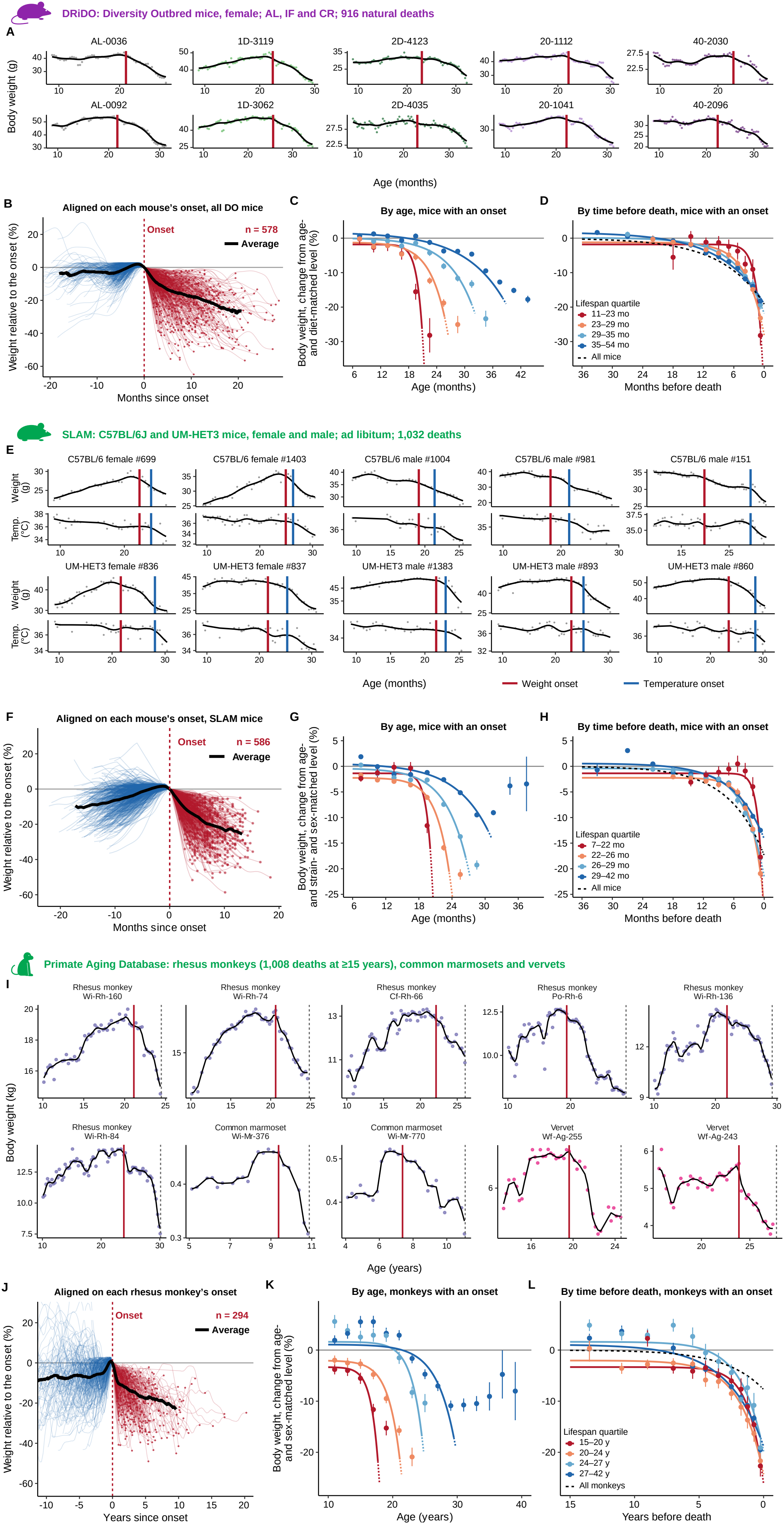
The onset of terminal decline in individual mice and monkeys. (A) Body weight of two representative DO mice with an onset per diet (columns, from left: AL, 1D IF, 2D IF, 20% CR and 40% CR; rows ordered by lifespan; mouse IDs above the panels), chosen among the 578 mice with an onset as those whose smoothed weight varied least in the year before the onset and fell most steadily after it, with little scatter around the smoothed weight (from the best-scoring 30%, spread over the range of lifespan). Points, body weight (10-day series from 9 months of age, light shade of the diet color); black line, smoothed weight (running median of five weights, then Gaussian kernel with SD 1 month); red line, onset of terminal decline. (B) Smoothed weight of the 578 DO mice with an onset (all diets), aligned on each mouse’s own onset, as % of its smoothed weight at the onset, from the start of the search (15 months of age) to death (points). Lines, individual mice, blue before and red after the onset; black line, mean at each time from the onset where at least 25 mice contributed. The onset was located from these weights by the onset rule (STAR Methods), so the change at the onset is 0 by definition. (C and D) Change of body weight from the age- and diet-matched level (%, as in Figures S5A and S5B) in mice with an onset, all diets together, by lifespan quartile (key in D), by age (C) and by months before death (D). Points, means (± SEM) in the bins of Figures S5A and S5B, with at least 10 measurements; colored lines, a + B·exp(−t/τ) fitted to each quartile (a, the offset of the quartile from the matched level), drawn for its median lifespan in (C), dotted where extrapolated beyond the latest bin; black dashed line, the fit to all mice of Figure S5B (τ = 8.5 months). n = 578 mice with an onset (53, 157, 171 and 197 per quartile); the median lifespan, onset, decline and τ of each quartile, also by diet, are given in Table S5D. (E) Body weight (upper of each pair) and body temperature (lower) of 10 SLAM mice that died with an onset of both, the temperature onset more than a month after the weight onset. Of the 88 mice with both onsets (at least 12 weights and 12 temperatures; onset rule applied to temperature with thresholds scaled by its measurement noise, STAR Methods), the temperature onset came more than a month after the weight onset in 56, within a month in 20 and more than a month before it in 12 (Table S5E2). The mice were picked by eye, 2–3 per strain and sex, among the 24 of the 56 with the clearest onsets of both (for each measure, the fall of the smoothed value from the onset to the last measurement divided by the SD of the measurements around the smoothed value, multiplied by how steadily it fell after the onset and how flat it was in the 4 months before; mice ranked by the smaller of the two scores). Points, measurements every 2 weeks; black line, smoothed values; red line, onset of weight loss; blue line, onset of the fall in temperature. (F) Smoothed weight of the 586 SLAM mice with an onset (all strains and sexes), aligned and drawn as in (B), from 9 months of age to death; black line, mean in 0.5-month bins with at least 20 mice. (G and H) Change of body weight from the age-, strain- and sex-matched level (%, as in Figure 3C) in SLAM mice with an onset, all strains and sexes together, by the lifespan quartiles of Figures S7A and S7B (7–22, 22–26, 26–29 and 29–42 months; key in H), by age (G) and by months before death (H); points and lines as in (C) and (D); black dashed line, the fit to all mice of Figure S7B (τ = 7 months). n = 586 mice with an onset (29, 145, 193 and 219 per quartile; τ = 1.0, 2.5, 4.0 and 6.0 months; Table S5E3). (I) Body weight of 6 rhesus monkeys, 2 common marmosets and 2 vervets of the Primate Aging Database with an onset of terminal decline, chosen within each species among the animals that died at old age with at least 12 weights, a weight within the last year of life and an onset (294 rhesus monkeys, 136 common marmosets and 87 vervets): smoothed weight within 6% in the 3 years before the onset (scaled to the lifespan of marmosets and vervets), less scatter around the smoothed weight than the median of the species, no gap between weights longer than 1.5 years (scaled), and the steadiest and largest falls after the onset; ordered by lifespan within species. Points, quarterly weights (pink, females; purple, males); black line, smoothed weight (running median of three values, then Gaussian kernel with SD 3 months in rhesus monkeys, scaled for the other species); red line, onset of terminal decline (search from 12.5 years of age in rhesus monkeys, scaled likewise); dashed line, death. (J) Smoothed weight of the 294 rhesus monkeys with an onset, aligned and drawn as in (B), from the start of the search (12.5 years of age) to the last weight. (K and L) Change of body weight from the age- and sex-matched level (% of the mean fitted level at the last measurement, as in Figure 4A) in rhesus monkeys with an onset (n = 294) by lifespan quartile (15–20, 20–24, 24–27 and 27–42 years, quartiles of the monkeys with body weights, as in Figures S8Q and S8R; 73, 71, 57 and 93 monkeys; key in L), by age (K) and by years before death (L). Points, means (± SEM) in 2-year age bins (K) and in bins of time before death (L), with at least 20 measurements; lines as in (C) and (D), with a random intercept per monkey (τ = 1.15, 1.85, 1.75 and 2.85 years); black dashed line, the fit to all monkeys of Figure 4A (τ = 2.95 years). See also Figures S9–S11, S15 and S16 and Table S5.

By applying these rules, we found onset in 578 of 863 (67%) mice. Aligned on each mouse’s own onset, weight stayed within about 4% of its value at the onset during the preceding year and then fell steadily, by 10% at 3 months, 14% at 6 months and 19% at 12 months after the onset on average (**Figure 5B**). For the remaining 285 mice, 33 were still declining when the search began, 2 were excluded after review, and 250 (29%) had no detectable onset. Mice without a detectable onset died with little weight loss (median change +0.1% over their last 3 months, against −14.5% in mice with an onset), were found dead about as often as mice with an onset (88% vs 83%) and were shorter-lived in every diet (**Figures S9B–S9F; Table S5B**). Causes of death were not determined in DRiDO, so whether these mice died of acute causes that do not cause weight loss could not be tested. Among the mice that could be classified, an onset was detected in 76% of AL, 61% of 1D IF, 64% of 2D IF, 69% of 20% CR and 78% of 40% CR mice, and the frequency of onset differed between diets (**Figure S9G**). Mice euthanized because they were sick had an onset more often than mice found dead (89% vs 69%), but they also had slightly longer terminal declines (**Figures S9H and S9I**).

About half of the onsets (309 of 578) fell within a month of an intensive phenotyping period, which involved repeated handling, anesthesia and blood sampling. Onsets were about three times more frequent in the month before such a period and during it than at other times, but not in the month after (**Table S5C1**). This excess in the month before a period would be seen even if the falls began during phenotyping, because the onset is placed at the last weight before the fall.

Weight did not become less stable as the onset approached: in 355 mice with an onset at 21 months or later, fluctuations around the trend became smaller over the 6 months before the onset, by 20% more than in mice of the same diet, measured over the same ages, that neither began to decline nor died in the following 6 months (p.adj = 6.4 × 10^−9^; **Figure S9J**), whereas the persistence of deviations and the return to the trend did not change (**Figures S9K and S9L; Table S5C2**). Recovery from the weight lost during phenotyping (resilience) did not predict the onset on its own, but with the loss and the weight before phenotyping in the same model, a larger deficit, like a lower weight before phenotyping, predicted a later onset (p.adj = 0.049; **Figure S9M; Table S5C3**). Body weight therefore stays regulated until the onset, without the slower recovery or rising variance happening before a transition^24,25^. The stress from phenotyping may have pushed mice that were already close to the onset out of their stable state, but the differences between diets in age at onset and decline duration remained largely similar when onsets around the phenotyping period were excluded (**Table S5C4**).

Grouping only the mice with an onset by lifespan quartiles showed what the average curves of **Figures S5A** and **S5B** hide. Lifespan quartiles did not superimpose close to death: longer-lived mice reached the onset at an older age but their onset started more months before death, followed by a slower loss of body weight (median onset 18.8 vs 23.0 months, median decline 2.5 vs 14.4 months and time constant 1.25 vs 8.5 months in the shortest- and longest-lived quartiles; **Figures 5C and 5D; Table S5D1**). In AL DO mice, longer-lived individuals also differed mostly in the terminal decline duration: among mice with an onset, the median onset came at 22.0 months in the longest-lived quartile, against 17.4 months in the shortest-lived quartile, while the median decline lasted 11.5 months, against 2.2 months (**Table S5D2**). Under IF, the onset varied between individuals as much as the decline (SD 4.2 vs 4.3 months in 1D IF and 5.1 vs 5.0 months in 2D IF, against 2.8 vs 4.6 months in AL), and the longest-lived 2D IF mice differed from the shortest-lived more in onset (28.8 vs 17.4 months) than in decline (9.7 vs 1.9 months; **Table S5D2**). Under CR, the longest-lived mice differed from the shortest-lived mostly in decline, as in AL, but more strongly: the median decline lasted 16.3 vs 2.7 months in 20% CR and 19.4 vs 4.0 months in 40% CR, whereas the median onset happened at 23.0 vs 17.4 months and 24.3 vs 20.1 months. Consequently, the decline varied between individuals more than the onset (SD 5.8 vs 4.0 months and 7.0 vs 5.6 months; **Table S5D2**). The longer-lived individual mice in each group therefore reached the onset later and had a longer terminal decline after it, with the decline accounting for most of the difference under AL and CR and the onset accounting for most of the difference under 2D IF. Because their decline lasted longer, longer-lived mice lost more of their own weight after the onset (by 3.6 percentage points per 10 months of lifespan within each diet; p = 9.8 × 10⁻⁵), yet they died at the same weight relative to mice of the same age and diet (p = 0.66; **Table S5D3**). Overall, an onset of terminal decline could be located in two thirds of individual mice, and it separated mice that died after a sustained loss of weight from mice that died in the stable phase.

### The onset of terminal decline in individual mice of the SLAM cohort

The onset rule, applied unchanged except for the smoothing window, found an onset in 586 of 950 (62%) SLAM mice that died with sufficient weight measurements (**Table S5E1**). Of the 122 mice that were already declining when the search started at 15 months, nearly half were C57BL/6 males. In SLAM mice, body temperature was measured as often as body weight, which allowed identification of individual-level onset for another parameter and testing the order of terminal changes within individual animals. With the onset rule adapted to temperature, a fall in temperature was found in 88 of the 300 mice with a weight onset and enough temperatures; in 56 (64%) of them it began more than a month after the weight onset, in 20 (23%) within a month and in 12 (14%) more than a month before it (median lag 2.1 months, IQR 0–4.6; sign test p = 6 × 10^−8^; **Figure 5E; Table S5E2**). Aligned on each mouse’s own onset, weight stayed within about 2% of its value at the onset during the preceding 6 months and then fell by 11% at 3 months, 18% at 6 months and 23% at 12 months after the onset on average (**Figure 5F**). As in DO mice, longer-lived SLAM mice reached the onset later and then lost weight more slowly (median onset 18.2 vs 22.1 months, median decline 2.5 vs 9.2 months and time constant 1.0 vs 6.0 months in the shortest- and longest-lived quartiles; **Figures 5G and 5H; Table S5E3**). The median onset happened at 19–21 months and the median decline duration lasted 6–8 months, close to AL mice in DRiDO (**Table S5E1**). As in DRiDO, euthanized mice had an onset at least as often as mice found dead (73–76% vs 69%; **Figure S10A**) and declined at least as long (median 6.9 vs 6.5 months; **Figure S10B**). The lifespan of mice that died did not differ between strains and sexes (**Figure S10C**), and mice without an onset were shorter-lived in each strain and sex (**Figures S10D–S10G**). Among C57BL/6 mice that died, males and females had similar lifespans, yet males began to decline 1.7 months earlier and declined 44% longer (**Figures S10H and S10I; Table S5E4**). After the onset, UM-HET3 males lost weight faster than the other groups (3.7% per month against 2.3–2.6%; **Tables S5E5 and S5E6**). Longer-lived SLAM mice also lost more of their own weight after the onset (by 3.3 percentage points per 10 months of lifespan within each strain and sex; p = 0.027), but their last weight was less far below the matched level (17% vs 24% below it in the longest- and shortest-lived quartiles; by 11 percentage points per 10 months; p = 3.3 × 10⁻¹⁰; **Table S5E7**). Therefore, the individual onset of terminal decline can be identified in other mouse cohorts, and similar lifespans can be composed of different onsets and declines, even without any intervention.

### The onset of terminal decline in individual monkeys

The onset rule, with its time parameters scaled to quarterly weights and to the lifespan of each species, found an onset in 294 of 547 (54%) rhesus monkeys, 136 of 192 (71%) common marmosets, and 87 of 136 (64%) vervets weighed in the last year of life (**Figure 5I**; **Table S5F**). Among rhesus monkeys that could be classified, an onset was found more often in males than in females (60% vs 51%), and the median onset was at 19.1 years, 3.5 years (IQR 2.1–5.6 years) before death. Aligned on each rhesus monkey’s own onset, weight rose slowly in the years before the onset, by about 6% over the preceding 6 years, and then fell by 10% within a year and by 16% within 4 years after it (**Figure 5J**). As in mice, longer-lived rhesus monkeys reached the onset later and lost weight more slowly after it (median decline 2.0 vs 5.3 years and time constant 1.15 vs 2.85 years in the shortest- and longest-lived lifespan quartiles; **Figures 5K and 5L**). They also lost more of their own weight after the onset (by 2.6 percentage points per 5 years of lifespan within sex and center; p = 6.4 × 10⁻⁵) but died at the same weight relative to monkeys of the same age and sex (p = 0.23; **Table S5F2**). Males and females did not differ significantly in onset or decline duration (**Figures S11A and S11B; Table S5F**), and in each of the four centers with onsets the median decline lasted 3.4–3.9 years. Age at onset rose with lifespan in individual rhesus monkeys (**Figure S11C**).

As in rhesus monkeys, longer-lived common marmosets and vervets reached the onset later (**Figures S11D** and **S11E**). The median decline lasted 2.2 and 3.4 years, 24% and 17% of lifespan, against 14% in rhesus monkeys (**Table S5F**). As in mice, marmosets and vervets without an onset were shorter-lived (**Figures S11F–S11H**). Therefore, a terminal decline, with an onset that can be located in individual animals, is also a feature of primate aging, on a time scale of years.

In every tested cohort, longer-lived animals both began to decline later and declined for longer. Within each DO diet, Spearman ρ was 0.53–0.65 for onset and 0.55–0.88 for decline duration (**Figure S11I**). Within each SLAM strain and sex, ρ was 0.36–0.63 for onset and 0.64–0.78 for decline duration (**Figure S11J**). In rhesus monkeys of each center, marmosets and vervets, ρ was 0.56–0.86 for onset and 0.35–0.63 for decline duration (**Figure S11K**). Age at onset and decline duration were only weakly related (ρ = −0.43 to 0.23), significantly in a few groups only and in opposite directions (**Figures S11I–S11K**). The two phases therefore vary between individuals largely independently of each other.

### Shared and distinct predictors of onset, terminal decline duration, and lifespan

If the age at onset, overall lifespan, and terminal decline duration are distinct, they may be set and predicted by different traits. In DRiDO, we tested 5,079 predictors measured before 17 months, each in its own Cox model from a landmark at 17 months (equation (7)): 656 physiological parameters (293 physiological traits, 42 single frailty items and 107 gut microbiome features at three stool samplings, as measured values, except for 10 metabolic-cage ranges released only as rank-normal values), 2,878 plasma features at 5.5 and 16.6 months, and the changes between consecutive tests of 107 traits and 1,438 plasma features. The 60 metabolic predictors that scale with body size were adjusted for body weight. Of all 5,079, 240 predicted only the onset, 207 only lifespan, and 20 both (**Figures 6A–6E and S12A**; **Table S6A**). Across predictors, the effect on the onset correlated weakly with the effect on lifespan (r = 0.17). The onset alone was predicted mainly by body composition: fat mass and total tissue mass at 10 months and body weight at 12 and 15 months (HR 1.41–1.43 per SD), and the fat-to-lean ratio and body fat at 10 months. It was also predicted by the respiratory quotient measured in metabolic cages, which reflects metabolic substrate use, most strongly by its weekly range at 14 months (HR 0.66 (0.58–0.74) per SD) and its change over the week (HR 0.72 (0.65–0.81)), which is a measure of metabolic flexibility. Better rotarod and wheel-running performance at 3– 14 months and a smaller fall in walking distance in the metabolic cage from 3 to 14 months, measures of motor performance, also predicted a later onset (HR 0.71–0.89 per SD) without predicting lifespan. In plasma, the onset alone was predicted by 125 lipids, all of them higher in mice with an earlier onset (HR 1.12–1.29 per SD), mostly phosphatidylcholines (54) and phosphatidylinositols (25). Lifespan alone was predicted mainly by immune traits (18 of 29 physiological traits), including the fractions of lymphocytes, myeloid cells, CD11b^+^ B cells and naïve and effector-memory CD4 T cells, by lean mass at 10 months (HR 1.27 (1.17–1.38)) and by weight kept during phenotyping (HR 0.73 (0.65–0.81)). In plasma, lifespan alone was predicted mostly by proteins (108 levels and 30 changes), such as lower SOD3 (0.78 (0.73– 0.83)) and albumin (0.77 (0.71–0.84)) and higher VCAM1 (1.29 (1.18–1.40)) and LRG1 (1.25 (1.16–1.35)) at 16.6 months, and a larger rise in VCAM1 from 5.5 to 16.6 months (1.34 (1.22– 1.48)). Of the 20 predictors of both onset and lifespan, 18 did so in the same direction, including body weight at 3–9 months, the fractions of naïve and effector-memory CD8 T cells, and the plasma proteins CLEC3B and lumican. The other two had opposite effects: higher prothrombin (F2) predicted an earlier onset but a longer lifespan, and higher EGFR a later onset but a shorter lifespan. Body composition thus separated the two phases: fat and body weight predicted the onset, and lean mass predicted lifespan. Changes between tests predicted the onset in 17 cases and death in 50, and 12 and 33 of them did so independently of the value reached at the later test (**Figures S12B and S12C**). Seven predictors were associated with decline duration (**Figure S12D**). Mice with more naïve CD8 T cells at 16 months, or with a smaller fall in naïve CD8 T cells from 5 to 16 months, declined longer (14% and 16% per SD; **Figure S12E**; **Table S6A**) and also had a later onset and a longer lifespan, which makes these cells an attractive candidate for interventions.

**Figure 6.**
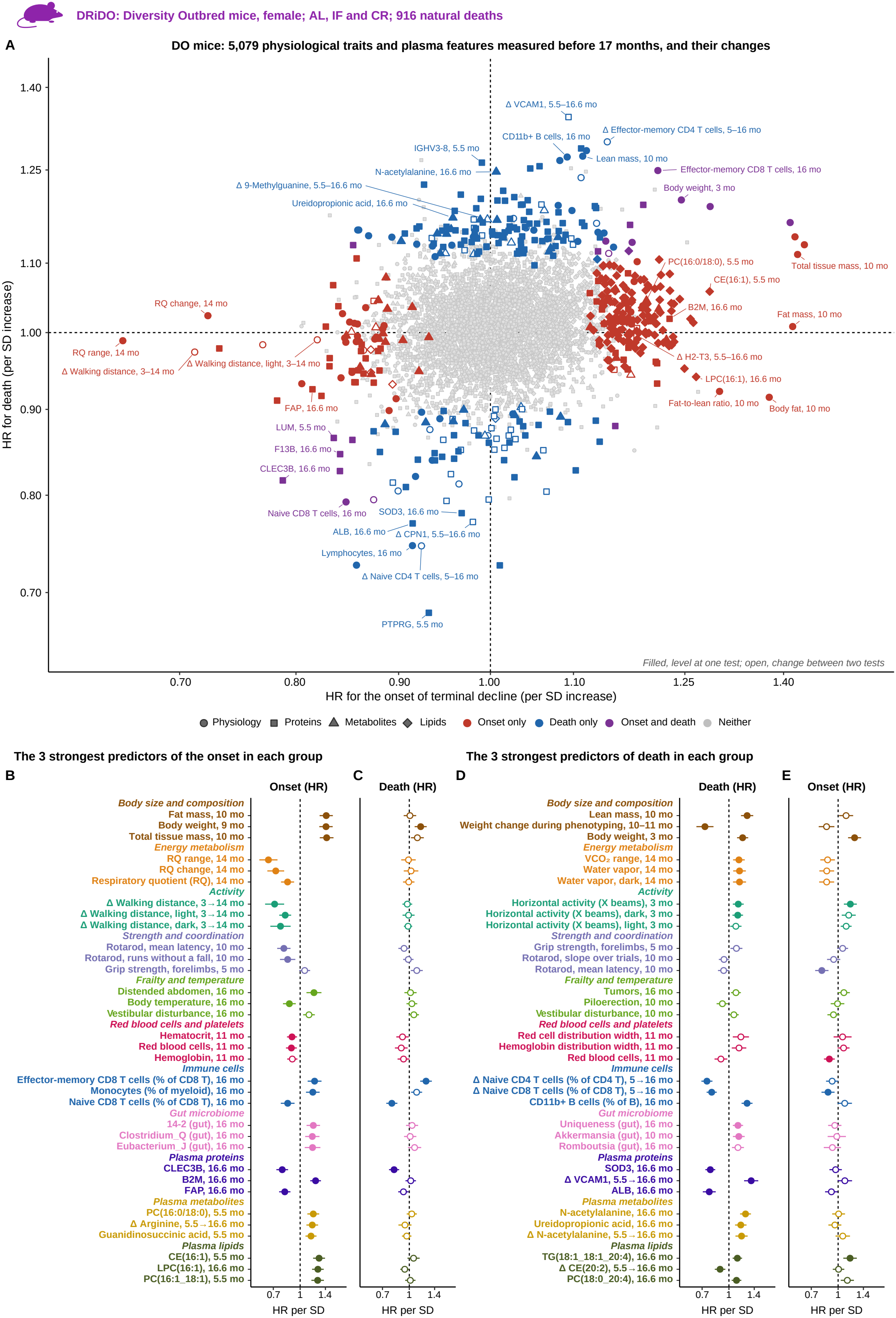
Shared and distinct predictors of the onset and of lifespan in the DRiDO study. (A) Hazard ratios per SD increase for the onset of terminal decline and for death of each of 5,079 predictors measured in DO mice before 17 months: 656 physiological traits (293 traits, 42 single frailty items and 107 gut microbiome features at three stool samplings; measured values, except 10 metabolic-cage ranges released only as rank-normal values), 2,878 plasma features (proteins, metabolites and lipids at 5.5 and 16.6 months, adjusted for diet and weekday of collection) and the change between consecutive tests before the landmark of 107 traits and 1,438 plasma features (open symbols). Cox models, one predictor per model, of time from a 17-month landmark, stratified by diet, with standard errors clustered by housing box (n = 764 mice, 568 onsets; 153–764 mice per predictor); the 60 metabolic predictors that scale with body size (energy expenditure, VCO₂, water vapor, food and water intake and fasting and non-fasting glucose, as levels, ranges and changes) were adjusted for log body weight at the same test. Colors, p.adj < 0.05 (Benjamini–Hochberg across the 5,079 predictors within each outcome) for onset only (240), death only (207) or both (20); shapes, physiological traits and plasma proteins, metabolites and lipids; labels, some of the predictors with the smallest p values in each class and type (p.adj < 0.01 for one outcome) and the two significant predictors farthest from HR = 1 in each quadrant (Δ, change between tests). (B and C) Hazard ratios (95% CI) for onset (B) and death (C) of the three predictors with the smallest p values for the onset in each physiological group and plasma feature type that had at least one predictor of the onset (p.adj < 0.05; each trait or feature at the age, or between the ages, with the smallest p value), in the same order; colors, physiological groups as in Figure 2 or plasma feature types as in Figure 2M; filled symbols, p.adj < 0.05; open symbols, p.adj ≥ 0.05. Heart, bladder function and the other traits had no predictor of the onset and are not shown. (D and E) Hazard ratios (95% CI) for death (D) and onset (E) of the three predictors with the smallest p values for death in each of the same groups, as in (B) and (C). Hazard ratios above 1 mean that higher values go with an earlier onset or earlier death. Predictors are shown with the age at measurement (months) and changes (Δ) with both ages; proteins are named by their gene symbols (FAP, fibroblast activation protein; CLEC3B, tetranectin). Effector-memory T cells, CD44⁺CD62L⁻; central-memory T cells, CD44⁺CD62L⁺; naïve T cells, CD44⁻CD62L⁺; RQ, respiratory quotient; RQ change, ChangeRQ in the original data; RQ range, its weekly range in the metabolic cages (DeltaRQ in the original data, rank-normal values); body fat, % of body mass; VCO₂ range, its weekly range in the metabolic cages (DeltaVCO2 in the original data, rank-normal values); PC, phosphatidylcholine; LPC, lysophosphatidylcholine; CE, cholesteryl ester; TG, triacylglycerol; gut, gut microbiome genus (centered log-ratio abundance) or uniqueness (Bray–Curtis dissimilarity of genus composition to the most similar other sample). The numbers of predictors by type, the changes that predicted the onset or death and the predictors of decline duration are shown in Figure S12, and the predictors in SLAM mice and rhesus monkeys in Figure S13. See also Figures S12 and S13 and Table S6.

SLAM measured only body composition, glucose, lactate, body temperature, and food intake. At the same 17-month landmark, 5 of 31 traits predicted only the onset, 3 predicted only lifespan, and 16 predicted both, and across traits the two effects correlated closely (r = 0.82; **Figures S13A–S13D; Table S6B**). As in DRiDO, heavier and fatter mice began to decline earlier, but whereas in DRiDO only body weight up to 9 months also predicted a shorter life, in SLAM body weight and fat mass at 6–15 months predicted both. Mice with more lean mass at 6–15 months or more body water at 12–15 months also began to decline earlier and died earlier. Heavier and fatter mice also declined for a shorter time. The onset alone was predicted by body water at 6 months, fasting glucose and weight gain over the previous 3 months at 12 months, and percentage of fat and food intake at 15 months. Lifespan alone was predicted by the fat-to-lean ratio and percentage of fat at 6 months and by lower body temperature at 12 months. Body composition therefore did not separate the two phases in SLAM, and the immune traits that predicted only lifespan in DRiDO were not measured.

In rhesus monkeys, we tested every measurement recorded between 11 and 15 years of age in at least 50 monkeys (43 traits, including body weight at 11, 13 and 15 years and its change over the previous 2 years) from a landmark at 15 years in 489 monkeys, 245 of which had an onset after the landmark (**Figures S13E–S13H; Table S6C**). Three traits predicted only the onset: a larger weight gain over the previous 2 years at 15 years (HR per SD 1.26 (1.10–1.45)) and higher phosphorus (1.63 (1.18–2.24)) predicted an earlier onset, and a higher ratio of BUN to creatinine (0.47 (0.28–0.78)) predicted a later onset. No trait predicted lifespan or decline duration after adjustment for multiple testing; higher body weight at 11 and 15 years and lower hemoglobin came closest (p.adj = 0.07). Blood traits were available in only 50–125 monkeys, with 21–52 onsets after the landmark, so the analysis had little power.

Thus, the onset and lifespan were predicted by partly different traits: metabolic flexibility, motor performance and plasma lipids predicted only the onset, immune traits, lean mass, weight kept during phenotyping and plasma proteins mainly lifespan, and early body weight and naïve CD8 T cells both.

### People show a terminal decline, and its onset can be located in individuals

We asked whether the same pattern holds in people. In HRS^20^, weight was reported or measured at interviews every 2 years, allowing an analogous analysis, in which the slope of each measure was allowed to change at a breakpoint before death. Aligned on death, the means of reported and measured weight (**Figures 7A** and **7B**), waist circumference (**Figure 7C**), grip strength (**Figure 7D**) and BMI (**Figure 7E**) all declined relative to the age- and sex-matched level of surviving participants, and for each of them the decline steepened significantly before death. Decedents stood above the matched level in weight and waist more than a decade before death and fell below it in the final years, while grip strength was below the matched level throughout and fell further. Unlike in mice, the difference was already falling slowly at the start of follow-up, so no stable phase could be seen in these averages; the fall steepened 2–3 years before death. When decedents were grouped by age at death (quartiles, with the oldest quartile divided at 100 years), the weight differences separated subpopulations by age at measurement (**Figure 7F**) and converged when plotted by time before death (**Figure 7G**), as in mice and primates. The only notable exception was the centenarian group, which kept a stable positive difference from the matched level until the last few years of life, suggesting dramatically late terminal weight loss in these individuals^26,27^.

**Figure 7.**
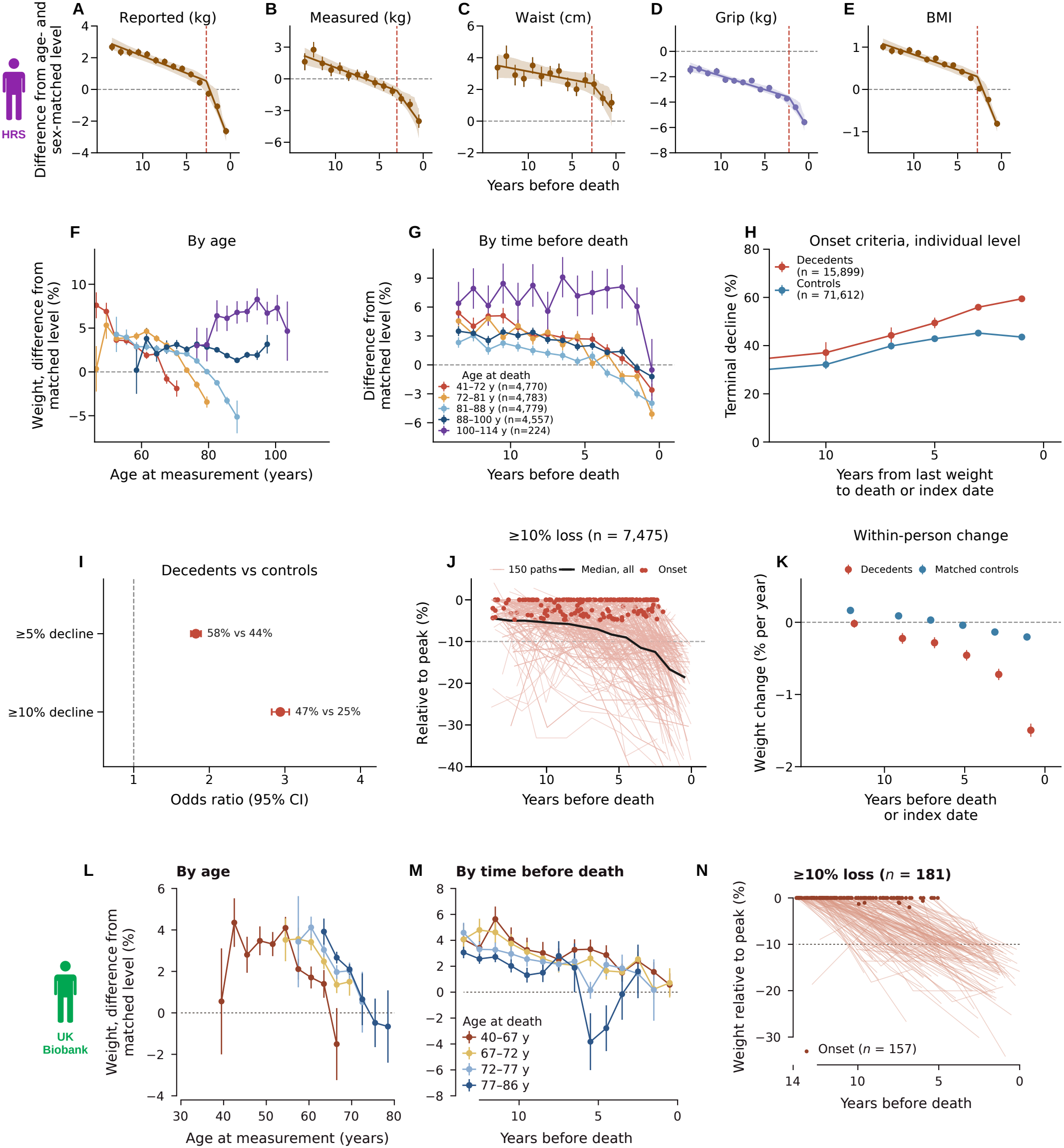
People show a terminal decline, and its onset can be located in individuals. (A–K) Health and Retirement Study (HRS). (L–N) UK Biobank. (A–E) Difference of self-reported weight (A), measured weight (B), waist circumference (C), grip strength (D) and BMI (E) from the age- and sex-matched level, by years before death. Points, means (± SEM) in 1-year bins, colored by group (body size, brown; strength, purple); line and band, fit of the model with a change in slope with 95% CI from 300 bootstrap resamples; red dashed line, where the decline steepens, drawn only where the 95% bootstrap interval of the extra slope excludes zero (not adjusted for the five measures). The matched level is a spline of age plus interview wave, fitted by sex in participants with no recorded death. Reported weight and BMI are self-reported at each biennial interview; measured weight, waist circumference and grip strength come from the in-home examination. Waist circumference is shown because fat and lean mass were not measured. (F and G) Difference of self-reported weight from the matched level (% of the matched level) by age at death (quartiles 41–72, 72–81 and 81–88 years, with the oldest quartile split into 88–100 and 100–114 years; n = 4,770, 4,783, 4,779, 4,557 and 224 decedents; key in G), plotted by age at measurement (F) and by years before death (G); points, means (± SEM). (H–K) Individual self-reported weights. Onset, the last measurement within 5% of the person’s peak; terminal decline, a fall of at least 5% from the peak to the final low; a fall of at least 5% followed by a regain of at least 10% resets the search, and the final low must then fall below the earlier low. Each decedent is compared with up to five living controls of the same sex and birth year weighed at the same interviews, with the decedent’s date of death as the control’s index date. (H) Prevalence of terminal decline (± SEM) by the time from the last weight to death or to the index date; n = 15,899 decedents and 71,612 matched controls. (I) Mantel–Haenszel odds ratios (95% CI) across matched sets for a decline of at least 5% (58.0% vs 43.6%) and of at least 10% (47.0% vs 24.6%) in decedents vs matched controls. (J) Self-reported weight (% of the person’s peak) of decedents who lost at least 10% (n = 7,475); 150 of the 5,930 trajectories with an onset within the 14 years shown are drawn. Red points, onset; black line, median of all 7,475 decedents; dashed line, 10% below the peak. A segment is omitted where the next weight falls outside the plotted range. (K) Within-person rate of weight change between consecutive interviews (% per year; means with 95% CI, 1.96 × SEM), placed at the later of the two interviews, by time before death or before the index date. (L and M) UK Biobank. Difference of measured weight from the age- and sex-matched level of participants with no recorded death (% of the matched level) by age at death (quartiles 40–67, 67–72, 72–77 and 77–86 years; 43,386 decedents with 45,519 measurements, 10,844–10,851 per quartile; deaths from external causes excluded; key in M), plotted by age at measurement (L) and by years before death (M); points, means (± SEM). (N) Weight relative to the peak in the 181 UK Biobank decedents who lost at least 10% from their peak measured weight, by years before death; lines, individual trajectories; points, the onsets within the plotted range (157 of the 181); dashed line, 10% below the peak. See also Figure S14.

We then applied the onset rule used in mice, with the window around the peak widened to 5% for self-reported weights. An onset of weight decline was detected more often in decedents than in age- and sex-matched controls, and the gap widened closer to death (**Figure 7H**). It was detected in 58.0% of 15,899 decedents and in 43.6% of 71,612 matched controls, and a loss of at least 10% was seen in 47.0% of decedents and 24.6% of controls (Mantel–Haenszel odds ratios 1.82 (1.76–1.89) and 2.94 (2.83–3.06), respectively; **Figure 7I**). Among the 7,475 decedents who lost at least 10% of peak weight, the onsets were spread over more than a decade before death, and weight loss continued until death, reaching a median of almost 20% (**Figure 7J**). The within-person rate of weight change showed that decedents began to lose more weight than controls about a decade before death, and that the loss accelerated in the last few years (**Figure 7K**). With interviews 2 years apart, against 7–10 days for the mouse weights, onsets can be located only to the nearest interview, and in people with few weights the onset rule cannot exclude a later recovery. Even so, the individual trajectories show sustained weight loss over the years before death.

The UK Biobank^21,22^ includes measured body composition, which HRS lacks. Among 43,386 decedents who did not die of external causes, the shortest-lived quartile lost weight earlier relative to the age- and sex-matched level, and the longest-lived quartile lost weight later when plotted by age. The weight curves largely superimposed when plotted by time before death, as in mice, primates, and people from HRS (**Figures 7L** and **7M**). Weight relative to the matched level fell from +2.9 kg (+3.6%) at 13–14 years before death to +0.4 kg (+0.5%) in the final year (**Figure S14A**), fat mass from +2.1 to +0.9 kg (**Figure S14B**), fat-free mass from +0.7 to −0.6 kg (**Figure S14C**) and grip strength from −0.8 to −3.1 kg (**Figure S14D**), whereas the share of participants who reported losing weight over the preceding year rose from 2.7 to 12.7 percentage points above the matched level (**Figure S14E**). Unlike in HRS, the slope changed significantly only for grip strength and self-reported weight loss, with breakpoints at 0.5 years (0.5–3.1) and 1.75 years (1.0–4.6) before death, respectively. For weight, fat mass and fat-free mass, the slope did not change significantly, and for weight and fat mass the exponential model was not identifiable, with its time constant at the 30-year upper bound of the fit, so a decline confined to the last years of life cannot be reliably distinguished from a trend over the whole follow-up. With assessment visits 4 to 9 years apart, the UK Biobank data show that body composition changes as death approaches but cannot resolve when the decline begins. At the individual level, the results were similar to HRS. An onset was detected more often in decedents than in matched controls at every interval between the last weight and death or the index date (**Figure S14F**). Overall, an onset was detected in 27.9% of decedents and 22.3% of matched controls (odds ratio 1.36 (1.21–1.53)), and a loss of at least 10% in 9.9% of decedents and 6.5% of controls (1.60 (1.34–1.91); **Figure S14G**). All 181 decedents who lost at least 10% of their peak weight had an individual onset of terminal decline, 157 of them within the 14 years before death shown in **Figure 7N**. Decedents lost 0.39% of body weight per year when the later visit fell within 2 years of death, against 0.18% in controls (**Figure S14H**).

Among decedents with an onset, those who died older had a later onset in both cohorts (Spearman ρ = 0.89 in HRS and 0.85 in the UK Biobank) and declined slightly longer (ρ = 0.23 and 0.44), while onset and decline duration were weakly related (ρ = −0.18 and −0.05, significant in HRS only; **Figure S14I**).

Therefore, a terminal decline is also a feature of human aging, with changes tied to the time before death and an onset of terminal decline that can be detected in individual weight trajectories.

### The onset of terminal decline marks the end of healthspan

Next, we asked whether the individual onset of terminal decline marks a worsening of health in general. Of the 195 physiological traits measured at 21 months of age or later and the 1,348 plasma features measured at 16.6 and 28.5 months, 45 (14 physiological traits and 31 plasma features) had changed more since the previous measurement in mice already past their onset than in mice of the same diet that stayed stable for at least 6 more months (p.adj < 0.05 across all 1,543; **Figure 8A**; **Table S7A**). In mice past the onset, the frailty index and the body condition score rose faster, body fat percentage, fat mass and total tissue mass fell faster, hemoglobin, hematocrit, red blood cells and cell hemoglobin concentration fell, reticulocytes and the variation of red cell size and hemoglobin rose, and the number of primary urinary voids rose.

**Figure 8.**
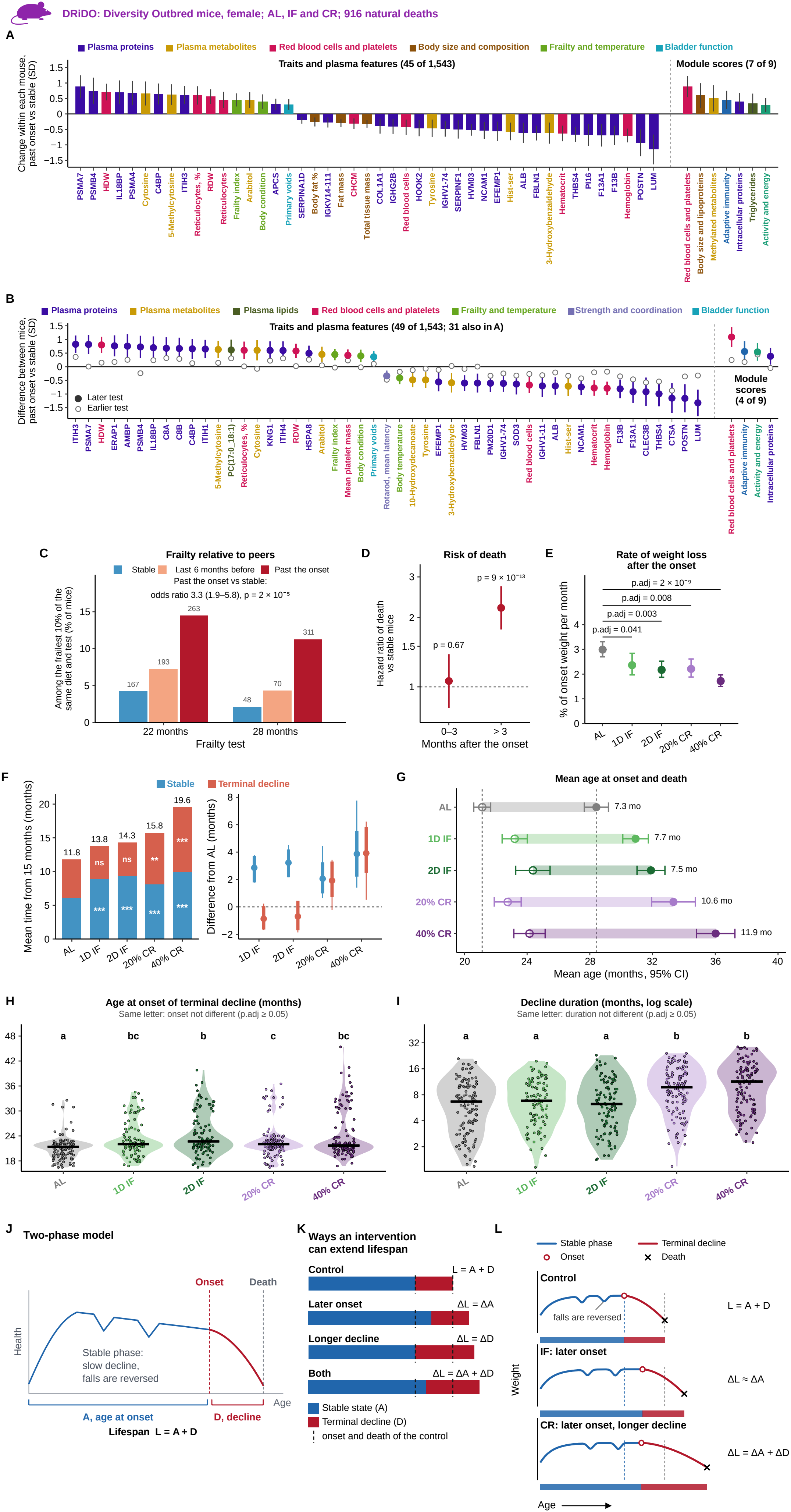
The two-phase model of lifespan: the onset marks the end of healthspan, dietary restriction delays the onset, and caloric restriction also slows the decline. (A) Change within each mouse: change between two consecutive tests of every trait measured at 21 months of age or later (195 traits; blood counts 11 → 23 months, 371 mice past the onset and 153 stable; DXA 10 → 22 months, 311 and 161; frailty index, its items and body temperature 10 → 22 months, 263 and 167; voiding and wheel running 10 → 22 months, 243–262 and 156–164) and of every plasma feature from the 16.6- to the 28.5-month sample (1,348 features; 63–297 mice past the onset and 15–39 stable), in mice past their onset at the later test against mice of the same diet still stable 6 months after it, in SD of the earlier value; mean difference with 95% CI from linear models with diet and the earlier value (plasma, also diet × weekday of collection), standard errors clustered by box. Shown, the 45 traits and features with p.adj < 0.05 (Benjamini–Hochberg across all 1,543), from the largest rise (17: 7 traits and 10 plasma features) to the largest fall (28: 7 traits and 21 plasma features), and, right of the dashed line, the 7 of the 9 module scores of Figure 2N with p.adj < 0.05 (Benjamini–Hochberg across the nine), compared in the same way (scores at the 16.6- and 28.5-month samples, physiological tests assigned to the nearest sample; 293–371 mice past the onset and 38–153 stable) and signed so that positive values follow the average terminal change of the members; colors, physiological groups as in Figure 2 (blood counts at 23 months, other traits at 22 months), plasma proteins and metabolites (key) and modules as in Figure 2N; proteins named by their gene symbols. All traits, features and module scores are given in Table S7A. (B) Difference between mice: level at the later test in mice past the onset against stable mice, for the traits, plasma features and module scores of (A), in SD of the earlier value (dots, with 95% CI; linear models with diet, plasma also diet × weekday of collection, standard errors clustered by box); shown, the 49 traits and features with p.adj < 0.05 (Benjamini–Hochberg across all 1,543; 31 of them also in A) and, right of the dashed line, the 4 module scores with p.adj < 0.05 (across the nine). Open circles, the same difference at the earlier test, before most onsets (p.adj < 0.05 for 11 traits and features and for no module score). Colors as in (A); Table S7A. (C) Frailty relative to peers: percentage of mice among the frailest 10% of mice of the same diet at the same frailty test (frailty index above the 90th percentile) at the 22- and 28-month tests, in stable mice (more than 6 months before the onset, or before death in mice without an onset), in the last 6 months before the onset and past the onset; numbers, mice. Odds ratio past the onset vs stable (95% CI) from a logistic model of all tests from 10 months of age with diet and age (natural spline), standard errors clustered by mouse (2,792 tests of 790 mice; last 6 months before the onset vs stable, 1.21 (0.79–1.87); Table S7B1). (D) Hazard ratio of death (95% CI) of mice 0–3 and more than 3 months past the onset against stable mice of the same age, from a time-varying Cox model on the age scale from 15 months, stratified by diet, with standard errors clustered by box; dashed line, HR = 1 (87 deaths in the first 3 months after the onset, 524 later and 221 without an onset; Table S7B2). (E) Rate of weight loss after the onset (% of the weight at the onset lost per month; geometric mean with 95% CI) by diet; brackets, each DR diet vs AL (p.adj; log-scale linear models with standard errors clustered by box, Benjamini–Hochberg across the ten pairs; Tables S7F1 and S7F2). (F) Time spent stable (blue) and in terminal decline (red) from 15 months of age, by diet. Left, mean time in each phase (labels, mean lifespan after 15 months); asterisks, difference from AL in time stable (lower segments) and in decline (upper segments), from linear models of the time each mouse spent in each phase with standard errors clustered by box, Benjamini–Hochberg across the eight tests (***, p.adj < 0.001; **, p.adj < 0.01; ns, not significant; Table S7C). Right, difference from AL in the mean time in each phase; thick lines, 95% CI from 400 bootstrap resamples of housing boxes within diet; thin lines, 95% CI when each resample also used one of the 100 random versions of the onset rule of Figures S15D–S15F. (G) Mean age at onset of terminal decline (open) and at death (filled) of mice with an onset, with 95% CI (standard errors clustered by box); labels, mean decline duration; dashed lines, mean age at onset and at death of AL mice. (H and I) Age at onset (H) and decline duration (I; time from onset to death, log scale) by diet; violins, distribution; black bars, median; points, individual mice. Letters, pairwise comparisons: diets that share a letter did not differ in age at onset (H) or in decline duration (I) (p.adj ≥ 0.05; linear models with standard errors clustered by box, decline duration on the log scale, Benjamini–Hochberg across the ten pairs; Table S7D2). (J) Two-phase model. An individual keeps a relatively stable physiological state, returning to it after transient falls, until the onset of terminal decline, after which it does not return to that state before death. Health (y axis, schematic) declines slowly in the stable phase and faster during terminal decline. Lifespan L is the sum of the age at onset A and the decline duration D (equation (1)). (K) Ways an intervention can extend lifespan relative to a control: by delaying the onset (ΔL = ΔA), by lengthening the decline (ΔL = ΔD) or both (equation (2)). Bars, stable state (blue) and terminal decline (red) on a common age scale; dashed lines, onset and death of the control. Schematic. (L) How dietary restriction changed the two phases in DO mice (schematic of F–I): body weight against age without intervention (AL), under intermittent fasting, which delayed the onset without lengthening the decline (ΔL ≈ ΔA), and under caloric restriction, which delayed the onset and lengthened the decline (ΔL = ΔA + ΔD). Blue, stable phase, in which falls in weight are reversed; red, terminal decline; open circle, onset; ×, death; bars, the two phases on the age scale; dashed lines, onset and death without intervention. Proportions follow the mean age at onset and decline duration of mice with an onset (AL, 21.1 and 7.3 months; 2D IF, 24.4 and 7.5 months; 40% CR, 24.2 and 11.9 months; Table S7D1). n = 126 (AL), 100 (1D IF), 107 (2D IF), 118 (20% CR) and 127 (40% CR) mice with an onset in (E) and (G)–(I); mice that died without an onset (40, 63, 59, 52 and 36) are not shown in (G)–(I) and enter the analysis of Table S7E with a decline duration of zero. n = 171 (AL), 162 (1D IF), 168 (2D IF), 170 (20% CR) and 161 (40% CR) mice alive at 15 months in (D) and (F), including 221 that died without an onset and 33 still declining when the search started. See also Figures S15 and S17 and Table S7.

In plasma, proteasome subunits (PSMA4, PSMA7 and PSMB4), IL18BP, the acute-phase and complement proteins ITIH3, C4BP and APCS, and cytosine and 5-methylcytosine rose, whereas albumin, coagulation factor XIII (F13A1 and F13B), extracellular matrix proteins (lumican, periostin, collagen I, fibulins 1 and 3 and thrombospondin-4) and immunoglobulin chains fell.

Scores of 7 of the 9 co-varying modules also changed more in mice past the onset, with the strongest effect observed for the red blood cells and platelets module (**Figure 8A**). Compared by their values at the later test, 49 traits and features (31 of them among the 45 above) and 4 module scores differed between mice past the onset and stable mice, whereas at the earlier test, before most onsets, only 11 traits and features differed with no module score differences observed (**Figure 8B**; **Table S7A**).

Mice past the onset were also frailer than their peers: at 22 and 28 months, 14% and 11% of them were among the frailest 10% of mice of the same diet, against 4% and 2% of stable mice (odds ratio over all tests 3.3 (1.9–5.8); **Figure 8C**; **Table S7B1**). Their risk of death did not differ from that of stable mice of the same age in the first 3 months after the onset (HR 1.06 (0.81–1.39)) but was higher afterwards (HR 2.20 (1.77–2.73); **Figure 8D**; **Table S7B2**). After the onset, mice lost 1.7–3.0% of their weight per month, depending on diet, most slowly under 40% CR (**Figure 8E**).

Together, these changes indicate an accelerated loss of health after the onset of terminal decline. Therefore, the individual onset of the terminal decline marks the end of healthspan for that individual.

### Dietary restriction delays the onset, and caloric restriction also slows the decline

With the onset located in individual mice, we compared the two phases (the age at onset and the terminal decline duration) between diets. A multistate model that followed all mice alive at 15 months through the stable state, terminal decline, and death showed how each diet changed the time spent in each phase (**Figure 8F**). From 15 months of age, IF added 2.9–3.2 months of stable life without adding time in decline, 20% CR added 2.1 months of stable life and 1.9 months of decline, and 40% CR added 3.9 months to each (**Figure 8F; Table S7C**), although the gain in decline under 20% CR was not robust to the parameters of the onset rule (95% CI −0.2 to 3.4 months). Among mice with an onset, all DR regimens delayed the onset of terminal decline by 1.6–3.2 months relative to AL, and death by 2.5–7.6 months (**Figures 8G** and **8H; Table S7D1**). Under IF, onset and death were delayed by similar amounts and decline duration did not change significantly (7.7 months in 1D IF and 7.5 months in 2D IF vs 7.3 months in AL; **Figure 8I; Tables S7D1 and S7D2**). Under CR, death was delayed more than the onset, and decline duration rose to 10.6 months (3.3 months or 52% longer than in AL) in 20% CR and 11.9 months (4.6 months or 68% longer than in AL) in 40% CR mice. In addition, decline duration during CR was 37–63% longer than in either IF group.

The later onset accounted for 83% (1D IF) and 93% (2D IF) of the gain in mean lifespan under IF, but for only 33% (20% CR) and 40% (40% CR) under CR, with the terminal decline stage accounting for the rest. The most striking contrast was between 2D IF and 20% CR: mice on 20% CR began to decline earlier than 2D IF mice (22.8 vs 24.4 months, respectively; p.adj = 0.047), yet lived slightly longer (33.3 vs 31.9 months, respectively; p.adj = 0.10), because their decline lasted 47% longer (p.adj = 1.1 × 10^−5^). When deaths without an onset were included as declines of zero duration, so that all 828 mice with or without an onset were analyzed, the later loss of the stable state accounted for more than the entire lifespan gain under IF (144% and 127%) and for about half of it under CR (51% and 49%), and CR lengthened the decline by 1.8 and 3.7 months, whereas IF did not (**Table S7E**). In simple terms, IF lengthened the stable phase and not the decline, whereas CR lengthened both.

Since a longer life leaves more room for a longer decline, the longer decline under CR might reflect longer life, but three observations argue otherwise. First, 2D IF extended the life of mice with an onset by 3.5 months without significantly lengthening their decline. Second, between 20% and 40% CR, lifespan rose by a further 2.7 months while decline duration did not differ significantly (+11%, p.adj = 0.31). Third, within each diet, longer-lived mice had both a later onset (Spearman ρ = 0.53–0.65) and a longer decline (ρ = 0.55–0.88), but onset and decline duration were only weakly related to each other (ρ = −0.23 to 0.21, significant for AL and 2D IF only, but in opposite directions; **Figure S11I**).

The longer decline under CR did not come with a larger relative loss of weight. From the onset to death, CR mice lost a fraction of their weight similar to that of AL mice (median 23% in 20% CR and 17% in 40% CR, against 20% in AL), but all DR mice lost it more slowly than AL mice, and weight loss happened most slowly under 40% CR (1.7% loss per month against 3.0% in AL, and 21–27% slower than under either IF regimen; **Figure 8E; Tables S7F1 and S7F2**), so the longer decline under CR was a slower decline, not a longer time at the same rate of loss.

Compared with each mouse’s own rate in the stable phase, frailty rose faster after the onset by 0.010 per 6 months and body temperature fell faster by 0.26 °C per 6 months (p.adj = 0.014 and 0.0042; Table S7F3), at rates that did not differ between diets (p.adj = 0.60 and 0.14; **Table S7F4**). Fat mass, which had already begun to fall in the last 6 months before the onset (by 1.7 g per 6 months; p.adj = 5.3 × 10⁻⁴), fell even faster after it in every diet, but by a larger fraction under AL (58% per 6 months) than under DR (22–32%; p.adj = 2.6 × 10⁻⁶), whereas lean mass, which had risen before the onset (by 0.6 g per 6 months; p.adj = 0.045; **Table S7F3**), fell after it only under CR (by 4.2% per 6 months under 20% CR and 4.6% under 40% CR), although the diets did not differ significantly (p.adj = 0.45; **Table S7F4**). In 40% CR mice, whose average weight fell throughout life^13^, weight was stable or rising between the start of the search and the onset, as in other diets (mean +0.9% per month, 95% CI 0.6–1.2%), so their long declines did not come from mice that kept losing weight after the diet began. The pattern also did not strongly depend on phenotyping or euthanasia biases. Excluding onsets that fell around phenotyping periods, IF and 40% CR still delayed the onset by 3.1–4.9 months, while under 20% CR, which kept only 37 onsets, the delay was 1.3 months (95% CI −0.8 to +3.4; **Table S5C4**). CR still lengthened the decline by 2.3 months (20% CR) and 4.6 months (40% CR), whereas IF did not (**Table S5C4**). When only mice found dead were analyzed, all DR regimens delayed the onset by 1.4–3.5 months, and CR lengthened the decline by 3.3 months (20% CR) and 4.3 months (40% CR), whereas IF did not (**Table S7D1**). Together, these results show that DR extended life through both phases: all regimens delayed the onset, and CR also slowed terminal decline.

### The onset is robust to the parameters of the rule, is not a fixed time before death, and can be detected in living animals

To test whether the results depend on the parameters of the onset rule (the window around the peak, the size of the fall, the regain that restarts the search, the smoothing window and the search start), we changed each parameter of the onset rule one at a time and observed that mice got the same call in 90–100% of cases and an onset within 1 month of that of the original onset rule in 86–100% (**Figure S15A**). The effects of the diets did not depend on these choices either: in all 22 single changes, CR lengthened the decline and IF did not, and all DR diets delayed the onset in 20 of the 22 variations (**Figures S15B** and **S15C**). In 100 random combinations of all parameters, CR lengthened the decline in 89–93, IF did not in 95–100, and the later onset accounted for a larger share of the lifespan gain under both IF diets than under both CR diets in 95 out of 100 tested combinations (**Figures S15D–S15F**). The mean onset of a group differed from that expected from its lifespan alone, from 1.8 months later under AL to 2.8 months earlier under 40% CR in DO mice and from 0.8 months later to 1.4 months earlier in SLAM mice (**Figure S15G**). Within each DO diet and SLAM strain and sex, the onset rose by only 0.24–0.51 months per month of lifespan, indicating that it does not represent a fixed time before death (**Figure S15H**).

The onset rule uses the whole weight record, up to death; we call these onsets retrospective. To find the onset as it happens, so that it can serve as an endpoint in aging studies, we used only the weights recorded up to each weighing: the depth of smoothed weight below its running peak and age gave the probability of being past the onset (**Figures S16A–S16C**). Cross-validated against the retrospective state, this probability separated animals past their onset from those before it with an area under the curve of 0.91 in DO mice, 0.94 in SLAM mice, 0.80 in rhesus monkeys, and 0.86 and 0.83 in marmosets and vervets, and it was well calibrated (**Figures S16D–S16H; Table S5G**). In mice, the share of animals with a probability of at least 0.5 rose from 6–13% in the 3 months before the retrospective onset to 15–37% in the first month after it, 68–87% in the second and 96–98% in the third (**Figure S16E**). Specificity was lowest under 40% CR (74%, against 84–92% on the other diets), where weight also falls for reasons other than terminal decline, and sensitivity was low in rhesus monkeys (31% in females and 40% in males), whose weights were averaged over 3-month intervals (**Figures S16F–S16H**). Smoothed weight more than 5% below the running peak about doubled the risk of death in every cohort (HR 1.5–2.4). This held when weight relative to peers was taken into account, in all cohorts except vervets (HR 1.54, p.adj = 0.067), and in DO mice when the fat-to-lean ratio was taken into account (HR 2.16, 1.71–2.72; **Figure S16I**).

The search start, chosen in mice from the end of the weight response to the diets (15 months; 12.5 years in monkeys), was also close to the best for reading the onset before death. Scored against onsets found with an earlier search, so that the start was not assumed, the start that best separated animals past and before their onset (highest Youden J) was 15.25 months in DO mice on AL, 15–16 months in DO mice on DR, 13–15.25 months in SLAM mice and 12–14.25 years in monkeys. J at the start was within 0.02 of the best in every group of mice and within 0.04 in monkeys, and this start missed only 1–9% of onsets in mice and 0–10% in monkeys (**Figures S17A–S17F**).

In the DRiDO study stopped at 22 months of age, when 72% of AL mice were still alive, the onset already showed the delay under 1D IF, 2D IF and 20% CR (HR 0.36–0.54; p.adj ≤ 0.016), whereas death showed the delay only under 40% CR (HR 0.27), and under all four diets by 24 months (**Figure S17G**). Therefore, for IF, the onset was the stronger endpoint at every stop age, whereas for 40% CR death was.

Read at death, the death-blind onsets led to the same conclusions about DR as the retrospective ones (**Figures S17H–S17L**). All four DR diets delayed the onset (by 1.7, 3.0, 2.3 and 5.3 months under 1D IF, 2D IF, 20% CR and 40% CR, respectively; p.adj ≤ 6 × 10^−4^), IF did not change the decline (p.adj ≥ 0.44), and the decline was longer under CR, significantly under 20% CR (+29%, p.adj = 0.048) and trended under 40% CR (+20%, p.adj = 0.10). The lengthening under CR was smaller than with the retrospective onset rule because the death-blind onset came later in some CR mice: it was a median of 1.0 month later than the retrospective onset in every diet, but more than 3 months later in 12% of mice under 20% CR and 23% under 40% CR, against 3–6% on the other diets, as the slow start of a decline under CR looks like a fluctuation until weight has fallen further.

Thus, neither the onset detection accuracy nor the main conclusions that CR lengthens the decline, and that IF does not, depend on the exact parameters of the onset rule. The onset can also be detected from the weights recorded while animals are alive, making it a potential endpoint for aging studies.

### The two-phase model of lifespan

We developed a two-phase model of healthspan and lifespan (**Figure 8J**), which builds on the notion that a dynamic process consists of states separated by thresholds^28^ and that, with age, an organism returns to homeostasis less readily^29^, while damage accumulates throughout life^30^.

According to the model, an organism reaches a relatively stable physiological state during development, remains in it for most of its adult life, and returns to it after stress pushes it away. The onset of terminal decline is the health threshold the organism crosses, and terminal decline is the period from the onset to death. Our model also predicts that health declines slowly until the onset of terminal decline and faster after it. For an individual with an onset, lifespan *L* is the sum of the age at onset *A* and the decline duration *D*,

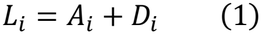

so that the difference in mean lifespan between an intervention and its control, written Δ, divides exactly into two parts:

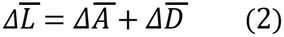

We demonstrated that the onset of a terminal decline can be located from repeated measurements, so that the age at onset and duration of terminal decline can be measured directly. Consequently, an intervention that extends lifespan may keep an organism in a slowly declining yet relatively healthy state for longer, or keep it alive for longer after that state is lost (**Figure 8K**). In DO mice, all DR regimens delayed the onset, and CR also slowed the decline (**Figure 8L**).

## DISCUSSION

Adult aging is associated with the gradual decline in various organismal functions, culminating in death. By following aging trajectories until death, we found that the physiological decline has the same structure in the majority of mice, nonhuman primates and humans across different cohorts, both on average and in individuals. On average, physiological traits and plasma molecules changed before death in a particular order, in mice starting with depletion of body structure and immune reserves about 2 years before death and ending with falls in body temperature, food intake and voluntary activity in the last months. In individuals, animals maintained a relatively stable, slowly declining physiological state until their own onset of terminal decline, after which they lost weight without recovery until death.

The average changes before death followed a similar order in the two mouse cohorts, and monkeys shared many of these changes, although in a different order. In DO mice, plasma proteins, metabolites and lipids changed in the same waves as physiological traits and together with them in co-varying modules, which began to change at different times before death, and most modules held together in every diet. A similar order across cohorts and individuals would be expected if the weakest systems that are non-vital for daily survival, like fat reserves, are depleted first and the critical systems that are necessary for survival, such as body temperature and food intake, fail last. Indeed, among the first traits to change before death were body structure and energy reserves: bone mineral density and body weight, followed by fat, in mice, and glucose and body weight in monkeys, so the loss of the stable state may begin as a failure to keep energy balance.

Earlier conceptual models of aging suggest how the sequence of thresholds may arise (**Video S1**). In the sensory metabolic pendulum model, metabolism “swings” between the states of pursuit and maintenance in attempts to reach and maintain ephemeral homeostasis^29^. Every swing away from homeostasis generates various forms of damage due to the imperfectness of biochemical processes^31^. This damage accumulates as the deleteriome^30,32^, and with age the metabolic pendulum returns to homeostasis less readily. Accumulated damage pushes the organism towards the next threshold and lowers the barrier to crossing it, raising the probability that a specific damage triggers the critical deleterious transformation^28^. In this view, the organism remains in a relatively stable state while damage accumulates, crosses a threshold when a specific damage occurs, and settles in a new, less healthy state, so that physiological traits change in a sequence of thresholds (**Figures 2M and 4U**). As more and more systems cross their thresholds into states of lower function, the swings become larger and damage accumulates faster, so each lower state of health would not last as long as the one before, which fits the faster decline after the onset of terminal decline.

Healthspan has no agreed definition or validated measure^33^. It is usually described as the part of life spent in good health, free of chronic diseases and disability^33,34^, and in people it is estimated as disability-free or health-adjusted life expectancy^34,35^. In laboratory animals, healthspan is measured with functional tests of activity, strength, stress resistance or frailty, and there is no agreed set of tests in mice^36^. Here we define healthspan as the time until the onset of terminal weight loss. Mice past the onset were not necessarily immediately sick, but they became frailer than their peers, and more than 3 months after the onset their risk of death was about twice that of stable mice. Our definition of healthspan does not depend on a particular disease or test and can be measured in animals from routine weighing. The onset marks the point after which an individual no longer returns to its stable physiological state. Although the individual onset of terminal decline is based on weight alone, it marks a change across many systems: after the onset, body weight and composition, body temperature, red blood cells and bladder function declined faster than before the onset or than in mice that were still stable; frailty rose faster, and plasma albumin, coagulation factor XIII and extracellular matrix proteins fell, whereas proteasome subunits and acute-phase proteins rose. These changes were not isolated: 7 of the 9 co-varying modules, groups of physiological traits and plasma features that vary together across mice, moved further toward their terminal change in mice past the onset, from red blood cells and platelets to body size and lipoproteins, adaptive immunity, and activity and energy, whereas at the earlier test, before most onsets, none of them differed. Together, these changes indicate a diminishing capacity to maintain homeostasis across multiple systems. Thus, our definition of the healthspan is closest to the definition of healthy aging as the maintenance of functional ability, which depends on intrinsic capacity^37^. However, diseases of aging that develop in the stable phase without a lasting fall in weight are not captured by this definition. Interestingly, in the UK Biobank, the mean yearly fall in intrinsic capacity was larger in decedents closer to death, whereas a plasma proteomic mortality score was higher in future decedents than in survivors of the same age but changed with chronological age and not time before death^38^. In DO mice, some modules likewise followed age, such as triglycerides and PUFA lipids, whereas others, such as red blood cells and platelets and methylated metabolites, followed the time before death.

The DR regimens changed the two phases differently (**Figure 8L**). All DR regimens delayed the age at onset. IF extended life mainly through this delay, whereas CR also lengthened the terminal decline, during which weight was lost more slowly. Without any intervention, C57BL/6 males and females reached similar lifespans through different combinations of the two phases, and longer-lived AL DO mice differed from shorter-lived ones mostly in the duration of decline. The rule we used to locate the onset did not force this pattern. In IF mice, the onset varied between individuals as much as the decline, and the longest-lived 2D IF mice differed from the shortest-lived more in onset than in decline. Which phase varies more between individuals therefore depends on the conditions, and the one that varies most between untreated individuals is not necessarily the one that an intervention changes. The compounds that extend mouse lifespan in the Interventions Testing Program could be tested in the same way, to see which of them delay the onset and which slow the decline.

Our model agrees with earlier two-phase models but divides late life at a different point. The Smurf phase in flies and mice covers the last days or weeks^39,40^ and its closest counterpart in our study is the fall in body temperature in the last 2–3 months, a known marker of imminent death^41^. The onset we identified precedes that collapse by months, so our terminal decline measure can be read as a longer and milder decline that ends in a Smurf-like phase. Two other analyses of the same DRiDO cohort bear on these results. A hidden Markov model of the weight series classified each 10-day step as weight gain, stable weight or weight loss^14^. In AL mice, the longest period of weight loss began late in life (at a median of about 80% of lifespan), whereas under 40% CR it began at about 40% of lifespan, and CR reduced the time spent losing weight late in life. The weight-loss state of that model reflects relatively fast loss, so the slow terminal loss we observed under CR would mostly fall into its stable state, which can reconcile the two analyses. In the same DRiDO mice, plasma metabolites, lipids and proteins changed in two phases, with an acceleration beyond 85% of lifespan (on average 116 days before death in AL and 147 days under 40% CR)^15^. The longer terminal phase under CR is thus seen in systemic molecular changes as well as in body weight. Fitted by time before death, as were the physiological traits, most plasma features with a terminal change began to change earlier than this acceleration, a median of 8.1 months before death (IQR 3.5–15.0; 473 of the 653 more than 3.8 months, or 116 days, before death), in the same waves as the physiological traits.

Our model also helps explain a paradox, in which DR extended lifespan while lowering body weight and fat, yet within dietary groups the mice that kept weight and fat lived longer^13^. Fat mass measured by non-invasive methods, such as DXA, NMR, or EchoMRI, depends on two properties: the volume and the number of adipocytes. Food restriction likely reduces the size of adipocytes through negative energy balance, and such smaller adipocytes are associated with youthfulness and better metabolic health^42^. We measured terminal decline from each mouse’s own stable weight after its initial response to the diet, which separates the lower weight that comes with restriction, likely reflecting smaller adipocytes, from the weight lost before death, which may also involve a loss of functional adipocytes. Measured this way, the paradox disappears – restricted mice are lighter, but within dietary groups, mice that lose fat are those approaching death. The same paradox appears in human epidemiology as reverse causation, where illness-related weight loss distorts the relationship between weight and mortality^43^. Our human analyses show both sides of it. Decedents carried an excess of weight over the matched level for more than a decade, which is the association that cross-sectional studies measure, and that excess disappeared as death approached, even in the longest-lived individuals. Centenarians kept their excess until the last few years of life, as expected if exceptional longevity comes mainly from a later onset.

The traits that predicted the onset differed in part from those that predicted lifespan and decline duration. In both mouse cohorts, higher body weight up to 9 months of age predicted both an earlier onset and a shorter life, consistent with the link between large body size and short life in mice^44^. In DRiDO, a higher fraction of naïve CD8 T cells predicted a later onset, a longer lifespan, and a longer decline, whereas weight kept during phenotyping, a measure of stress resistance^13,45^, predicted only a longer lifespan. Better metabolic flexibility and motor performance and lower plasma lipids predicted only the onset, and features of immune aging^46,47^, lean mass and many plasma proteins predicted only lifespan. Body composition measurements separated the two phases in DRiDO, where fat at 10 months and body weight at 12–15 months predicted only the onset and lean mass only lifespan, but not in SLAM, where more fat and more lean mass each predicted both an earlier onset and a shorter life, and heavier and fatter mice also declined for a shorter time.

Mice that died without a detectable decline may represent a different route to death, possibly from acute causes that do not lead to weight loss, recalling the two forms of death described in nematodes^48^ and the distinct trajectories that precede sudden and progressive deaths in humans^49^. These deaths were more frequent under IF than under AL or 40% CR, but including them did not change the conclusions. Because damage accumulates throughout life^30,50^, the onset may mark the point at which the organism can no longer compensate for it. Prioritizing analysis of animals that died after the onset of the terminal decline may reduce noise in lifespan data, as those deaths are more likely related to aging. A new cohort with necropsy, and with frailty and other traits measured at each weighing, would show how these mice die and whether the average order of changes holds within each individual.

The onset can also be detected while animals are alive. Based on the weights recorded so far, the probability of being past the onset rose within 1–2 months of the retrospective onset in mice, and in an interim look at the DRiDO study, the onset showed the effects of IF and 20% CR before death did. Routine weighing could therefore be used to screen interventions for those that delay the onset, in studies shorter than lifespan studies, with death and the retrospective onset confirming the result at the end, although the number of animals needed for such screens remains to be estimated, because many mice die without a detectable onset.

In conclusion, the onset of terminal decline is a conserved feature of mammalian aging. Physiological decline happens, on average, in a particular order in mice and monkeys, and many physiological changes before death are shared between them. Locating the onset using frequent routine measurements in individual animals divides adult life into healthspan, a period of a relatively stable organismal state during which health slowly declines, and the terminal phase, when the decline accelerates. Measuring both phases can determine how exactly an intervention extends life, as shown for the dietary restriction case. Lastly, the onset can serve as an earlier endpoint in studies of interventions that aim to extend healthy life.

### Limitations of the study

The onset of terminal decline was identified primarily based on body weight at the individual level. We were also able to identify individual onsets of terminal decline for body temperature, which was measured frequently enough in SLAM mice. Other parameters had average onsets of terminal decline before death, and likely have individual onsets of terminal decline, but they were measured too rarely to locate an onset in individual animals. A decline that does not involve weight loss would therefore be missed, which may account for some of the deaths without a detectable onset. Euthanasia may have ended some declines early, although euthanized mice did not have shorter declines than mice found dead, and the effects of DR were similar in mice found dead only. All DRiDO mice were female, and SLAM did not test DR, so we could not ask how DR changes the two phases in males^7^. Causes of death were not determined in DRiDO^13^, so the contribution of neoplasia, the most common cause of death in genetically heterogeneous mice^51,52^, is unknown. In humans, measurements were years apart, so onsets could be located only to the nearest interview. In DRiDO, plasma was sampled only three times, so the plasma changes in the last months of life rest on fewer samples than the changes in most physiological traits.

## RESOURCE AVAILABILITY

### Lead contact

Requests for further information and resources should be directed to and will be fulfilled by the lead contact, Vadim N. Gladyshev.

### Materials availability

This study did not generate new unique reagents.

### Data and code availability

DRiDO data analyzed in this study are publicly available from the original study^13^ (Source Data of the original publication and https://doi.org/10.6084/m9.figshare.24600255) and from the repositories https://github.com/calico/DRiDO_Paper_Release, https://github.com/calico/do_bwd and https://github.com/levlitichev/DRiDO_microbiome, and plasma proteomics, metabolomics and lipidomics data from the repository of the companion study^15^ (https://github.com/calico/drido-multiomic-paper). SLAM and Wisconsin monkey data are available from Zenodo (https://doi.org/10.5281/zenodo.5167639). Data of the Primate Aging Database are available from https://primatedatabase.org/. HRS data are available from https://hrsdata.isr.umich.edu. UK Biobank data are available to approved researchers through the UK Biobank Access Management System (https://www.ukbiobank.ac.uk).

Analysis code will be deposited in a public repository upon publication.

Any additional information required to reanalyze the data reported in this paper is available from the lead contact upon request.

## ACKNOWLEDGMENTS

This project was supported by a Longevity Impetus Grant from Norn Group to A.M. and NIA grants to V.N.G. We thank the authors of the DRiDO, DRiDO plasma multiomics, SLAM and Wisconsin studies and the contributors to the Primate Aging Database for making their data and code publicly available. This research was also made possible using data obtained from the Primate Aging Database (https://primatedatabase.org/), an initiative of the National Institute on Aging.

## AUTHOR CONTRIBUTIONS

A.M., A.T., and V.N.G. conceived and designed the study. A.M., A.T., K.Y., S.A.A.D., A.O., and G.P. analyzed the data. A.M. and A.T. drafted the manuscript. V.N.G., J.M.V.R., and U.A. supervised the project. V.N.G. secured funding. All authors reviewed, edited, and approved the manuscript.

## SUPPLEMENTAL INFORMATION

Document S1. Figures S1–S17

Table S1. Lifespan of DO mice by diet, and traits and plasma features of mice that died before the next measurement compared with mice of the same diet that lived longer, related to Figure 1

Table S2. Average terminal changes of every DRiDO parameter and plasma feature, within-mouse predictive links, co-varying modules and differences between lifespan quartiles, related to Figures 2 and 3

Table S3. Average terminal changes and within-mouse predictive links between traits in SLAM mice, related to Figure 3

Table S4. Average terminal changes and within-monkey predictive links in rhesus monkeys, common marmosets and vervets, related to Figure 4

Table S5. Individual onsets of terminal decline in DRiDO and SLAM mice and in monkeys, related to Figure 5

Table S6. Predictors of the onset of terminal decline, lifespan and decline duration in DRiDO and SLAM mice and in rhesus monkeys, related to Figure 6

Table S7. Traits and plasma features around the onset, the two phases and dietary restriction in the DRiDO study, related to Figure 8

Video S1. The sequence of thresholds as a pendulum moving down a cascade of basins, related to Figure 2

Schematic animation of Figure 2M. Seen from the side, the ball (the organism) rests in a basin, a relatively stable state; seen from another angle, it is a pendulum that swings between pursuit and maintenance around homeostasis^29^. Every swing generates damage (black particles) that accumulates as the deleteriome^30^, pushes the organism towards the threshold and fills the basin, lowering the barrier left to cross. A specific damage (purple) then pushes the organism past the threshold^28^ into the next, less healthy state. With age, the swings grow and damage accumulates faster, so that each state is shorter, until death. The basins are the six waves of terminal changes in DO mice, with the range of their onsets before death, the numbers of physiological traits and plasma features, and the traits and plasma features named in Figure 2M, colored by physiological group and plasma feature type. Health is shown by the color of the ball, from good (red) to bad (white), and by the bar that first runs along the path of the ball and then, at the top left, drops at each threshold; the gauge on the right shows the accumulated deleteriome. Times are not to scale.

## STAR★METHODS

## KEY RESOURCES TABLE

| **REAGENT or RESOURCE** | **SOURCE** | **IDENTIFIER** |
|---|---|---|
| **Deposited data** |  |  |
| DRiDO lifespan, phenotypes and Source Data | Di Francesco et al.<sup>13</sup> | https://github.com/calico/DRiDO_Paper_Release; https://doi.org/10.6084/m9.figshare.24600255 |
| DRiDO body weights (10-day series) and chromosome 18 genotype | Prateek et al.<sup>14</sup> | https://github.com/calico/do_bwd |
| DRiDO housing boxes and gut microbiome | Litichevskiy et al.<sup>53</sup> | https://github.com/levlitichev/DRiDO_microbiome |
| DRiDO plasma proteomics, metabolomics and lipidomics | Fleischman et al.<sup>15</sup> | https://github.com/calico/drido-multiomic-paper |
| SLAM mice and Wisconsin rhesus monkeys | Palliyaguru et al.<sup>17</sup> | https://doi.org/10.5281/zenodo.5167639 |
| Primate Aging Database | National Institute on Aging<sup>19</sup> | https://primatedatabase.org/ |
| Health and Retirement Study (RAND HRS Longitudinal File 2022, V1) | University of Michigan; RAND Center for the Study of Aging | https://hrsdata.isr.umich.edu |
| UK Biobank (application 21988) | UK Biobank<sup>21,22</sup> | https://www.ukbiobank.ac.uk |
| **Experimental models: Organisms/strains** |  |  |
| Mouse: J:DO (Diversity Outbred), female | The Jackson Laboratory; Di Francesco et al.<sup>13</sup> | RRID:IMSR_JAX:009376 |
| Mouse: C57BL/6J | Palliyaguru et al.<sup>16,17</sup> | RRID:IMSR_JAX:000664 |
| Mouse: UM-HET3, (CByB6F1/J × C3D2F1/J)/J | Palliyaguru et al.<sup>16,17</sup> | RRID:IMSR_JAX:036603 |
| Rhesus monkey (*Macaca mulatta*) | Primate Aging Database<sup>19</sup>; Wisconsin study<sup>4,5,18</sup> | N/A |
| Common marmoset (*Callithrix jacchus*) | Primate Aging Database<sup>19</sup> | N/A |
| Vervet | Primate Aging Database<sup>19</sup> | N/A |
| **Software and algorithms** |  |  |
| R 4.3.3 | R Core Team | https://www.r-project.org |
| lme4 1.1-35.1 | Bates et al. | https://cran.r-project.org/package=lme4 |
| survival 3.5-8 | Therneau | https://cran.r-project.org/package=survival |
| sandwich 3.1-0 | Zeileis et al. | https://cran.r-project.org/package=sandwich |
| ggplot2 3.4.4, patchwork 1.2.0, ggrepel 0.9.5, ggforce 0.4.1, cluster 2.1.6, diptest 0.77-0 | CRAN | https://cran.r-project.org |
| igraph 1.6.0 | Csárdi and Nepusz | https://cran.r-project.org/package=igraph |
| Python 3.13.18 | Python Software Foundation | https://www.python.org |
| lifelines 0.30.3 | Davidson-Pilon | https://lifelines.readthedocs.io |
| statsmodels 0.15.0 | Seabold and Perktold | https://www.statsmodels.org |
| scikit-learn 1.9.1 | Pedregosa et al. | https://scikit-learn.org |
| Analysis code | This paper | Deposited in a public repository upon publication |

## EXPERIMENTAL MODEL AND STUDY PARTICIPANT DETAILS

### Data

We used data from the DRiDO study^13^. Female Diversity Outbred mice (generations 22–24 and 26–28) were enrolled in 12 birth cohorts, housed in groups of eight and randomized by housing group at 6 months of age to AL, 1D IF, 2D IF, 20% CR or 40% CR. Lifespan and death status of the 937 mice alive at 6 months were taken from the Source Data of Fig. 1 of the original paper; frailty index, body temperature and fasting glucose (batch-corrected values as provided) from the Source Data of Fig. 3; and fat and lean mass from the Source Data of Extended Data Fig. 5. Test ages and all other phenotypes were taken from the phenotyping file of the authors’ code repository, and body weights on a 10-day grid (weights recorded every 7–10 days, with ages rounded to the nearest 10 days, repeated values averaged and 4.8% of grid points filled by linear interpolation) and the genotype at the chromosome 18 lifespan locus from the repository of a companion study^14^. We kept the authors’ coding of deaths: accidental deaths (n = 11) and deaths after mishandling (n = 2) were censored, and all other deaths were counted as events, as in the original study. For longitudinal analyses we also excluded mice recorded as failing to recover after a procedure (n = 8). For the analysis of all measured traits, values of every trait at every test were taken from the file of all data released with the original study (AllData_20230731.csv), in which the authors had adjusted values for batch and, for cell proportions and several counts and activity measures, applied logit or log transformations; we used these values without further transformation. Gut microbiome profiles of stool sampled about every 6 months, from a companion study of the same mice^53^, came from the same release: centered log-ratio abundances of the 100 most abundant genera, Shannon and Simpson diversity, Chao1 richness, the first three principal coordinates of genus-level Bray–Curtis dissimilarities, and uniqueness, the Bray–Curtis dissimilarity of the genus composition of a sample to the most similar other sample. Plasma proteins, metabolites and lipids came from the repository of a companion study of the same mice^15^: the normalized log2 abundances of the 1,512 annotated features (637 proteins, 523 metabolites and 352 lipids) in plasma collected at about 5.5, 16.6 and 28.5 months of age, 2,192 samples of the 916 mice that died a natural death. Two samples dated after death were left out, and four samples without a collection date were given the date of their box-mates, which were sampled together. Proteins are named by their gene symbols. Ages are given in months of 30.4 days.

### Housing boxes

Box identity is not included in the published Source Data. We took the housing ID from the animal data file released with a companion study of this cohort^53^ (AnimalData_Processed_20230712.csv in https://github.com/levlitichev/DRiDO_microbiome). All 937 mice matched by ID, with identical lifespan and death status. The housing IDs matched the published design: 120 boxes with exactly eight mice at enrollment, 24 per diet, one diet and one birth cohort per box, and eight different ear-notch codes and consecutive mouse IDs within each box. We used the box assigned at enrollment, the unit of randomization.

### Ethics

This study used de-identified data from completed studies. HRS is conducted by the Institute for Social Research of the University of Michigan with the approval of the University of Michigan Institutional Review Board, and participants gave informed consent. The UK Biobank has approval from the North West Multi-centre Research Ethics Committee, all participants gave written informed consent, and UK Biobank data were used under application number 21988. The mouse and monkey data were collected under the approvals reported in the original publications.

## METHOD DETAILS

### Lifespan analysis

Survival was analyzed in Python (lifelines^54^, statsmodels^55^). Kaplan–Meier curves^56^ were estimated with 95% confidence bands from the log–log transformed Greenwood variance. Median lifespan was the first age at which survival fell to 50% or below, and maximum lifespan the first age at which it fell to 10% or below. All ten pairs of diets were compared, each as less vs more restricted diet. Pooled tests treated mice as independent: the log-rank test, a Cox proportional hazards model^57^ with Efron ties, the Wang–Allison test of maximum lifespan^58^ (threshold, the age at which Kaplan–Meier survival of both diets combined first fell to 10% or below; Fisher’s exact test; mice censored before the threshold excluded) and a Cox model with a diet × ln(age) term fitted on counting-process data.

Box-adjusted tests used a discrete-time proportional hazards model on deaths per box per scoring interval, with intervals ending on the days on which deaths were recorded and the first interval starting when the diets began (day 182). The model had a complementary log-log link, an offset for interval length, a natural cubic regression spline of age with 4 degrees of freedom as baseline and a diet term, with standard errors clustered by box and a t-test with G − 1 degrees of freedom, where G is the number of boxes in the pair. A diet × ln(age) term in the same model tested whether the HR changed with age, and maximum lifespan was compared by a t-test on the fraction of mice in each box alive beyond the Wang–Allison threshold. p values were adjusted by the Benjamini–Hochberg method^59^ across the ten comparisons, separately for each test. Hazard trajectories were fitted for each diet with the same discrete-time model without a diet term.

### Trajectories by survival group

Body temperature and the frailty index (5, 10, 16, 22, 28 and 34 months), the gut microbiome (stool sampled about every 6 months) and every other parameter measured at three or more tests were analyzed by survival group, defined as the last measurement point a mouse reached. Test dates were calculated from date of birth and age at test; mice from the same box were always tested on the same day. A mouse was included if it had a value at every point up to its last (gaps were allowed for the gut microbiome) and either died before its box’s next test, including mice found dead on that day before testing, or was measured at the final point. Mice that missed an earlier point or were alive at the next test without a value were excluded. Because the first two cohorts were not examined at 5 months, the frailty index and body temperature were compared from 10 months in **Table S1B**. The trajectories started at 10 months for the frailty index, body temperature, single frailty items and gut microbiome, and at the measurement before the diets began (5, 3 and about 5.5 months) for immune cells, metabolic cages and fasting glucose, which were measured only twice after the diets began. Mice that died within 7 days after a measurement were excluded from the trajectories. Body weight was analyzed from the 10-day weights of mice that died from 10 months of age. Mice were grouped by age at death in the intervals between frailty tests (10–16, 16–22, 22–28, 28–34 and ≥34 months), and the monthly mean weight of each group was followed from 6 months to the start of its interval, when all of its mice were alive, and joined to the mean of their last weights before death, placed at the mean age at death. The last weight before death was compared with the mean weight, in the same month of age, of mice of the same diet that died in later intervals, and the difference was averaged over diets and intervals.

For every parameter measured at three or more tests (167 traits, 22 single frailty items and 107 gut microbiome features; **Table S1C**), mice that died before the next test of the same parameter (more than 7 days after their own test) were compared with mice of the same diet alive at the next test, at each test except the last: the value in SD units of the test was regressed on diet × test and an indicator of death before the next test, with standard errors clustered by box, and p values were Benjamini–Hochberg adjusted within each family. Whether the difference depended on diet was tested in the same model with a diet × death interaction (Wald test of the four interaction terms, Benjamini–Hochberg adjustment within each family). For **Figures 1E** and **S1A**, the difference between diets at each test was removed (value minus the mean of its diet at that test plus the mean of all mice at that test), values released as ln or logit were back-transformed, and the survival groups of all diets were averaged together (groups with at least 5 mice). **Figures 1B–1D show body weight, the frailty index and body temperature, Figure 1E ten other parameters with a difference,** from five assays, and **Figure S1A** the other 64. Plasma features were compared in the same way at the 5.5- and 16.6-month samples, in SD units of each sample, with diet × weekday of collection added to the model, and p values were Benjamini–Hochberg adjusted within proteins, metabolites and lipids. For **Figures 1F and S1B**, plasma values were adjusted for diet and weekday of collection (value minus the mean of its diet and weekday at that sample plus the mean of all mice at that sample), back-transformed from log2 and expressed as a percentage of the mean of all mice at the 5.5-month sample; **Figure 1F** shows the ten features with the largest differences among the features measured in at least half of the samples, with near-duplicates shown once, and **Figure S1B** the next 50 and, on a second page, the other 224.

### Terminal-change model

Measurement *j* of mouse *i* was expressed as time before death, *t_ij_* = *L_i_* − *a_ij_*, where *L_i_* is lifespan and *a_ij_* age. Each parameter was fitted with a linear mixed model (lme4^60^, maximum likelihood):

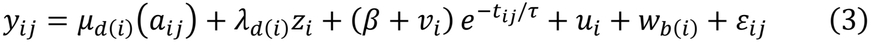

Here *y* is the measured value (body weight, fat and lean mass in g, fat-to-lean ratio, glucose in mg/dl, frailty index and temperature in °C), *μ_d_* is the stable level of diet *d* at each measurement point (for body weight, a natural spline of age with 6 degrees of freedom per diet, using monthly weights from 6 months), *z* is standardized lifespan, with coefficient λ*_d_* for each diet, *t* is time before death in months, β is the change at death (β*_d_* in models with diet-specific changes), τ is the time constant, *u* and *v* are uncorrelated random effects of each mouse (on its level and on its change at death), w is a random effect of each housing box and ε is the residual. Residuals were treated as independent, although repeated values of the same mouse, monthly weights above all, are serially correlated, so the confidence intervals of τ are likely too narrow and tests for body weight are approximate; diets were therefore compared by the onsets of individual mice. Written as a function of age, the terminal phase *ψ_i_*(*a*) = (*β* + *v_i_*)*exp*[−(*L_i_* − *a*)/*τ*] obeys

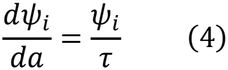

so that each trait moves away from its stable level at a rate proportional to its current deviation, with growth rate 1/τ.

The exponential term never reaches zero, so the start of the change was defined by convention as the time before death at which a fraction *f* of the final change has occurred:

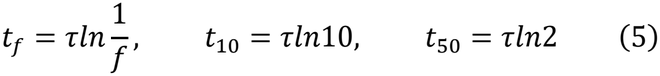

We report *t*_10_ as the onset of the average change and *t*_50_ as the half-time. τ was estimated by profile likelihood over a grid from 0.25 to 30 months, in linear steps of 0.25 months up to 3 months, 0.5 months up to 10 months and 1 month above (4 to 16 months in steps of 0.5 months for body weight), with 95% intervals from a log-likelihood drop of 1.92. The change at death for all diets came from a model with a common β, and diet differences in β were tested by a likelihood-ratio test with 4 degrees of freedom, with Benjamini–Hochberg adjustment across the six parameters other than body weight. A broken-stick model with no change until *c* months before death and a linear change afterwards was compared by maximized log-likelihood. For body weight and fat mass, dependence of the terminal change on lifespan was tested by adding a term β_1_*z_i_* exp(−*t_ij_*/τ) to **equation (3)**, keeping τ common to all mice, by a likelihood-ratio test with 1 degree of freedom and Benjamini–Hochberg adjustment across the two. For Figures **S5E**– **S5N**, body weight was also fitted separately in each diet, with its own τ (grid 0.5 to 24 months). For figures, values minus the fitted non-terminal part of the model were averaged in bins of time before death and expressed as a percentage of the mean fitted age- and diet-matched level of the measurements in the last 6 months of life (of each diet for diet-specific fits; body temperature in °C). To compare the quartiles in every trait and plasma feature (**Figures 3A**, **3B and S5O–S5T**), these values were divided by the change at death of the trait, so that 0 is the matched level and 1 the average change at death. The difference between the quartiles was estimated as a linear trend across the four quartiles, expressed as the difference between the shortest- and the longest-lived quartile (Q1 − Q4), from linear models with 3-month age bins (same age) or the bins of time before death of the figures (same time before death), among cells of quartile and bin with at least 10 measurements, with standard errors clustered by mouse and Benjamini–Hochberg adjustment across traits and, separately, across plasma features. Rhesus monkeys (**Figures S8Q and S8R**) were compared in the same way, with 2-year age bins and bins of years before death, cells with at least 20 measurements and standard errors clustered by monkey. For **Figures 5C and 5D**, the same values were averaged for mice with an onset only, and a + B·exp(−t/τ) was fitted to them separately in each lifespan quartile, where a is the offset of the quartile from the matched level, with a random intercept for each mouse and τ by profile likelihood over a grid from 0.5 to 24 months; SLAM mice (**Figures 5G and 5H**) and rhesus monkeys (Figures 5K and 5L; τ grid 0.25 to 8 years) with an onset were analyzed in the same way, in the lifespan quartiles of all animals of the body-weight model.

### All measured traits and the order of terminal changes

Every DRiDO trait measured at three or more tests was fitted with the model of equation (3), with test × diet as the stable level (167 traits; 22 single frailty items, scored 0, 0.5 or 1, as a separate family; ranges of metabolic-cage measures and traits that duplicated others were left out). Fat mass was total minus lean tissue mass, and the fat-to-lean ratio fat divided by lean mass.

τ was chosen on the grid above, the change at death came from the model with one β for all diets, and p values of the Wald test of β were Benjamini–Hochberg adjusted within each family. A trait had a terminal change when p.adj < 0.05 and τ was below the upper end of the grid. To compare traits measured in different units, the change at death was also divided by the SD of all values of the trait. The robustness of the onsets was tested by resampling housing boxes with replacement within diet (50 resamples, the same resample for all traits), with τ re-estimated in each resample on a coarse grid and then on the full grid around its best value; we report the 95% percentile interval of the onset and the probability that it fell in the same window (more than 12, 6 to 12 or less than 6 months before death) as the point estimate. Microbiome features (891 natural deaths, 2,942 stool samples) were fitted in the same way, with the sampling wave as the test. Plasma features (916 natural deaths, 2,192 samples) were fitted in the same way, with sample × diet and diet × weekday of collection (Monday or Tuesday–Thursday) as the stable level, as the companion study adjusted for fasting in CR mice sampled on Mondays^15^, and p values were Benjamini–Hochberg adjusted within proteins, metabolites and lipids. Traits were grouped by physiology for **Figures 2**, **4, and S2** (body size and composition, energy metabolism, voluntary activity, strength and coordination, frailty and temperature, red blood cells and platelets, immune cells, bladder function, and, in monkeys, proteins and liver, kidney and electrolytes, and blood pressure). For **Figure 2M**, the 92 traits with an onset within the measured range (36 months or less before death) were grouped into six waves by k-means clustering of the logarithm of the onset (k = 6, started at the quantiles), and the 3 gut microbiome features with a terminal change and the 653 plasma features with an onset within the measured range joined the nearest wave on the logarithmic scale. The onsets did not form separate groups (Hartigan’s dip test of unimodality^61^ on the logarithm of the onset, p = 0.23), and the waves divide this continuum: k = 6 had the highest gap statistic^62^ (500 reference sets; 0.208, against 0.207 for k = 5 and 0.145 for k = 7), although by its one-standard-error rule a single group could not be rejected, as for a continuum, and the three latest waves were identical with k = 5, 6 and 7. The onset of body weight from the fit to monthly weights (19.6 months) was used wherever onsets were shown or compared (**Figures 2**, **3A, S2 and S4B**; **Tables S2C and S2D**). For Figure 4U, the 25 rhesus measurements with a terminal change were grouped in the same way into four waves (k = 4), the number with the highest gap statistic (0.196) and average silhouette width (0.72). Unlike those of mice, their onsets formed separate groups (dip test, p = 0.018). In both figures, a trait or plasma feature is named only when the 95% CI of its onset lies between the median onsets of the neighboring waves.

Within-mouse predictive links between traits (**Figure S4B; Table S2C**) were tested for every ordered pair of DRiDO traits with a terminal change from different tests and different physiological groups (5,334 pairs); pairs within a group were left out, because many are different measurements of the same cells or tissues. Values were expressed as the deviation from the mean of the same diet at the same test, in SD units of that test. For each test of trait A and each pair of consecutive tests of trait B, the first no later than 1 month after the A test and the second 3–15 months after it, the value of B at the second test was regressed on its value at the first test, the value of A, diet and a natural spline (3 df) of months before death at the second B test, with a term for each combination of tests when there was more than one; pairs with fewer than 150 observations were left out. Standard errors were clustered by housing box, and p values were Benjamini–Hochberg adjusted across the 5,334 pairs. A link was concordant when a deviation of A in the direction of its own terminal change predicted a change of B in the direction of the terminal change of B, and forward when the average change of A started before that of B (onsets as in **Table S2B**); the numbers of forward and backward links were compared by a sign test.

**Figure S4B** shows the links with p.adj < 0.001 between traits with an onset within the measured range; **Table S2C** gives those with p.adj < 0.05. Within-animal predictive links in SLAM mice (**Figure 3J**) and rhesus monkeys (**Figure S8P**) were tested in the same way among the traits with a terminal change in all animals (7 in SLAM mice that died and the 25 measurements of rhesus monkeys, from 10 years of age), for pairs from different physiological groups and different assays (in SLAM mice, lean mass, fat mass and the fat-to-lean ratio come from one scan; in rhesus monkeys, the blood count and the chemistry panel count as two assays, as the blood count and flow cytometry in DRiDO). Because tests were irregular, values were averaged by month (SLAM) or year (rhesus) of age and expressed as the deviation from the mean of the same strain and sex (SLAM) or the same sex and center (rhesus) in the same age band (3 months or 2 years), in SD units of that band. For each value of A, the first value of B 3–6 months (SLAM) or 2–5 years (rhesus) later was regressed on the latest value of B from the bin before A to the bin of A, the value of A, strain and sex (SLAM) or sex and center (rhesus), natural splines (3 df) of the time before death at the later B value and of age at A, and the time between A and the later B value; pairs with fewer than 100 animals were left out. Standard errors were clustered by cage (SLAM) or monkey, and p values were Benjamini–Hochberg adjusted across the pairs tested in each cohort (28 in SLAM mice and 281 in rhesus monkeys; **Tables S3B and S4B**). The rhesus blood count and chemistry panel come from the same blood draw, whereas the DRiDO blood count and flow cytometry were done a median of 6 months apart; the rhesus screen was therefore repeated with the earlier value of B taken from the 2 years before the year of A, never from the draw of A.

### Links and modules of physiological traits and plasma features

Within-mouse predictive links between plasma features (**Figure S4C**; **Table S2C**) were tested in the same way among the 653 plasma features with an onset within the measured range, for every ordered pair from different assays (proteomics, metabolomics and lipidomics). Values were standardized within sample, diet and weekday of collection, and the value of B at the next sample was regressed on its value at the earlier sample (5.5 or 16.6 months), the value of A at that sample, diet, a term for the pair of samples and a natural spline (3 df) of months before death at the later sample; pairs with fewer than 150 observations were left out (260,988 pairs tested).

Standard errors were clustered by housing box, and p values were Benjamini–Hochberg adjusted across the pairs. For the joint analysis (**Figure 2N**; **Table S2C**), links between traits and plasma features were tested in both directions as for traits, with each plasma sample taken as a test (59,272 trait → plasma and 59,138 plasma → trait pairs), together with the trait → trait pairs from different assays (5,517) and the plasma → plasma pairs (260,988), with one Benjamini–Hochberg adjustment across all 384,915 ordered pairs.

For the modules (**Figures 2N and 2O**), each physiological test was assigned to the nearest plasma sample (within 7 months; when two tests of a trait fell near one sample, the nearer was kept). Values were standardized within trait, sample and diet (plasma, within sample, diet and weekday of collection), the average terminal change was removed as the residual of a natural spline (3 df) of months before death within trait and sample, and Pearson correlations between the 92 traits and 653 plasma features with an onset within the measured range were computed over mouse-samples (2,452 mouse-samples; 267,435 pairs with at least 300 mouse-samples). Pairs with |r| ≥ 0.2 and p.adj < 0.001 (Benjamini–Hochberg across all pairs) formed a graph weighted by |r|, and modules were its communities, found by Louvain clustering^63^ of 200 runs and a consensus of the runs^64^, in which pairs placed together in at least half of the runs were clustered again until all runs agreed. For the network (**Figure 2O**), each module was laid out separately with the Fruchterman–Reingold algorithm^65^ on |r|, and the modules were placed by hand. Within each diet (**Figures S4D and S4E**), correlations were recomputed in the mouse-samples of that diet and the modules rebuilt with the same rule (consensus of 50 runs), and each link with p.adj < 0.001 was refitted with a diet-specific slope of A, with a Wald test of the four diet × A terms and Benjamini–Hochberg adjustment across the links. Module scores (**Figures S5U and S5V**; **Table S2E**) were the means of the values of the members measured in a mouse and sample (at least half of them). Values were standardized within trait and diet over all ages (plasma, within diet and weekday of collection), each member was signed by its loading on the first principal component of the correlations between the module’s members, and the score was oriented to rise with age. They were correlated with age and with months before death over all mouse-samples, and with shorter lifespan, scored from 1 for the longest-lived to 4 for the shortest-lived quartile, at the same age (3-month bins) and at the same time before death (bins of **Figure 2**), with both variables centered within bins; p values came from the slopes, with standard errors clustered by mouse, and were Benjamini–Hochberg adjusted across the 36 tests. Each score was also modeled on diet and natural splines (3 df) of age and of months before death over all mouse-samples; the variance explained by age only, or by months before death only, was the increase in R² when it was added to the model with diet and the other, tested by a Wald test of its three spline terms with standard errors clustered by mouse and Benjamini–Hochberg adjusted across the 18 tests (**Table S2E**).

### Onset of terminal decline in individual mice

Mice with at least 12 body weights from 9 months of age to death (10-day series) were analyzed in five steps.

1. *Smoothing.* Log weights were filtered with a running median of five weights, which removes single outlying values, and smoothed with a Gaussian kernel (SD 1 month). At the ends of a series, the kernel used only the available weights and the running median used shorter spans, so a fall in the last weeks of life is attenuated: the shortest decline found was 1.2 months, and 45 of 211 mice without an onset that died after 16 months had a last weight at least 10% below their peak; counted as onsets, they did not change the effects of the diets.
2. *Start of the search.* The search began at 15 months of age in all diets, when the weight response to the diets had ended; under 40% CR, the lowest weight after the start of the diet came at a median of 15.1 months (IQR 14.5–15.8) in mice whose weight fell by at least 3%.
3. *Terminal trough.* The trough was the latest point within the last 12 months of life that was within 3% of the lowest weight reached after the highest point of that window. If the fall into it was smaller than 5%, the lowest point of the window was used instead, which handles partial recovery shortly before death.
4. *Reset.* A fall of at least 5% from a local high followed by a regain of at least 10% was treated as a reversed decline: the search restarted at its low point, and the final decline had to go below that low, otherwise the mouse had no onset.
5. *Onset.* The onset was the last age before the trough at which weight was within 3% of its highest value in the search window, or within 60% of the fall from it to the trough if that was smaller. If weight later returned above that level, the search restarted after the return. An onset required a fall of at least 5% from the highest weight to the trough.

Formally, with *s_i_*(*a*) the smoothed log weight of mouse *i*, *a_T_* the age at its final trough and *S_i_* its highest value between the start of the search (after any restart) and *a_T_*, the onset is

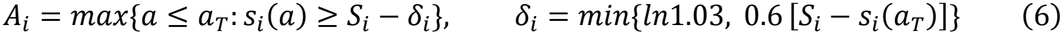

provided that *S_i_* − *s_i_*(*a_T_*) ≥ *ln*(1/0.95), a fall of at least 5%; ln 1.03 corresponds to a weight within a factor of 1.03 of the peak. If weight later returns above *S_i_* − *δ_i_* before death, the search restarts after the return, so that at the final onset *s_i_*(*a*) ≤ *S_i_* − *δ_i_* for all *a* > *A_i_*. This is a change-point definition applied to each animal^66^. Mice whose highest weight was at the start of the search and whose onset came within 2 months of it were still declining when the search started and were left out of onset analyses.

The onset rule was developed in five rounds of visual review of 150 trajectories (the 10 mice first examined with 20 drawn at random, 4 per diet; three sets of 30 drawn at random, 6 per diet; and 30 drawn at random from 40% CR), in which two reviewers either accepted the onset shown (97 mice) or marked the age at which weight began its final decline, or no onset, and their readings were averaged. After each round, the onset rule was revised and checked against all readings; it was then locked, and two mice with unresolved disagreement were excluded. After the onset rule was locked, 50 mice that had not been reviewed were drawn at random, 10 per diet, and plotted without the diet, the mouse ID or the onset. Two reviewers (A.M. and A.T.) called each mouse onset, no onset or declining from the start, and gave the age at onset; their onset ages were averaged and compared with the onset rule.

Mean ages at onset and at death and the time between them were compared between diets by linear models with standard errors clustered by box (overall effect of diet by a Wald test with 4 degrees of freedom), and the frequency of an onset by a χ² test, followed by Fisher’s exact tests of the ten pairs with Benjamini–Hochberg adjustment. Pairwise differences between diets were tested from the same models (ages at onset and at death on the original scale, time from onset to death on the log scale), with Benjamini–Hochberg adjustment across the ten pairs, and checked with Wilcoxon rank-sum tests. The share of life spent in decline, decline duration divided by lifespan, was compared in the same way on the log scale. The share of living mice past their onset at 18, 24 and 30 months was calculated among mice alive at that age with an onset, no onset or still declining when the search started. Lifespans of mice with and without an onset were compared within each diet by Wilcoxon rank-sum tests, with Benjamini–Hochberg adjustment across the five diets. Lifespan, onset, and decline duration were correlated with Spearman’s ρ among mice with an onset within each diet. p values were Benjamini–Hochberg adjusted across diets and pairs of measures, and correlations were averaged across diets after Fisher transformation, weighted by the number of mice minus three. The comparison was repeated without onsets within 1 month before, during or 1 month after a mouse’s own intensive phenotyping period, defined as the time from its first to its last assay of the yearly battery (wheel running, voiding, rotarod, DXA, echocardiography, acoustic startle and complete blood count). It was also repeated in mice found dead only, leaving out mice that were euthanized or missing.

Onset rates around these periods were compared with a Poisson model of 10-day intervals from 15 months to onset or death, in mice with an onset or no onset, with age (natural spline, 5 degrees of freedom) and diet as covariates and standard errors clustered by box, with Wald z tests of each period against other times and Benjamini–Hochberg adjustment across the three periods; each onset was assigned to the period that contained its exact age. In a full-cohort analysis, mice that died without an onset were included with an age at onset equal to their lifespan and a decline duration of zero, and the same linear models were fitted to all 828 mice with an onset or no onset. Among mice with an onset, weight lost after the onset was the difference between the smoothed weight at the onset and the last smoothed weight before death, in grams and as a percentage of the weight at the onset, and its rate was this percentage divided by decline duration (compared on the log scale); weight change before the onset was the slope of smoothed log weight on age from the start of the search to the onset, in mice with at least 3 months between them. These outcomes were compared between diets by linear models with standard errors clustered by box. To relate the weight lost after the onset and the final weight to lifespan (**Tables S5D3, S5E7** and **S5F2**), we took, in animals with an onset, the weight nearest the onset and the last weight before death, if it was within 1.5 months (mice) or 0.5 year (monkeys) of death, from the weights of the body-weight models (monthly in DO mice, every 2 weeks in SLAM mice and 3-month means in monkeys). Here, weight lost after the onset was the fall from the first to the second, as a percentage of the first, and the last weight was also expressed relative to the matched level, the fitted non-terminal level of the same model at that age. Both were regressed on lifespan, with diet (DO mice), strain and sex (SLAM mice), or sex and center (rhesus monkeys) as covariates.

### Stability before the onset

For DO mice with an onset at 21 months of age or later, body weight was compared in two windows, ending 6 months before the onset and at the onset. In each window, the log weights recorded up to its end were detrended with a Gaussian kernel (SD 1 month), and we took the SD of the deviations in the last 3 months and their lag-1 autocorrelation (pairs of weights 10 days apart); restoring strength was minus the slope of the 30-day change in weight on its deviation from a linear trend in a 6-month window. Controls of each mouse were all mice of the same diet whose own onset or death came more than 6 months after the window, measured over the same ages; mice with fewer than five controls were left out. The change between the two windows in each mouse minus the mean change in its controls (difference in differences) was tested by a Wald z test with standard errors clustered by housing box, with Benjamini–Hochberg adjustment across all comparisons of each analysis, and again separately for controls with a later onset and controls without an onset. Around each yearly phenotyping period (first to last assay of the battery), the loss was the fall from the mean weight in the month before the first assay to the lowest weight up to 1 month after the last assay, and the deficit was how far the mean weight 1–2 months after the last assay stayed below the weight before. Mice that had not reached their onset 2 months after the period entered Cox models for the onset (death without an onset censored) and for death from that landmark, with the deficit alone, the loss alone, or both together with the weight before the period, each standardized within diet and period, strata by diet and period and standard errors clustered by box; p values were adjusted by the Benjamini–Hochberg method across the ten model terms.

### Traits around the individual onset

In mice with an onset, from the 10-month test (age 9 months or older) to death, we fitted a piecewise linear mixed model of frailty index, body temperature, fat mass and lean mass, with an expected trajectory for each diet (diet × natural spline of age with 3 degrees of freedom), two changes of slope for each mouse, 6 months before its onset and at its onset, and a random intercept and age slope per mouse (random intercept only for fat and lean mass, measured fewer than three times per mouse on average). Changes of slope were tested by Wald z tests, with Benjamini–Hochberg adjustment across the four traits for each change (**Table S7F3**). Every trait measured at a test at 21 months of age or later (195 traits; values as released in AllData_20230731.csv) was compared between mice past their onset at that test and mice of the same diet still stable 6 months after it, by its change from the previous test of the same assay (about 10–11 → 22–23 months for blood counts, DXA, echocardiography, wheel running, voiding, rotarod, acoustic startle, grip strength and the frailty index, its items and body temperature; about 14–17 → 26–29 months for metabolic cages, flow cytometry and glucose), with linear models of the change (in SD of the earlier value) on group, diet and the earlier value, with standard errors clustered by box. Plasma features were compared in the same way from the 16.6- to the 28.5-month sample, with diet × weekday of collection added, in features with at least 15 mice in each group (1,348 features), and p values were Benjamini–Hochberg adjusted across all 1,543 traits and features (**Figure 8A**; **Table S7A**). The scores of the nine modules (**Figure 2N**; **Table S2E**), signed so that they followed the average terminal change of their members, were compared in the same way between the 16.6- and 28.5-month samples, with Benjamini–Hochberg adjustment across the nine. Traits, plasma features and module scores were also compared between mice by their value at the later and at the earlier test (in SD of the earlier value), with linear models on group and diet (plasma, also diet × weekday of collection; **Figure 8B**; **Table S7A**). At each frailty test from 10 months of age, mice with a frailty index above the 90th percentile of all mice of the same diet at that test were counted as frail relative to their peers, and the odds of being frail past the onset and in the last 6 months before it, against the stable phase (more than 6 months before the onset, or before death in mice without an onset), were estimated by logistic regression with diet and a natural spline of age (3 degrees of freedom), with standard errors clustered by mouse (**Figure 8C**; **Table S7B1**). The risk of death past the onset was estimated in mice alive at 15 months with a time-varying Cox model on the age scale, in which each mouse was stable until its onset and past the onset from then until death (from 15 months in mice still declining when the search started), stratified by diet, with standard errors clustered by box, overall and by time since the onset (**Figure 8D**; **Table S7B2**). To compare the changes after the onset between diets, the change of slope at the onset of each of the four traits was allowed to differ by diet (estimates by restricted maximum likelihood), with fat and lean mass on the log scale so that their changes were relative (% per 6 months) and did not depend on body size, and tested against one change for all diets by a likelihood-ratio test with 4 degrees of freedom (maximum likelihood), with Benjamini–Hochberg adjustment across the four traits (**Table S7F4**).

### Multistate model

To use all mice, including those that died without an onset, we followed mice alive at 15 months (the start of the search) through three states: stable, terminal decline, and dead. Mice with an onset moved from stable to terminal decline at the onset and to dead at death; mice without an onset moved from stable to dead, and mice still declining at 15 months entered in terminal decline. State occupancy by age was estimated in each diet with the Aalen–Johansen estimator^67^. Because all mice died, the mean time spent in each state from 15 months equals the area under its occupancy curve. Differences from AL are given with 95% CIs from 400 bootstrap resamples of housing boxes within diet and, to include the uncertainty of the onset rule, from 400 resamples that each also used one of the 100 random versions of the onset rule. The differences were tested with linear models of the time each mouse spent in each state on diet, with standard errors clustered by box and Benjamini–Hochberg adjustment across the eight tests (**Figure 8F**; **Table S7C**).

### Robustness of the onset

Each parameter of the onset rule was changed one at a time: window around the peak 2% and 5% (3% used); minimum fall 3%, 8% and 10% (5%); fall and regain defining a reversed decline 3% and 8% (5%), and 5% and 15% (10%); low bar after a reset removed; trough window 6, 9 and 18 months (12 months); start of the search 12 and 18 months (15 months); kernel SD 0.5 and 2 months (1 month); running median of 3 and 9 weights (5); fraction of a small fall 40% and 80% (60%); and a later start in mice whose initial fall after randomization lasted longer, defined as a fall of at least 3% that ended before 18 months and was followed by 3 months without a further fall of more than 3% (not used). All parameters were also drawn together at random from these values 100 times. For each version, the call and the onset were compared with those of the onset rule used, and diets were compared as described above. To test whether the onset merely follows lifespan, the mean onset of each diet, and of each SLAM strain and sex, was compared with the onset expected if all groups declined for the same time, the group’s mean lifespan minus the mean decline duration of all animals with an onset in the study (9.1 months in DO and 6.9 months in SLAM mice). Because onset equals lifespan minus decline duration in each animal, the difference equals the pooled minus the group’s mean decline duration; it was tested from a linear model of decline duration with standard errors clustered by box or cage, with Benjamini–Hochberg adjustment within each study. Within each group, onset was also regressed on lifespan, with standard errors clustered by box or cage. When the 33 mice still declining at the start of the search were kept in the analysis, with the onsets the rule found for them, all DR diets still delayed the onset (by 1.6–3.1 months), the decline was 48% and 65% longer under 20% and 40% CR, and IF did not change it.

### Death-blind reading of the onset

To read the onset as it happens, each animal’s weights were used only up to each weighing. A trailing median of the last five (DRiDO) or three (SLAM and monkeys) log weights was smoothed with a one-sided Gaussian kernel (SD 0.5 month in mice and 0.125 *s* years in monkeys, with *s* = 1 for rhesus monkeys and the scaling described below for marmosets and vervets). Monitoring started where the retrospective search starts, at 15 months in mice and at 12.5 *s* years in monkeys, in animals with at least 12 weights. At each weighing we recorded the depth of smoothed weight below its running peak; after a fall of more than 5% below the peak, the peak was reset to the current weight when weight regained 10% from its low, as in the retrospective onset rule. The probability of being past the onset was estimated by logistic regression (standardized features; scikit-learn default L2 penalty) of the state given by the retrospective onset rule (after or before the onset) on log(1 + depth), age, their product and age squared, fitted separately in DO mice on AL or IF, DO mice on CR, SLAM mice, rhesus monkeys, marmosets and vervets, at landmark ages (monthly after 15 months in mice and quarterly from 12.5 *s* years in monkeys) in animals that died with an onset or without one and were weighed within the previous month (0.5 years in monkeys). The area under the receiver operating characteristic curve, calibration, and sensitivity and specificity at a probability of 0.5 were computed from fivefold cross-validated probabilities, with folds by animal and 95% CI from 300 bootstrap resamples of animals. The death-blind call was smoothed weight more than 5% below the running peak, ending when weight returned to within 3% of the peak or regained 10% from its low; its estimated onset was the last weighing within 3% of the peak. Time-varying Cox models on the age scale, in all animals including censored ones, related the call, weight relative to animals of the same group weighed at the same age and, in DO mice, the fat-to-lean ratio at the last DXA scan to death, with strata by diet (DRiDO), strain and sex (SLAM), center and sex (rhesus monkeys) or sex (marmosets and vervets), standard errors clustered by housing box (DRiDO) or cage (SLAM) and robust standard errors in monkeys; animals not weighed within 1 month (0.5 years in monkeys) before death or censoring were censored at that point, and p values were adjusted by the Benjamini–Hochberg method across all model terms.

### Start of death-blind monitoring

The death-blind call was rerun with monitoring from start ages on a grid of 12–26 months in mice and 10–22 years in monkeys (multiplied by *s* for marmosets and vervets), in steps of 0.25 months or years, with the same smoothed weights. Each start was scored against retrospective onsets found with an early search (from 12 months in mice and 10 *s* years in monkeys), at landmark ages from that early start, with landmarks before the start counted as no call, so that the start of the retrospective search did not decide the result. For each group (DO mice by diet, SLAM mice by strain and sex, rhesus monkeys and marmosets by sex, and vervets of both sexes together, as few male vervets had an onset), we computed the share of retrospective onsets before the start and the sensitivity and specificity of the call for the retrospective state; the best start was the start with the highest Youden J (sensitivity + specificity − 1).

### Interim analysis

To mimic a DRiDO study stopped at age *T* (20–36 months in steps of 2 months, and the end of the study; 878 mice), each mouse that died by *T* was given its retrospective onset (censored at death without an onset; natural deaths without a usable retrospective call were left out), and each mouse alive at *T* was given the estimated onset of the death-blind call if its smoothed weight at *T* was more than 5% below the running peak, or was censored at *T*; the search started at 15 months. Each DR diet was compared with AL with Cox models of the onset and of death censored at *T*, with standard errors clustered by housing box; p values were adjusted by Benjamini–Hochberg over the four diets and ten stop ages within each endpoint.

### Dietary restriction with the death-blind call

Each DO mouse that died with smoothed weight more than 5% below the running peak at its last weighing was given the estimated onset of that call, with the search from 15 months; as for the retrospective onset rule, onsets within 2 months of the first monitored weighing were left out, and mice that died without the call had no onset. Onset and decline duration were compared between diets as for the retrospective onset rule (linear models with standard errors clustered by housing box, decline duration on the log scale, all 10 pairs of diets, Benjamini–Hochberg adjustment).

### Predictors of onset and death

Predictors were tested by landmark analysis^68^ at 17 months, after the mid-life phenotyping, in mice alive and without onset at that age; mice still declining when the search started or excluded after review were left out. We tested all 656 physiological parameters measured before 17 months: every released trait from tests completed before 17 months (293 traits, including body weight and its changes, the frailty index and body temperature, fat mass and the fat-to-lean ratio from DXA, and the CAST allele at the chromosome 18 lifespan locus), the single frailty items at the frailty tests before 17 months (42) and the 107 gut microbiome features at the three stool samplings before the landmark (321), keeping one of each pair correlated at |r| > 0.995. All traits were used as measured values, except the metabolic-cage ranges (the weekly ranges of RQ, VCO₂, VO₂, energy expenditure and water vapor output and the weight change during the cage run, at 3 and 14 months), which were released only as rank-normal values (the VO₂ ranges were dropped as near-duplicates of the energy-expenditure ranges). We also tested the 2,878 plasma features measured at 5.5 and 16.6 months, with values adjusted for diet × weekday of collection at each sample, and the change between consecutive tests before the landmark of 107 traits (frailty items left out) and of 1,438 plasma features (from 5.5 to 16.6 months), 5,079 predictors in all. The metabolic traits, which scale with body size (energy expenditure, VCO₂, water vapor and food and water intake in the metabolic cages and fasting and non-fasting glucose, as levels, ranges and changes; 60 predictors), were adjusted for log body weight at the same test. Changes were also tested with the value at the later test in the same model (**Figures S12B and S12C**).

Onset and death were analyzed with Cox models of time from the landmark stratified by diet, with standard errors clustered by box; in the onset model, mice that died without a detected onset were censored at death, so the model estimates the cause-specific hazard of onset. The time from onset to death was analyzed with a linear model of its logarithm with diet among mice with onset after the landmark (**Figures S12D and S12E**). For a predictor *x* standardized to unit variance and *k* ∈ {onset, death}, the models were

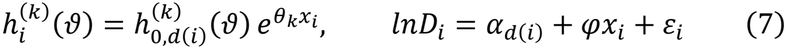

where ϑ is time from the landmark. We report HR*_k_* = exp(θ*_k_*) per SD increase and the change in decline duration as 100[exp(φ) − 1]%. p values were adjusted by the Benjamini–Hochberg method within each outcome across all 5,079 predictors at once (**Table S6A**).

### SLAM mice and rhesus monkeys

SLAM data (cohorts 1–13, recorded up to November 2019) and Wisconsin monkey data were obtained from the deposit of Palliyaguru et al.^17^ (https://doi.org/10.5281/zenodo.5167639).

SLAM mice were counted as dead if found dead, culled, or euthanized at the request of the veterinarian or investigator; the reason for euthanasia was not recorded. Mice sent to pathology (n = 56), removed at the end of the study, used in experiments, missing, dead during procedures or cage floods, euthanized without a recorded requester, or with other or unknown causes were censored. The terminal-change model was fitted to mice that died, from 6 months of age, separately in each strain and sex and in all groups together with strain-and-sex-specific age curves and lifespan terms, with random effects for mouse and cage and τ on a grid from 0.25 to 24 months (6 to 8.5 months for the pooled body-weight model). Units were g for body weight (every 2 weeks) and NMR fat and lean mass, mg/dl for glucose after a 6-hour fast, mmol/l for lactate, °C for body temperature, g for NMR fluid mass and g per day for food intake, which was measured per cage and assigned to each mouse of the cage. The onset rule was applied unchanged, except that the running median covered 3 weights (6 weeks) instead of 5 (50 days), to match the 2-week weighing interval. Differences between strains and sexes, in onset, decline duration and the lifespan of mice that died, were tested as for diets, with standard errors clustered by cage, and lifespans of mice with and without an onset were compared within each strain and sex as in DRiDO. The pooled terminal-change models were repeated with only mice found dead. Weight lost after the onset and its rate were calculated as in DRiDO and compared between strains and sexes on the log scale, with standard errors clustered by cage. To test the order of changes within mice, the onset rule was applied to body temperature, which was measured at the same visits as body weight, with its thresholds scaled by the measurement noise of temperature relative to that of log weight (robust SD of detrended values, 0.63 °C against 2.1%): a band of 0.9 °C around the peak, a fall of at least 1.5 °C, and a reset after a fall of 1.5 °C and a regain of 2.9 °C, with the smoothing and search start used for weight. In mice that died with both a weight and a temperature onset and at least 12 values of each, the two onsets were compared by a sign test, counting differences of 1 month or less as ties. Lifespan, onset and decline duration were correlated as in DRiDO within each strain and sex, among mice that died with an onset.

Predictors were tested at a 17-month landmark in SLAM mice that died, as for DRiDO, with Cox models stratified by strain and sex, standard errors clustered by cage and traits standardized within strain and sex. Traits were body weight at 6, 9, 12 and 15 months and its change over the previous 3 months at 12 and 15 months; NMR fat, lean and fluid mass, fat-to-lean ratio and percentage fat, fasting glucose and lactate at 6, 12 and 15 months; and body temperature and food intake at 12 and 15 months. Each trait was taken from the measurement closest to the target age, within 1 month for body weight, temperature and food intake and within 1.5 months for the other traits. Because the onset can be determined only in mice that died, these analyses estimate effects among mice that died during follow-up. As a check, the death model was refitted in all mice alive at the landmark, censored at the end of follow-up: 15 of 31 traits predicted lifespan, 13 of them also among mice that died, and the log HRs correlated with those among mice that died (r = 0.81) and had the same sign for 27 of 31 traits. With 28 monkeys, a predictor analysis was not possible in the Wisconsin study.

For monkeys, we used Wisconsin AL animals with known dates of death whose death was classified as age-related (28 of 37), and scale weight and DXA fat and lean mass recorded at scans about every 6 months. The terminal-change model was fitted as for mice, with time in years, to body weight, fat and lean mass (kg) and the fat-to-lean ratio, with sex, a natural spline of age (3 df), a lifespan term, and a random intercept and terminal effect per monkey, using scans from 5 years of age, with τ chosen by profile likelihood on a grid from 0.25 to 15 years (steps of 0.25 year up to 5 years). Changes at death are also given as a percentage of the mean fitted age- and sex-matched level at the last scan. Weight in the last year of life was compared with weight 2–4 years before death by a paired t test.

Body weights and blood tests of rhesus monkeys were taken from the Primate Aging Database^19^, in which values are averages over 3-month intervals of age. Causes and circumstances of death are not recorded, so we used Indian-origin rhesus monkeys that died at 15 years of age or older, in the five centers with at least 20 such deaths (1,008 monkeys, 641 females); in the one center whose monkeys were fed a different diet, deaths matched control animals of the NIA study^5^ by date of death and sex (44 of 47 matches; none matched only a restricted animal). Each 3-month value was placed at the middle of its interval, or halfway between the start of the interval and death in the interval in which the monkey died; values after death and body weights more than 25% from the running median of five neighboring values of the same monkey (228 of 48,381) were removed. The terminal-change model was fitted to measurements from 10 years of age, with time in years, with center, sex, their interaction and a natural spline of age (4 df) per sex, a lifespan term, and a random intercept, age slope and terminal effect per monkey; the age slope was added because records span up to 30 years (median 10 years). τ was chosen by profile likelihood on a grid from 0.25 to 15 years, refined in steps of 0.05 years around the optimum. All measurements recorded in at least 50 of these monkeys with at least 2 values from 10 years of age were fitted in the same way (51 measurements, from the most recent export of the database), with Benjamini–Hochberg adjustment of the Wald test of the change at death across them; a measurement had a terminal change when p.adj < 0.05 and τ was below the upper end of the grid. Models were also fitted in each sex (for body weight and the measurements with a terminal change) and, for body weight, in each center. Changes at death are given as a percentage of the mean fitted age- and sex-matched level at the last measurement, and for display, values were taken relative to the fitted trajectory of each monkey, including its random intercept and age slope.

The onset rule was applied to quarterly weights from 10 years of age in monkeys with at least 12 weights and a weight within the last year of life, with the thresholds used in mice (3%, 5% and 10%) and the time parameters scaled to the data: a running median of three values, a Gaussian kernel with SD 3 months, the search from 12.5 years of age, the trough searched in the last 4 years of the record, and monkeys whose onset came within 6 months of the start of the search left out as still declining. Onset and decline duration were compared between sexes by linear models with center (decline duration on the log scale), with Benjamini–Hochberg adjustment across the two outcomes, and the frequency of an onset by logistic regression with center (a single test, separate from the timing of the decline); lifespans of monkeys with and without an onset were compared within each species by Wilcoxon rank-sum tests, with Benjamini– Hochberg adjustment across the three species. Predictors were tested at a landmark at 15 years in monkeys without an onset at that age, with Cox models stratified by center and sex and traits standardized within center and sex: body weight at 11, 13 and 15 years (closest value within 1 year), its change over the previous 2 years at 13 and 15 years, and the mean of every other measurement between 11 and 15 years, on the log scale for right-skewed measurements (all values positive and a skewness of the means above 1), with robust standard errors; measurements available in fewer than 50 monkeys were not tested, which left 43 traits. p values were adjusted by the Benjamini–Hochberg method across the 43 traits for each outcome. Lifespan, onset and decline duration were correlated as in mice within each center, among rhesus monkeys with an onset.

Common marmosets and vervets, the only other species with more than 100 deaths at old age with at least 12 weights and a weight shortly before death (192 of 278 and 136 of 184 deaths; next, 52 grey mouse lemurs, whose weight changes with season, and 47 red-ruffed lemurs), were analyzed in the same way for body weight, and vervets also for the blood measurements recorded in at least 50 of them (43 measurements in 61 vervets), with all ages and time parameters scaled by the ratio of the oldest recorded age at death of the species to that of rhesus monkeys (16.6 and 31.5 vs 42 years): deaths from 5.9 and 11.2 years, measurements from 4.0 and 7.5 years, the start of the onset search from 4.9 and 9.4 years, and the τ grid, smoothing, windows and the time allowed between the last weight and death in proportion. Marmosets came from two centers (272 and 6 deaths) and vervets from one, and 167 of the 184 vervets were female. Lifespan, onset and decline duration were correlated as in rhesus monkeys, within each species.

### Human cohorts

HRS^20^ is a panel of United States adults over 50, interviewed every 2 years. The HRS (Health and Retirement Study) is sponsored by the National Institute on Aging (grant number NIA U01AG009740) and is conducted by the University of Michigan; we used the RAND HRS Longitudinal File 2022, Version 1 (May 2025)^69,70^. Self-reported weight and BMI were taken from each interview and measured weight, waist circumference and grip strength from the in-home physical examination; deaths were taken from the study’s tracker file and the National Death Index. In the UK Biobank^21,22^, 502,166 participants recruited in 2006–2010 were measured at assessment centers at up to four visits (baseline, the 2012–13 repeat, the 2014 imaging visit and the 2019 repeat imaging visit), with deaths ascertained from national registries to 19 December 2022. Of 44,500 UK Biobank deaths we excluded 1,114 with an underlying cause in codes V01–Y98 of the International Classification of Diseases, tenth revision (external causes), leaving 43,386 decedents with 45,519 measurements, of whom 1,822 had two or more measured weights. UK Biobank measures were body weight, impedance fat mass and fat-free mass, the fat-to-lean ratio, BMI and grip strength (the better hand), together with self-reported weight change over the preceding year (field 2306), coded as reported loss. In the UK Biobank, implausible values were removed (weight outside 30–250 kg, fat mass outside 1–150 kg, fat-free mass outside 15–150 kg, grip strength outside 1–90 kg, BMI outside 12–75, and a fat-to-lean ratio above 5). Primary-care weight records were not available for either cohort.

For the population-level analysis in each cohort, every measurement was expressed as the difference from the expected level of participants with no recorded death, fitted separately in each sex with a spline of exact age and a term for interview wave or visit instance, so that the mean difference among survivors is zero by construction. Differences were averaged in 1-year bins of time before death. Timing was estimated with a model allowing a change in slope, *y* = *c* + *b*_1_*t* + *b*_2_ max(0, *t*_0_ − *t*), where *t* is years before death, fitted by grid search over *t*_0_ with 95% intervals from 300 bootstrap resamples; an onset is reported only where the 95% bootstrap interval of b2 excludes 0 (one interval per measure, not adjusted for the number of measures). In the UK Biobank, an exponential model, c + a·exp(−t/τ), was also fitted to the differences by nonlinear least squares, with τ bounded between 0.05 and 30 years and 95% intervals from 200 person-level bootstrap resamples. Decedents were grouped by age at death (quartiles; in HRS 41–72, 72–81 and 81–88 years, with the oldest quartile split into 88–100 and 100–114 years) and differences were averaged by age at measurement and by time before death.

For the individual-level analysis, a simplified form of the onset rule was applied to the unsmoothed weights of decedents with at least two weights: the onset was the last weight within 3% (measured weights of the UK Biobank) or 5% (self-reported weights of HRS, which are coarser) of the person’s peak before the final low, a terminal decline was a fall of at least 5% from the peak to the final low, and a fall of at least 5% followed by a regain of at least 10% restarted the search, after which the final low had to fall below the earlier low. Each decedent was matched to up to five living controls, drawn at random among those of the same sex and birth year who were weighed at the same interviews or visits and whose last measurement preceded the decedent’s date of death, which served as the control’s index date. Prevalences of a terminal decline and of a loss of at least 10% were compared by a Mantel–Haenszel odds ratio across matched sets, and by the time from the last weight to death or to the index date. Within-person rates of weight change were calculated between consecutive measurements more than 6 months apart and compared between decedents and controls by the time of the later of the two measurements relative to death or index date. Among decedents with an onset, lifespan, age at onset and decline duration were correlated with Spearman’s ρ, as in mice.

## QUANTIFICATION AND STATISTICAL ANALYSIS

### Statistical tests

All tests were two-sided. p values were adjusted by the Benjamini–Hochberg method within each set of tests that addressed the same question (pairs of groups, periods, traits or parameters), as given for each analysis, and p.adj < 0.05 was considered significant; single tests, such as one overall test per outcome, were not adjusted. The numbers of animals, the units of analysis and the measures of dispersion are given in the figure legends and in **Tables S1–S7**.

### Software

Lifespan, death-blind and interim analyses were done in Python 3.13.18 with numpy 2.5.3, scipy 1.18.1, pandas 2.3.3, statsmodels 0.15.0, lifelines 0.30.3, scikit-learn 1.9.1^71^, patsy 1.0.3 and matplotlib 3.11.2. Human-cohort analyses were done in Python (with pandas 3.0.5 and matplotlib 3.11.2 for the UK Biobank, and matplotlib 3.10.8 for HRS). All other analyses were done in R 4.3.3 with survival 3.5-8, lme4 1.1-35.1, sandwich 3.1-0^72^, ggplot2 3.4.4, patchwork 1.2.0, ggrepel 0.9.5, ggforce 0.4.1, igraph 1.6.0^73^, cluster 2.1.6 and diptest 0.77-0.

---

**Figure S1.**
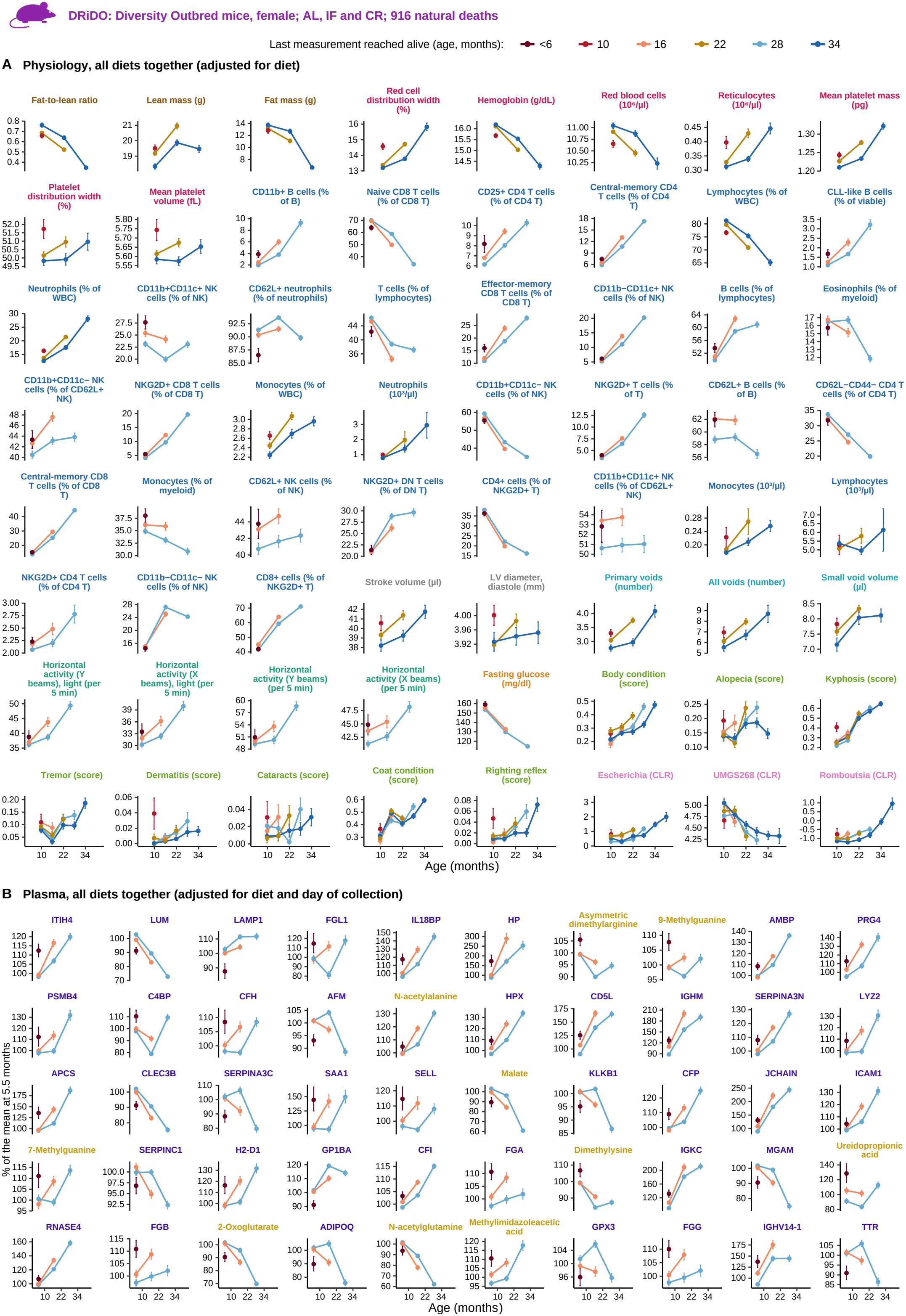
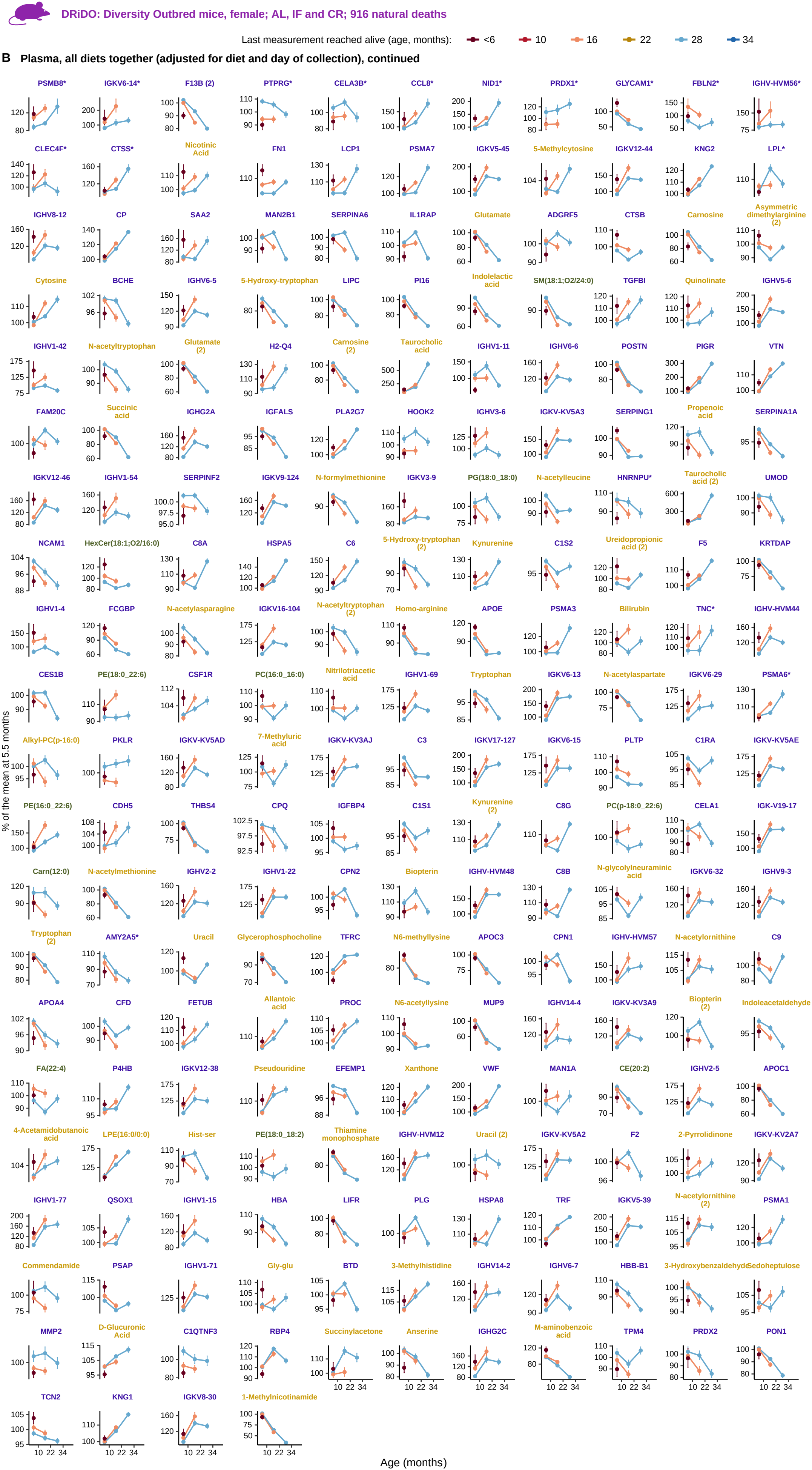
Every other parameter and plasma feature in which longer-lived mice reach the same state later. (A) Each DRiDO parameter measured three or more times that differed between mice that died before the next measurement and mice of the same diet alive at the next measurement (p.adj < 0.05), other than those of Figure 1 (64 of 77; body weight, frailty index and body temperature, Figures 1B–1D; 10 others, Figure 1E). Values by age, all diets together, adjusted for diet as in Figure 1E, in mice grouped by the last measurement reached alive (key; colors as in Figure 1); points, means (± SEM) of mice that reached a measurement alive and died before the next one, joined by lines; groups with at least 5 mice. Lines start at 10 months for the frailty items and the gut microbiome, and at the measurement before the diets began for immune cells (5 months), metabolic cages (3 months) and fasting glucose (about 5.5 months), which were measured only twice afterwards (<6 in the key, mice whose last measurement came before the diets). Mice were included as in Figure 1C (gaps allowed for the gut microbiome). Units of each parameter (values released as ln or logit back-transformed; CLR, centered log-ratio); title colors, physiological groups as in Figure 2; panels ordered by group. (B) The 50 plasma features with the next largest differences after those of Figure 1F (0.28–0.39 SD; p.adj < 0.01; 40 proteins and 10 metabolites), among the features measured in at least half of the samples, one of each near-duplicate (a metabolite measured in both ionization modes, the larger difference), shown as in Figure 1F; title colors, proteins and metabolites as in Figure 2M; proteins named by their gene symbols. The other 224 of the 284 features with a difference (201 proteins, 72 metabolites and 11 lipids) are shown on the second page (B, continued), ordered by the size of the difference: the remaining well-measured features, the second of each near-duplicate (marked (2)) and the 17 features measured in fewer than half of the samples (marked *). n = 486–905 mice per feature on the first page and 90–905 on the second. p.adj, as in Figure 1 (plasma, at the 5.5- and 16.6-month samples; Benjamini–Hochberg within the 167 traits, 22 frailty items, 107 gut microbiome features, 637 proteins, 523 metabolites and 352 lipids). The difference did not depend on diet in most parameters (diet × death interaction); among the 77 parameters with a difference, it did in lean mass, the frailty index, cataracts and tremor (p.adj < 0.05, Benjamini–Hochberg within each family). Differences, their size in the units of each parameter and the number of mice are given in Table S1C.

**Figure S2.**
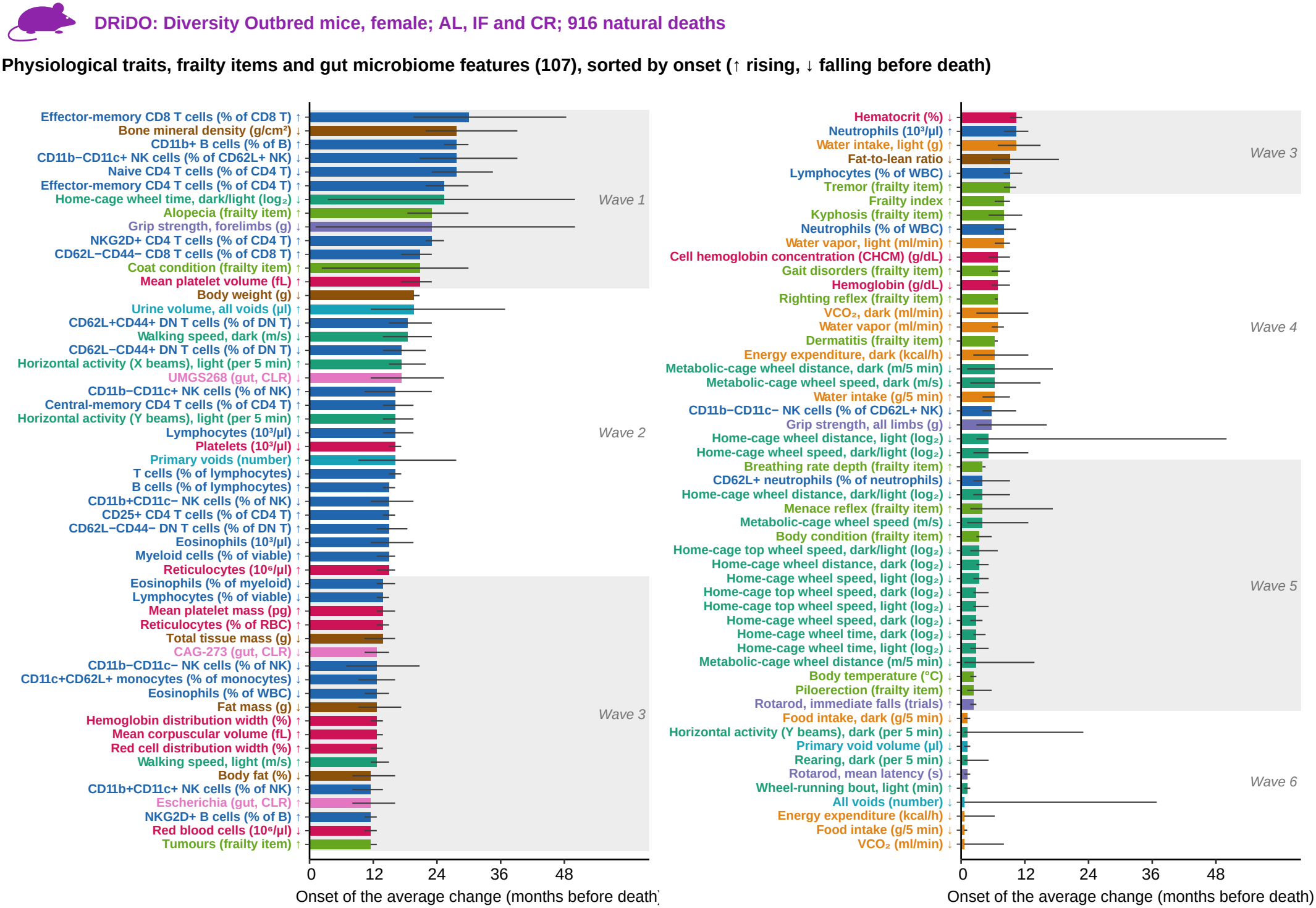
Onsets of the average terminal change of every physiological parameter with an onset within the measured range. Onset of the average change before death (t10, months; bars) with its 95% CI (profile likelihood of τ; lines, cut at 50 months) of the 92 traits, 12 single frailty items and 3 gut microbiome features with an onset within 36 months before death, all diets together, sorted by onset (earliest at the top of the left column), with the direction of the change; colors, physiological groups as in Figure 2; shading, the waves of Figure 2M (the frailty items joined the nearest wave). Body weight, from the monthly weights (onset 19.6 months; Figure 2B and Table S2A). Units are given with each name (frailty items, scores 0, 0.5 or 1; gut microbiome, CLR). n = 857–916 mice per trait, 914 (frailty items) and 891 (gut microbiome). The four traits with an onset beyond the measured range and the parameters without a terminal change are given in Table S2B.

**Figure S3.**
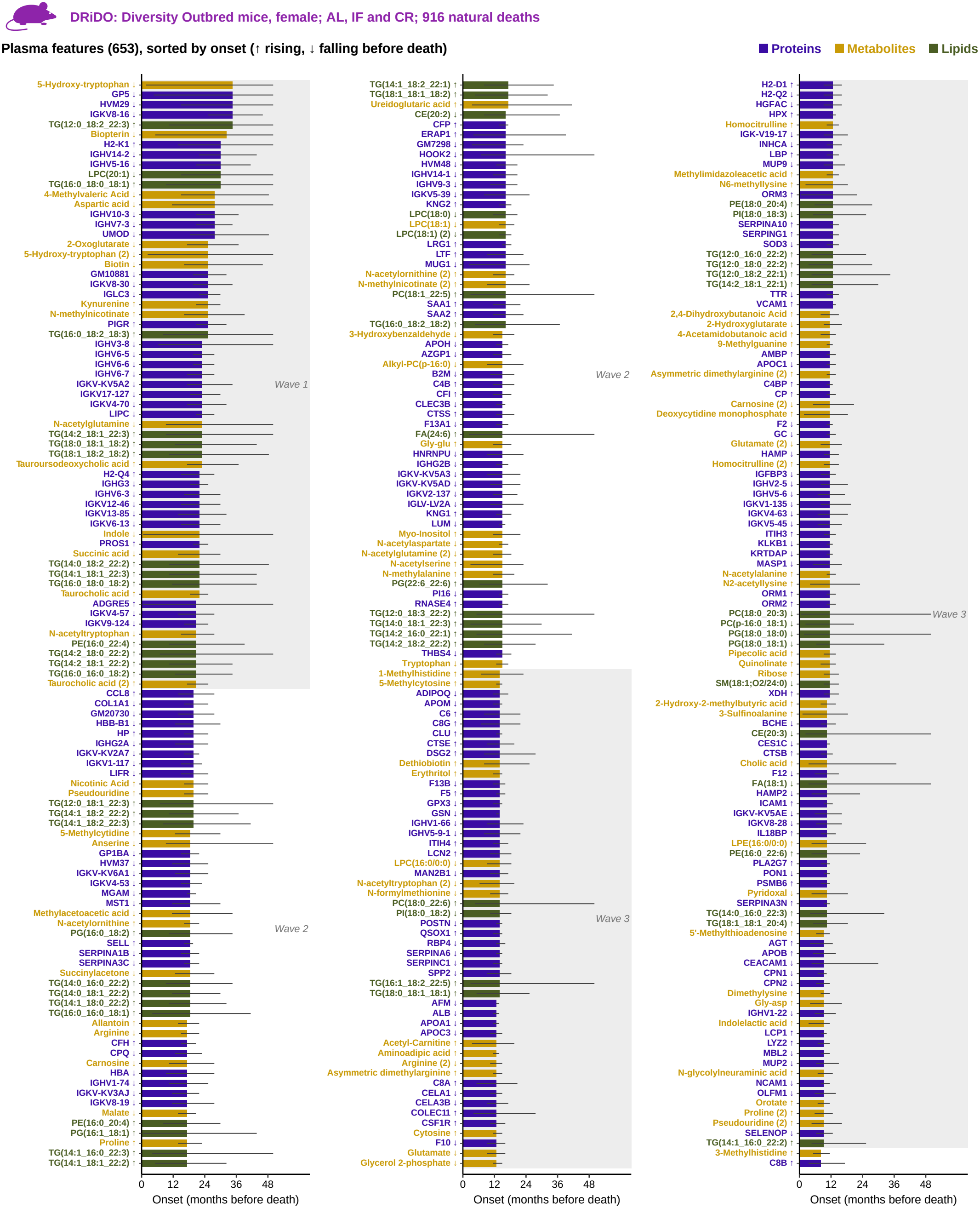
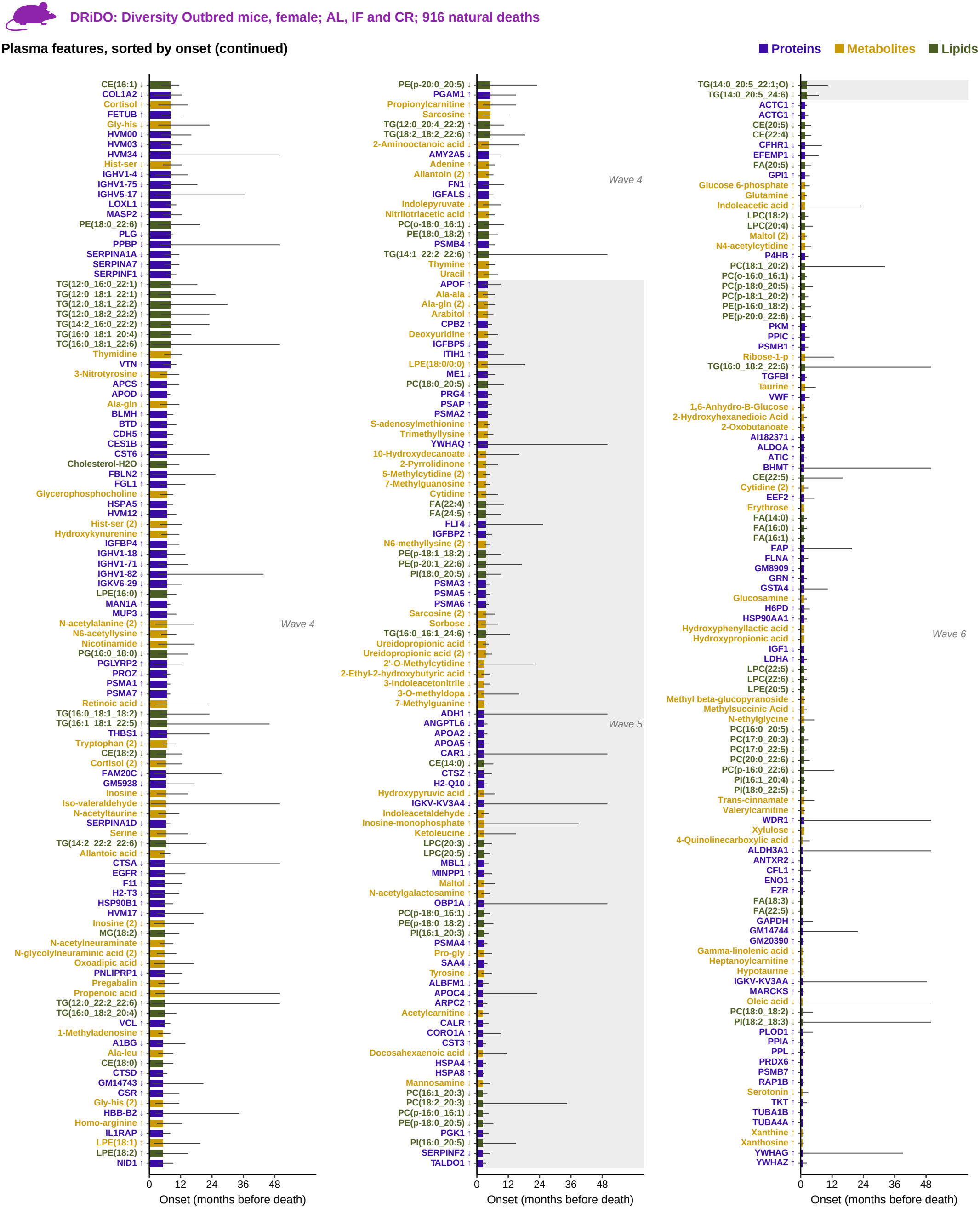
Onsets of the average terminal change of every plasma feature with an onset within the measured range. Onset of the average change before death (t10, months; bars) with its 95% CI (lines, cut at 50 months) of the 653 plasma features with an onset within 36 months before death (328 proteins, 188 metabolites and 137 lipids), all diets together, sorted by onset (earliest at the top of the left column of the first page; three columns per page), with the direction of the change; colors, proteins, metabolites and lipids; shading, the six waves of Figure 2M, labeled where a wave spans at least four rows. Proteins named by their gene symbols; a second feature with the same name (another platform or ionization mode) is marked (2). n = 90–916 mice per feature. The features without a terminal change are given in Table S2B.

**Figure S4.**
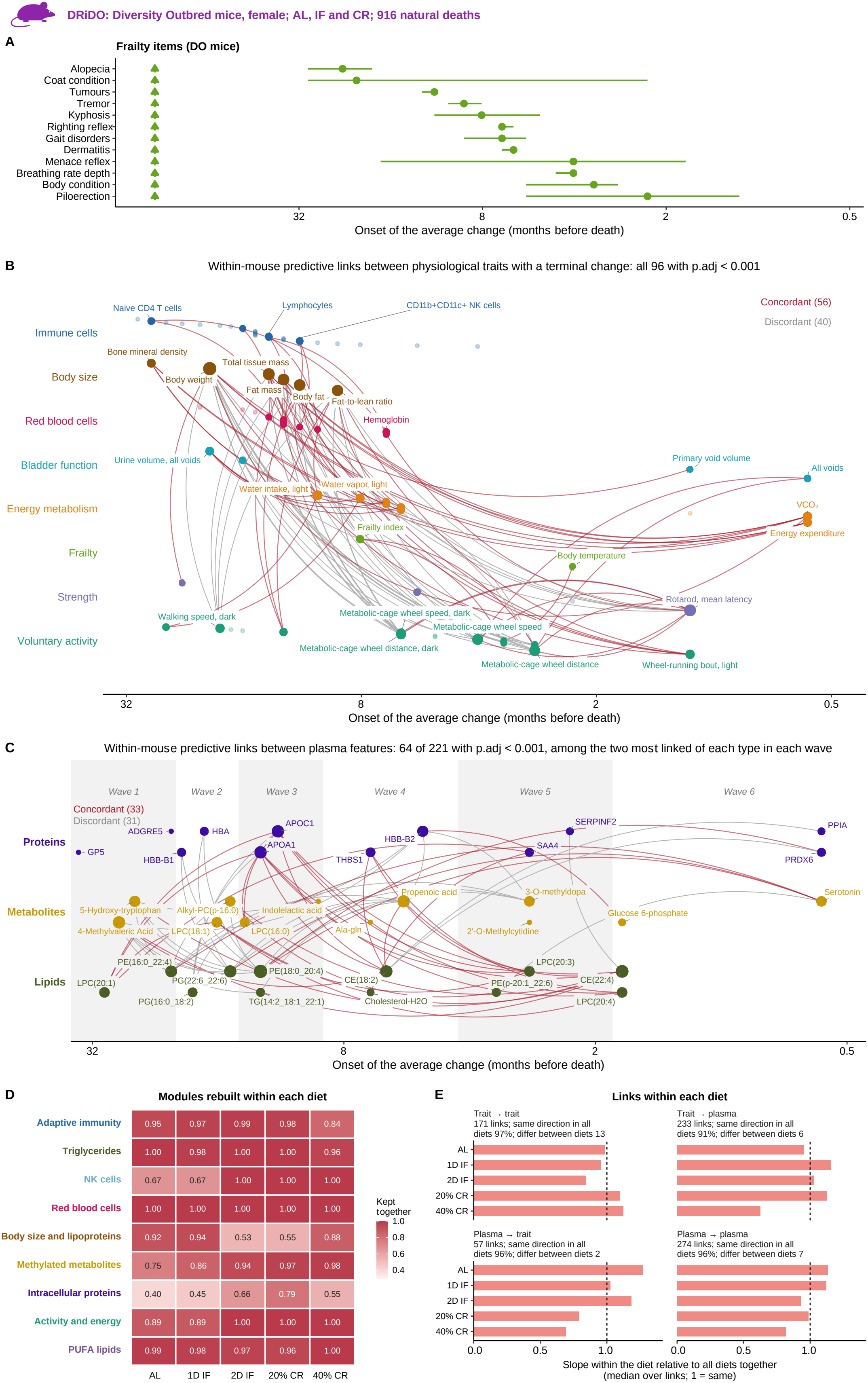
Frailty items, within-mouse predictive links, and the modules and links in each diet. (A) Onset of the average change before death (t10; 95% CI from the profile likelihood of τ) of the 12 of 22 single items of the frailty index with a terminal change (914 mice); arrows, direction of the change. (B) Within-mouse predictive links between physiological traits of different groups. Traits with an onset within the measured range are placed by the onset of their average change (x axis, log scale; body weight from the monthly weights, as in Figure 2) and group (y axis); point size, number of links; pale points, no link; named, the most linked trait of each group, the traits with at least 4 links, the other immune-cell traits with 2 links and the late traits (every linked trait with an onset of 2.5 months or less, and those with an onset of 4.5 months or less and at least 3 links). Arrows, links: the deviation of trait A at one test predicted the change of trait B over the next 3–15 months, beyond the previous value of B, diet and the time left before death, with p.adj < 0.001 (96 links among the 92 traits shown, of 105 among all 5,334 pairs of traits from different groups; Benjamini–Hochberg across the 5,334 pairs; 52 traits linked). Red, concordant (a deviation of A in the direction of its own terminal change predicted a change of B in the direction of the terminal change of B; 56 links); gray, discordant (40). The predicting trait changed first on average in 70 links, later in 24 and at the same time in 2 (sign test, p = 2.2 × 10⁻⁶). n = 620–882 mice per linked pair. All 299 links with p.adj < 0.05 are given in Table S2C. (C) Within-mouse predictive links between plasma features from different assays (proteomics, metabolomics and lipidomics), tested as in (B) among the 653 plasma features with an onset within the measured range: the deviation of feature A at one sample (5.5 or 16.6 months; standardized within sample, diet and weekday of collection) predicted the change of feature B to the next sample, beyond the previous value of B, diet, the interval and the time left before death (221 links with p.adj < 0.001, Benjamini–Hochberg across the 260,988 ordered pairs; 137 features linked; 145 concordant). Shown, in each wave of Figure 2M (shading), the two most linked proteins, metabolites and lipids (one of each name; fewer where fewer were linked), placed by the onset of their average change (x axis, log scale) and assay (y axis; lysophosphatidylcholines and alkyl-PC measured in the metabolomics assay are shown as metabolites), with the 64 links among them (red, concordant, 33; gray, discordant, 31); point size, number of links shown; proteins named by their gene symbols. Among all 221 links, the predicting feature changed first on average in 134, later in 83 and at the same time in 4 (sign test, p = 6.5 × 10⁻⁴). n = 110–811 mice per linked pair. All 1,799 links with p.adj < 0.05 are given in Table S2C. (D) Modules of Figure 2N rebuilt within each diet: share of the members of each pooled module that stayed together (in the largest module of the diet that holds them). Red blood cells and platelets, triglycerides, PUFA lipids, adaptive immunity, activity and energy and methylated metabolites stayed together in every diet (0.74 or more of their members); body size and lipoproteins split under 2D IF and 20% CR, NK cells under AL and 1D IF, and intracellular proteins under all diets except 20% CR. (E) Slope of the predicting feature within each diet relative to its slope in all diets together (1, the same; dashed line), median over the links with p.adj < 0.001 of each type (trait → trait, trait → plasma, plasma → trait and plasma → plasma), with the number of links, the share with the same direction in all five diets and the number that differed between diets (zA × diet Wald test, p.adj < 0.05, Benjamini–Hochberg). Of the 735 links, 694 (94%) kept their direction in all five diets and all in at least four; 28 (4%) differed between diets, mostly links of body fat and wheel-running traits.

**Figure S5.**
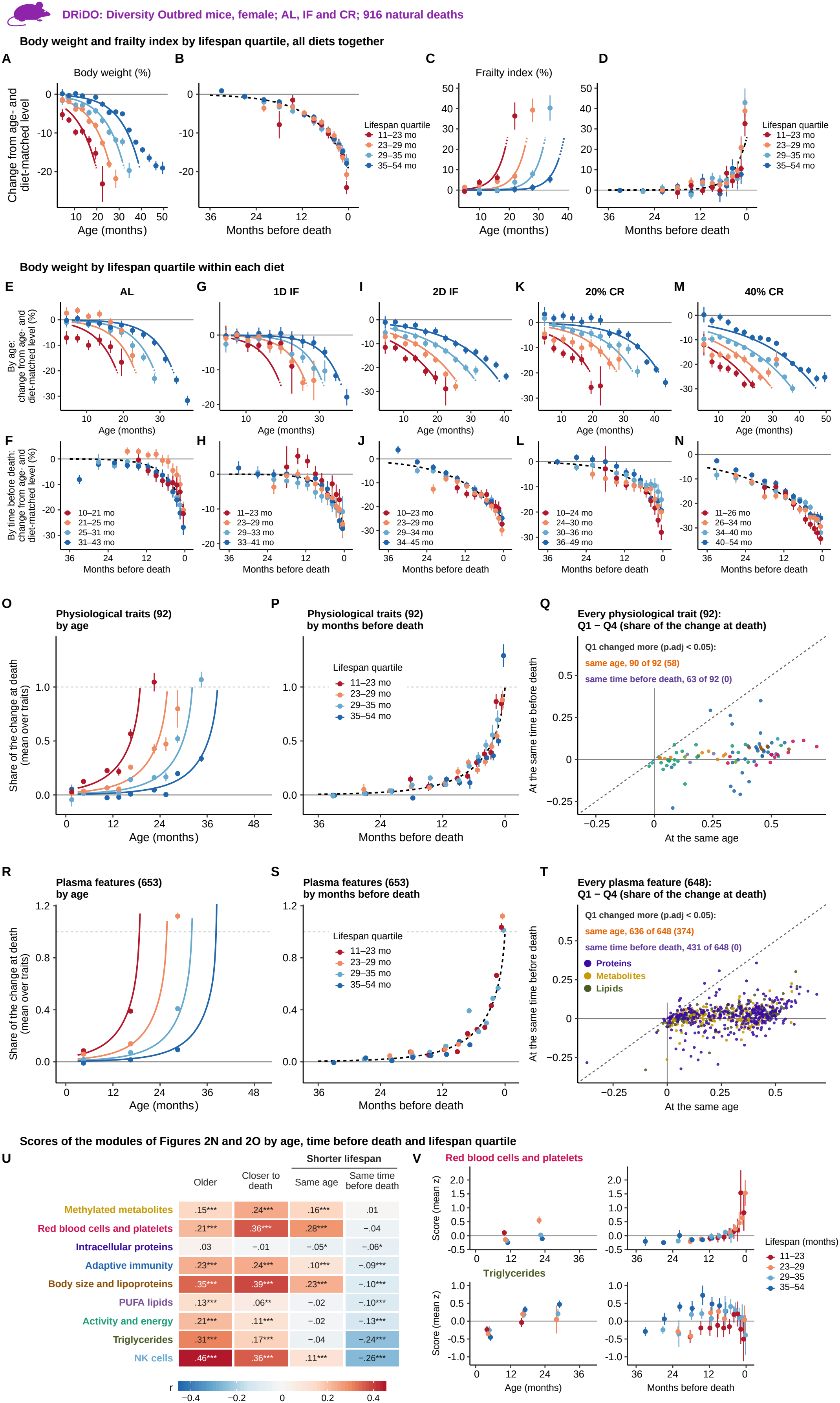
The changes of every physiological trait and of every plasma feature with an average onset of terminal decline separate by age and superimpose by time before death, and co-varying modules follow time before death, age or both. (A–D) Change of body weight (A and B) and of the frailty index (C and D) from the age- and diet-matched level (%, as in Figures 2B and 2D) by lifespan quartile (11–23, 23–29, 29–35 and 35–54 months; key in B and D), by age (A and C) and by months before death (B and D). Points, means (± SEM) in 3-month age bins (body weight) or at each test (frailty index) and in bins of time before death, with at least 10 measurements; lines, fitted terminal change for the median lifespan of each quartile (by age) and for all mice (by time before death), dotted where extrapolated beyond the latest bin. n = 881 mice. (E–N) Change of body weight from the age- and diet-matched level (%) by age (E, G, I, K and M) and by months before death (F, H, J, L and N) in AL (E and F), 1D IF (G and H), 2D IF (I and J), 20% CR (K and L) and 40% CR (M and N) mice, by lifespan quartiles defined within each diet among the mice with DXA scans (keys in the lower panels); lines as in (A)–(D), from the terminal change fitted to each diet with its own τ (5.5, 5.0, 13, 9.5 and 21 months). n = 182 (AL), 170 (1D IF), 178 (2D IF), 181 (20% CR) and 174 (40% CR) mice. (O and P) All 92 traits with an onset within the measured range, taken together, by lifespan quartile (key in P), by age (O) and by months before death (P). For each trait, values minus the fitted non-terminal part of the model were divided by its average change at death (0, age- and diet-matched level; 1, average change at death, in the direction of the trait’s own change). Points, mean over traits of the means of each trait, in 3-month age bins (O) and in the bins of time before death of Figure 2 (P), bins with at least 10 measurements of a trait and with at least 15% of the traits; bars, SEM over traits; lines, mean over traits of the fitted change, for the median lifespan of each quartile (O) and for all mice (P, black dashed). (Q) Q1 − Q4 of each trait (Figure 3A) at the same age (x axis) and at the same time before death (y axis); dashed line, equal. (R and S) All 653 plasma features with an onset within the measured range, taken together, as in (O) and (P) (key in S). Plasma was sampled at about 5.5, 16.6 and 28.5 months of age, so the quartiles meet at fewer ages and times before death. (T) Q1 − Q4 of each plasma feature with both estimates (648; Figure 3B), as in (Q); colors, proteins, metabolites and lipids. (U) Correlation of the score of each module of Figures 2N and 2O with older age and with fewer months before death (all mouse-samples), and with shorter lifespan, scored from 1 for the longest-lived to 4 for the shortest-lived of the four lifespan quartiles (as in A–D), at the same age (3-month age bins) and at the same time before death (bins of Figure 2). Score: the values of the members at the three plasma samples (physiological tests assigned to the nearest sample within 7 months, as for the modules), standardized within trait and diet over all ages (plasma, within diet and weekday of collection), each member signed by its loading on the first principal component of the correlations between the module’s members, averaged over the members measured in that mouse and sample (at least half of them) and oriented to rise with age. Pearson r over mouse-samples (for the quartile columns, both variables centered within bins); p from the slope with standard errors clustered by mouse, Benjamini–Hochberg across the 36 tests (*, p.adj < 0.05; **, p.adj < 0.01; ***, p.adj < 0.001). Modules ordered by the last column. n = 1,535–2,210 mouse-samples of 878–916 mice per module. (V) Score of the red blood cells and platelets module (top) and of the triglycerides module (bottom) by lifespan quartile (key), by age (left; 3-month age bins) and by months before death (right; bins of Figure 2); means with 95% CI, bins with at least 10 mouse-samples. n = 857–916 mice per trait (O and Q) and 90–916 per plasma feature (R and T). The quartile differences and the module scores are given in Table S2.

**Figure S6.**
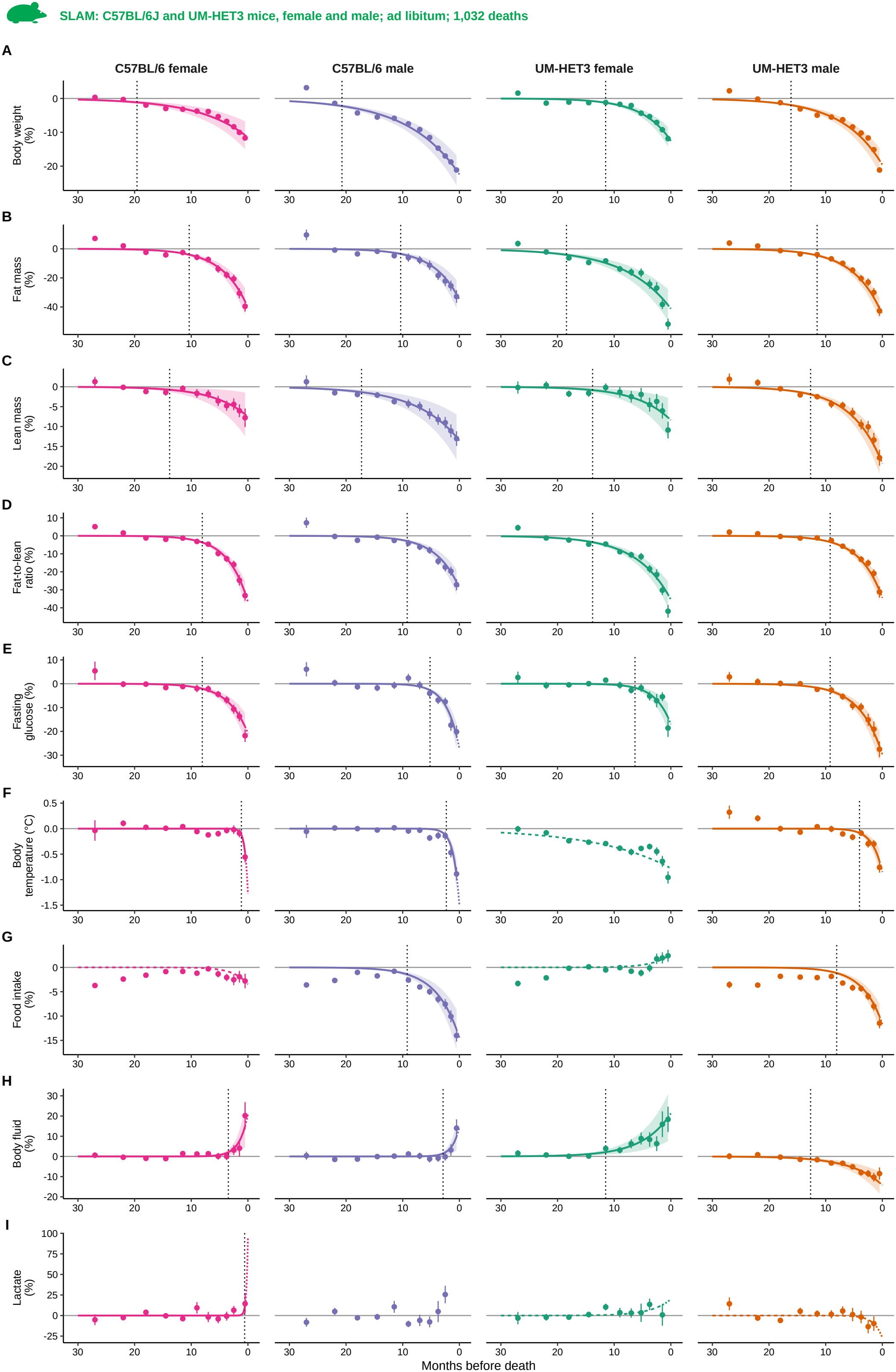
Average terminal changes of the nine SLAM parameters by strain and sex. (A–I) Change of body weight (A), fat mass (B), lean mass (C), fat-to-lean ratio (D), fasting glucose (E), body temperature (F), food intake (G; cage averages), body fluid (H; NMR fluid mass) and lactate (I) before death in C57BL/6 females, C57BL/6 males, UM-HET3 females and UM-HET3 males (columns, left to right), fitted separately in each group as in Figures 3C–3H, as % of the group’s age-matched level in the last 6 months of life, except body temperature (°C); the four groups share the y axis of each parameter. A parameter with a terminal change in any group is shown for all groups. Points, lines and band as in Figure 3C; dotted vertical line, onset of the average change; dashed line without band, no terminal change in that group (body temperature in UM-HET3 females: τ = 13 months, change at death −0.78 °C, 95% CI −1.60 to +0.04; food intake in C57BL/6 and UM-HET3 females; lactate in all groups except C57BL/6 females). n = 261, 252, 233 and 271 mice for body weight; 259–260, 247–249, 230–231 and 263–268 for the NMR traits and fasting glucose. Full statistics are given in Table S3.

**Figure S7.**
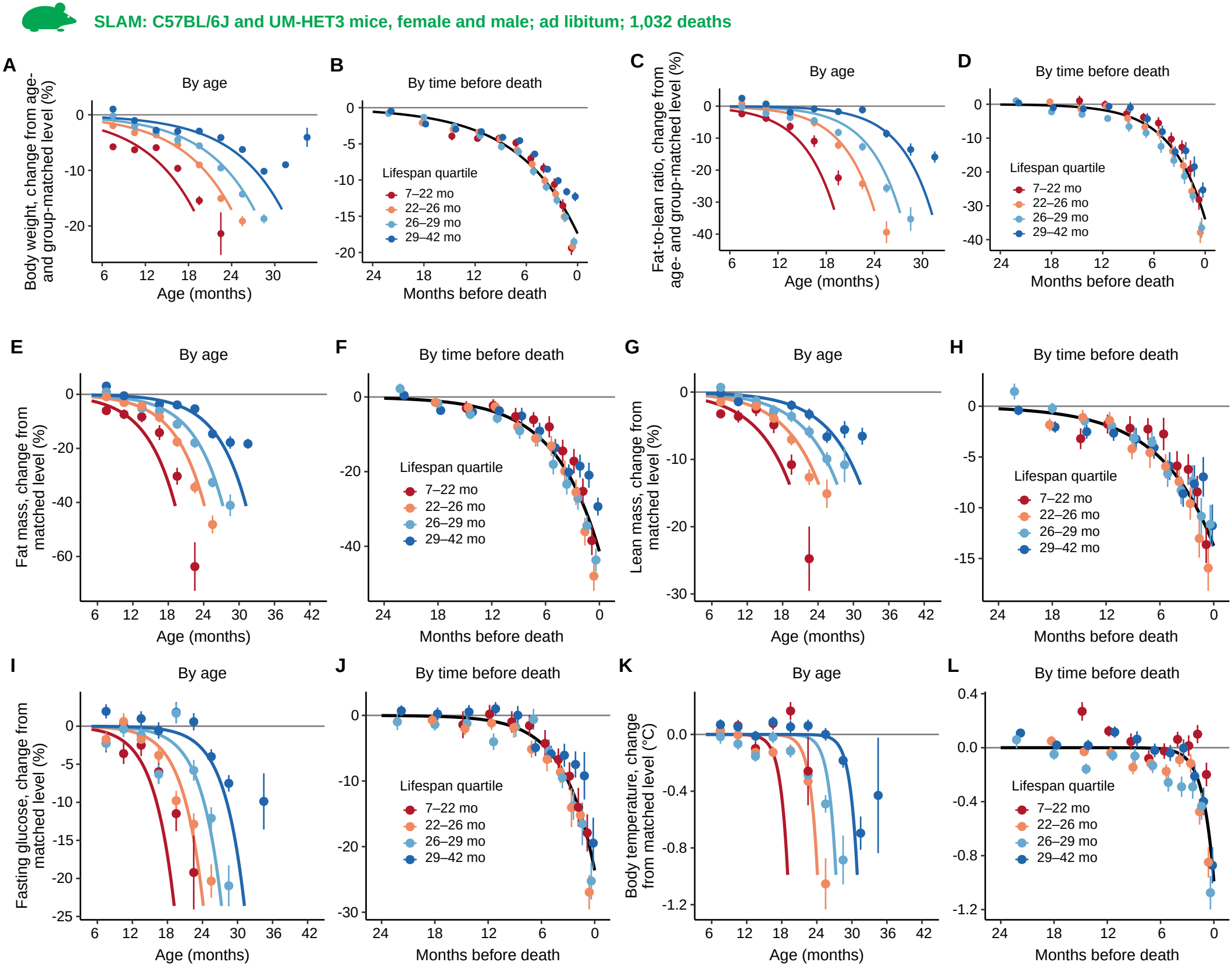
Longer-lived SLAM mice reach the same states later: body weight, body composition, fasting glucose and body temperature by lifespan quartile. (A–D) Change of body weight (A and B) and of the fat-to-lean ratio (C and D) from the age-, strain- and sex-matched level (%, as in Figures 3C–3H) by lifespan quartile (7–22, 22–26, 26–29 and 29–42 months; key in B and D), by age (A and C) and by months before death (B and D). Points, means (± SEM) in 3-month age bins and in bins of time before death, with at least 10 measurements; lines, fitted terminal change for the median lifespan of each quartile (A and C) and for all mice (B and D). n = 1,017 (A and B) and 1,005 (C and D) mice. (E–H) Fat mass (E and F) and lean mass (G and H), as in (A)–(D) (key in F and H); lines from the fits of Figures 3D and 3E. n = 1,005 mice. (I–L) Fasting glucose (I and J; %) and body temperature (K and L; °C), as in (A)–(D) (key in J and L); lines from the fits of Figures 3G and 3H. n = 1,002 (I and J) and 587 (K and L) mice. Full statistics are given in Table S3.

**Figure S8.**
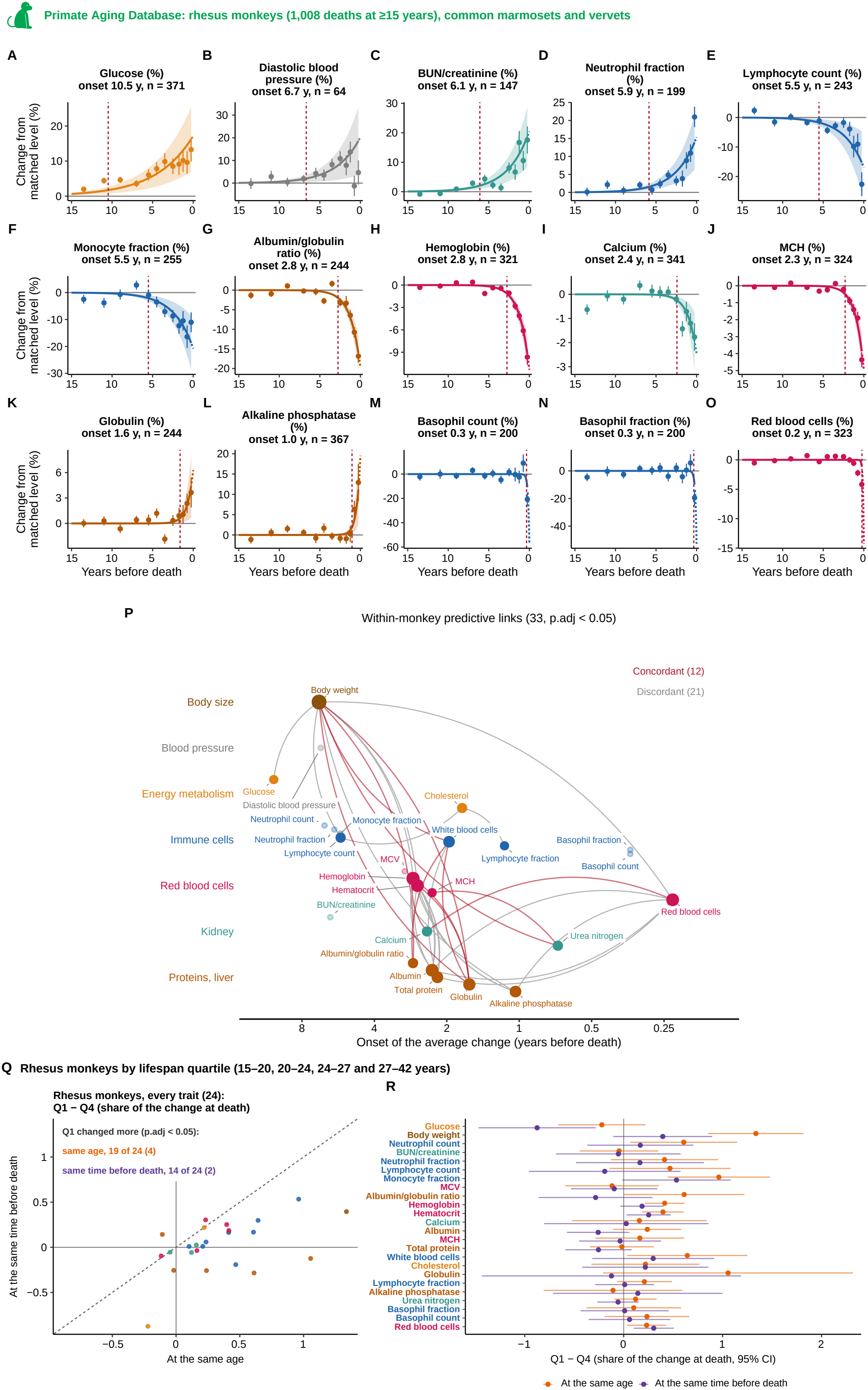
Terminal changes of the other blood measurements and of diastolic blood pressure in rhesus monkeys, within-monkey predictive links, and every measurement by lifespan quartile. (A–O) Change of each of the 15 measurements with a terminal change not shown in Figures 4A–4J (rhesus monkeys of Figure 4) from the monkey’s own trajectory without the terminal change, as % of the mean fitted age- and sex-matched level at the last measurement, by years before death, ordered by onset (number of monkeys under each name); points, lines and colors as in Figures 4A–4J. Fractions, % of white blood cells. (P) Within-monkey predictive links between measurements of different physiological groups, drawn as in Figure S4B: the 25 measurements with a terminal change (Figures 4A–4J and S8A–S8O), placed by the onset of their average change and group. Arrows, links: the deviation of measurement A predicted the change of measurement B 2–5 years later, beyond the previous value of B, sex, center, age and the time left before death (monkeys of 10 years or older; values averaged by year of age, as deviations from the mean of the same sex and center in the same 2-year age band; standard errors clustered by monkey), with p.adj < 0.05 (33 of the 281 pairs from different groups and assays tested in at least 100 monkeys, Benjamini–Hochberg across the 281); red, concordant (12); gray, discordant (21). n = 190–275 monkeys per linked pair. The blood count and the chemistry panel come from the same blood draw; with the previous value of B taken from the 2 years before A instead, never from the draw of A, all 33 links kept their sign and 16 stayed at p.adj < 0.05. Every pair tested is given in Table S4B. (Q and R) Every rhesus measurement with a terminal change except diastolic blood pressure (24 of the 25; too few monkeys) by lifespan quartile (15–20, 20–24, 24–27 and 27–42 years, quartiles of the monkeys with body weights): Q1 − Q4, as in Figure 3A, of the change from the monkey’s own trajectory divided by the average change at death, at the same age (2-year age bins) and at the same time before death (bins of years before death), cells with at least 20 measurements, standard errors clustered by monkey. (Q) Each measurement at the same age (x axis) and at the same time before death (y axis); dashed line, equal; colors, physiological groups as in Figure 4K. (R) Each measurement with 95% CI, ordered by onset (earliest at the top). At the same age, the shortest-lived quartile had changed more in 19 of the 24 measurements (p.adj < 0.05 in 4: body weight, hematocrit, hemoglobin and monocyte fraction), and at the same time before death in 14 (p.adj < 0.05 in 2: red blood cells, more, and glucose, less); Benjamini–Hochberg across the 24. n = 140–900 monkeys per measurement. Full statistics are given in Table S4.

**Figure S9.**
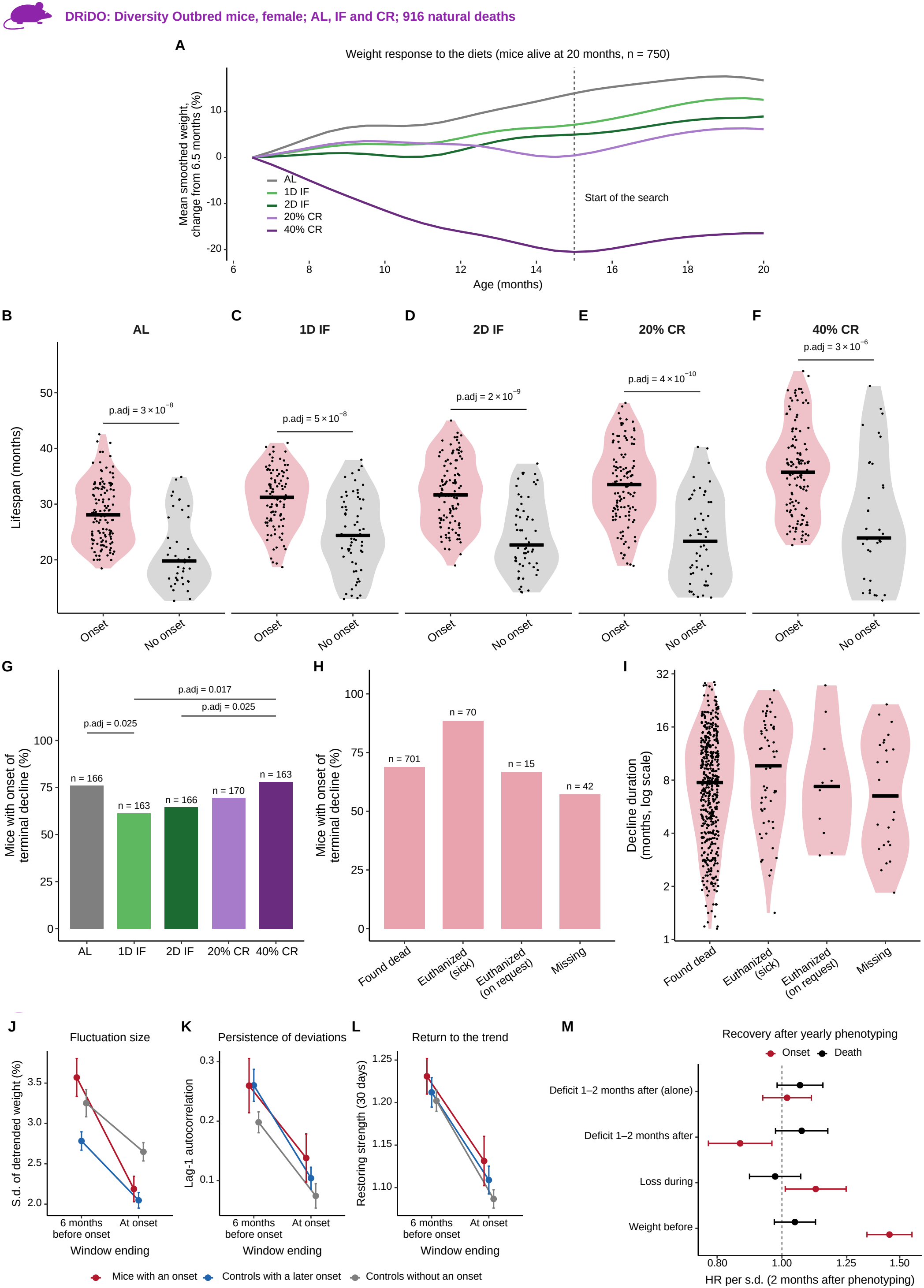
Lifespan, type of death and the onset of terminal decline in DO mice. (A) Mean smoothed body weight by diet as % change from 6.5 months of age, in mice alive at 20 months (n = 750; smoothed as in Figure 5A, from 6 months of age); dashed line, start of the search for the onset at 15 months of age, when the weight response to the diets had settled. (B–F) Lifespan of mice with and without an onset in AL (B), 1D IF (C), 2D IF (D), 20% CR (E) and 40% CR (F) mice. p.adj, Wilcoxon rank-sum test in each diet, Benjamini–Hochberg across the five diets. n = 126 and 40 (AL), 100 and 63 (1D IF), 107 and 59 (2D IF), 118 and 52 (20% CR) and 127 and 36 (40% CR) mice with and without an onset. (G) Percentage of mice with an onset in each diet (n above bars; mice with an onset or no onset). The percentage differed between diets (χ^2^ test, p = 0.003); brackets, pairs with p.adj < 0.05 (Fisher’s exact test, Benjamini–Hochberg across the 10 pairs; mice treated as independent because onset did not cluster within housing boxes). (H) Percentage of mice with an onset by how the mouse died (n above bars): found dead; euthanized because sick; euthanized on request; missing. (I) Decline duration by how the mouse died, in mice with an onset (log scale); n = 482 (found dead), 62 (euthanized because sick), 10 (euthanized on request) and 24 (missing) mice. (J–L) DO mice with an onset at 21 months of age or later and at least five matched controls (n = 355), in windows ending 6 months before the onset and at the onset. Controls of each mouse: mice of the same diet, measured over the same ages, whose own onset (controls with a later onset; available for 271 mice) or death (controls without an onset; 352 mice) came more than 6 months after the window, averaged for each mouse. Body weights every 10 days, none recorded after the end of a window. Points, mean ± 95% CI clustered by housing box. (J) SD of log body weight around a Gaussian-kernel trend (SD 1 month) in a 3-month window, in %. (K) Lag-1 autocorrelation of the same deviations (weights 10 days apart). (L) Restoring strength: minus the slope of the 30-day change in weight on its deviation from a linear trend in a 6-month window (1, full return to the trend within 30 days). (M) Weight around the yearly phenotyping periods (first to last assay of the battery) in mice that had not reached their onset 2 months after the period (1,054 mouse-periods in 822 mice; 696 later onsets). Weight before, mean log weight in the month before the first assay; loss during, fall to the lowest weight up to 1 month after the last assay; deficit, how far weight 1–2 months after the last assay stayed below the weight before. Hazard ratios per SD (within diet and period) for the onset (death without an onset censored) and for death from a landmark 2 months after the period, from Cox models stratified by diet and period with standard errors clustered by box. Alone, deficit as the only predictor; other rows, one model with deficit, loss and weight before. Violins, distribution; black bars, median; points, individual mice. Agreement of the onset rule with visual review is given in Table S5A, and full statistics in Tables S5B and S5C.

**Figure S10.**
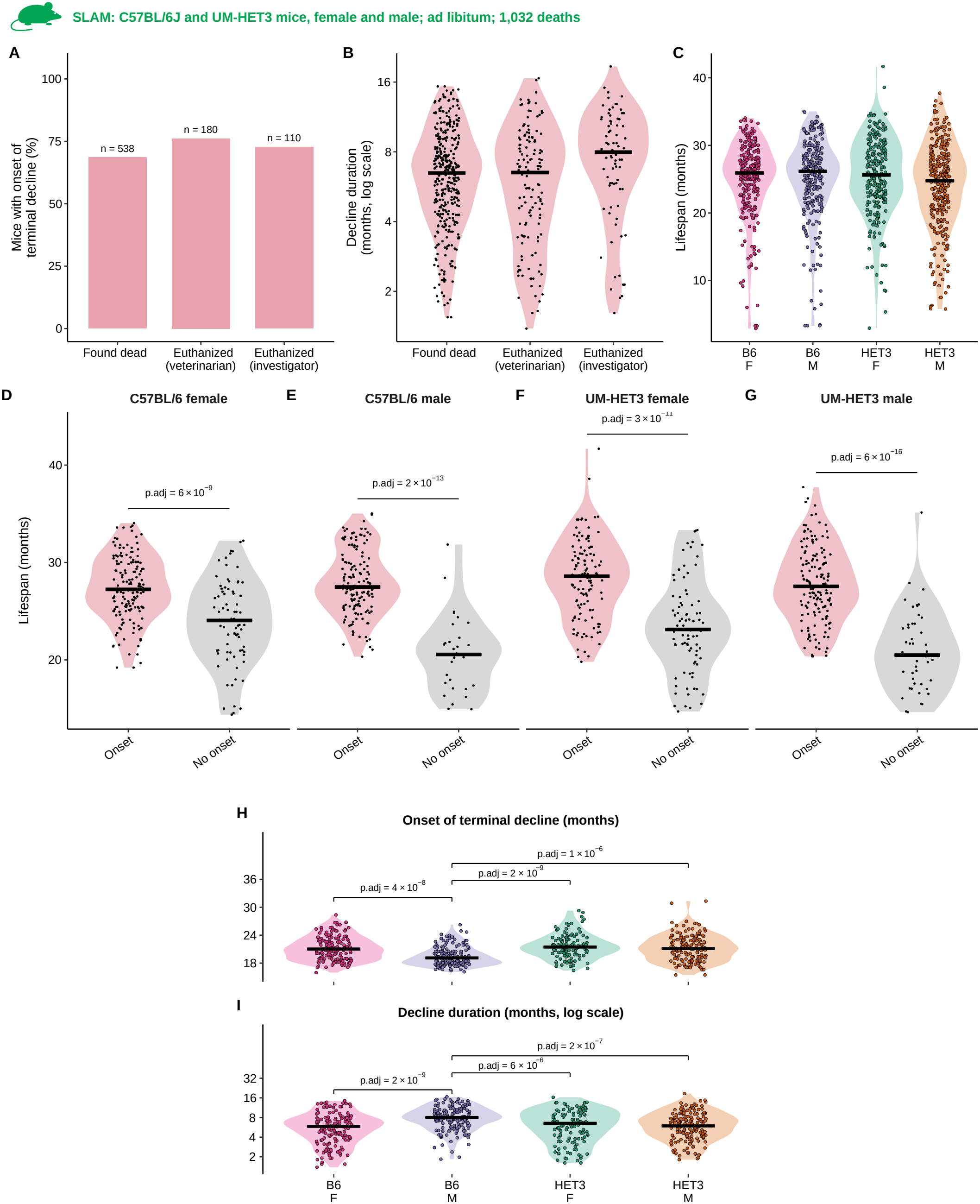
Lifespan, type of death and the onset of terminal decline in SLAM mice. (A) Percentage of mice that died with an onset, by how the mouse died (n above bars; mice with an onset or no onset): found dead; euthanized at the request of the veterinarian (including culled); euthanized at the request of the investigator. Mice sent for pathology were censored. (B) Decline duration by how the mouse died, in mice with an onset (log scale); n = 369 (found dead), 137 (veterinarian) and 80 (investigator) mice. (C) Lifespan of mice that died, by strain and sex (n = 266, 257, 235 and 274); no pair differed (linear models with standard errors clustered by cage, p.adj ≥ 0.12, Benjamini–Hochberg across the six pairs). (D–G) Lifespan of mice that died with and without an onset in C57BL/6 females (D), C57BL/6 males (E), UM-HET3 females (F) and UM-HET3 males (G); p.adj, Wilcoxon rank-sum test in each group, Benjamini–Hochberg across the four groups. n = 159 and 77 (C57BL/6 female), 152 and 31 (C57BL/6 male), 119 and 85 (UM-HET3 female) and 156 and 49 (UM-HET3 male) mice with and without an onset. (H and I) Onset (H) and decline duration (I; log scale) by strain and sex; brackets, pairwise differences with p.adj < 0.05 (linear models with standard errors clustered by cage; decline duration on the log scale; Benjamini–Hochberg across the six pairs). n = 159 (C57BL/6 female), 152 (C57BL/6 male), 119 (UM-HET3 female) and 156 (UM-HET3 male) mice with an onset. Violins, distribution; black bars, median; points, individual mice. Full statistics are given in Table S5E.

**Figure S11.**
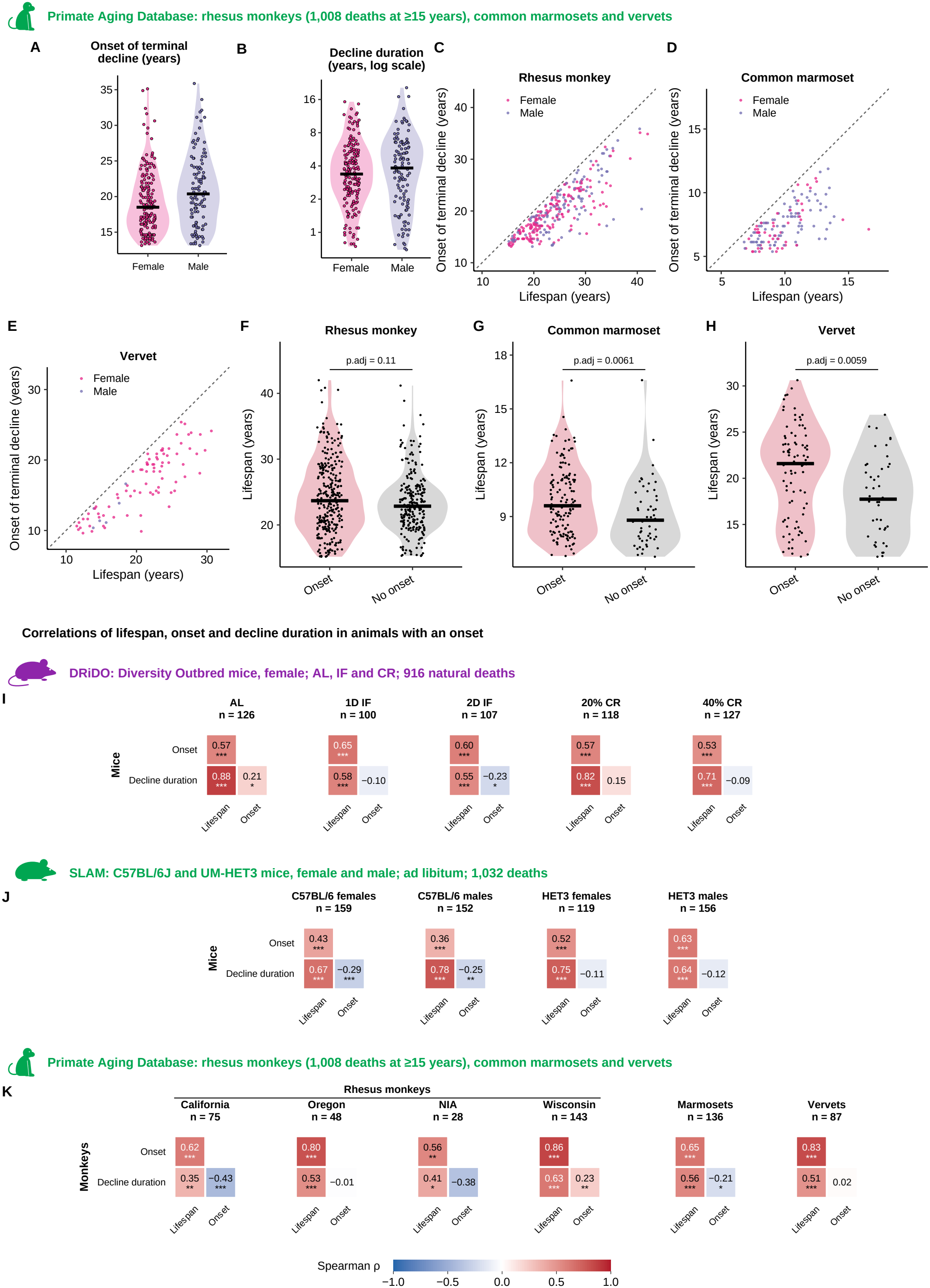
Individual onsets in monkeys, and how lifespan, onset and decline duration relate in mice and monkeys. (A and B) Onset (A) and decline duration (B; log scale) by sex in rhesus monkeys; the sexes did not differ significantly (onset, p.adj = 0.066; decline duration, p.adj = 0.88; linear models with center, Benjamini–Hochberg adjusted). n = 176 females and 118 males. (C) Age at onset (search from 12.5 years of age) vs lifespan in individual rhesus monkeys (pink, females; purple, males); dashed line, identity; n = 176 females and 118 males. Examples of individual trajectories are shown in Figure 5I. (D and E) Age at onset vs lifespan in individual common marmosets (D; n = 136) and vervets (E; n = 87), as in (C). (F–H) Lifespan of monkeys with and without an onset in rhesus monkeys (F), common marmosets (G) and vervets (H). p.adj, Wilcoxon rank-sum test in each species, Benjamini–Hochberg across the three species. n = 294 and 244 (rhesus monkeys), 136 and 52 (common marmosets) and 87 and 45 (vervets) with and without an onset. (I–K) Spearman correlations of lifespan, age at onset and decline duration in animals with an onset: DO mice in each diet (I), SLAM mice in each strain and sex (J), and rhesus monkeys at the California, Oregon and Wisconsin National Primate Research Centers and the National Institute on Aging (NIA), common marmosets and vervets of the Primate Aging Database (K). Because lifespan is the sum of onset and decline duration, their correlations with lifespan are partly built in. n, number of animals with an onset; numbers, Spearman ρ; color, sign and size of ρ; asterisks, Benjamini–Hochberg adjusted within each panel (*p.adj < 0.05, **p.adj < 0.01, ***p.adj < 0.001). The same correlations in people are shown in Figure S14I. Violins, distribution; black bars, median; points, individual monkeys. Full statistics are given in Table S5F.

**Figure S12.**
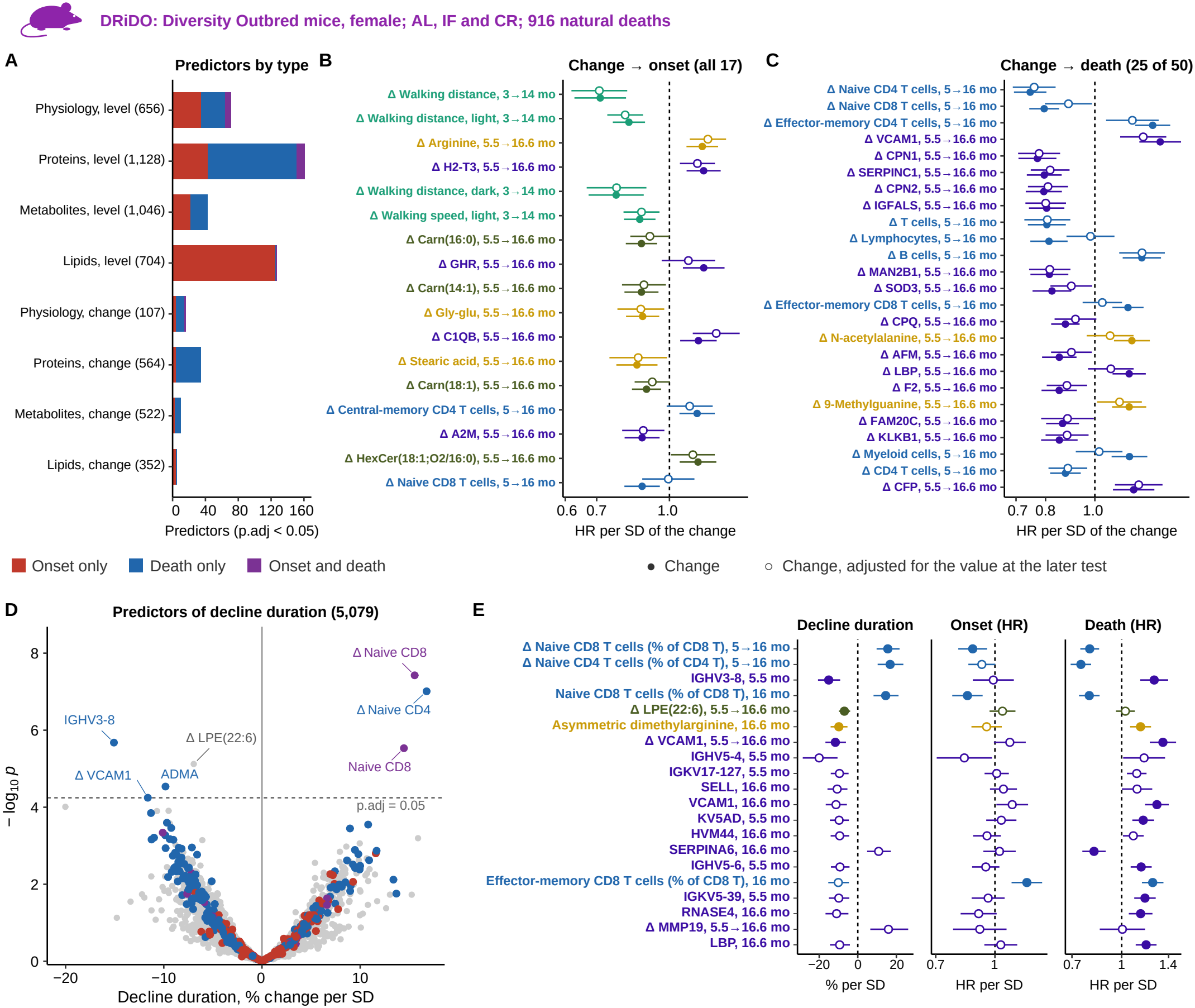
Predictors by type, changes between tests that predicted the onset or death, and predictors of decline duration in the DRiDO study. (A) Number of predictors of Figure 6A with p.adj < 0.05 for the onset only, death only or both, by type (number tested in parentheses; level, value at one test; change, change between consecutive tests). (B and C) Hazard ratios (95% CI) per SD of the change between consecutive tests for the onset (B; all 17 changes with p.adj < 0.05) and for death (C; the 25 of 50 changes with p.adj < 0.05 with the smallest p values), from the models of Figure 6A (filled) and adjusted for the value at the later test (open; key below); colors as in Figures 6B–6E. (D) Change in decline duration per SD increase of each of the 5,079 predictors of Figure 6A against its −log10 p: linear models of the logarithm of the time from onset to death with diet, among mice with an onset after the 17-month landmark, with standard errors clustered by box. Colors, p.adj < 0.05 for the onset only, death only or both, as in Figure 6A; dashed line, p.adj = 0.05 for decline duration (Benjamini–Hochberg across the 5,079 predictors); labels, the 7 predictors with p.adj < 0.05. (E) The 20 predictors with the smallest p values for decline duration (each trait or feature at the age, or between the ages, with the smallest p value): change in decline duration (% per SD, 95% CI) and hazard ratios (95% CI) for the onset and for death from the models of Figure 6A; colors as in Figures 6B–6E; filled symbols, p.adj < 0.05; open symbols, p.adj ≥ 0.05. Hazard ratios above 1 mean that higher values go with an earlier onset or earlier death. ADMA, asymmetric dimethylarginine; LPE, lysophosphatidylethanolamine; other abbreviations as in Figure 6. The full results are given in Table S6A.

**Figure S13.**
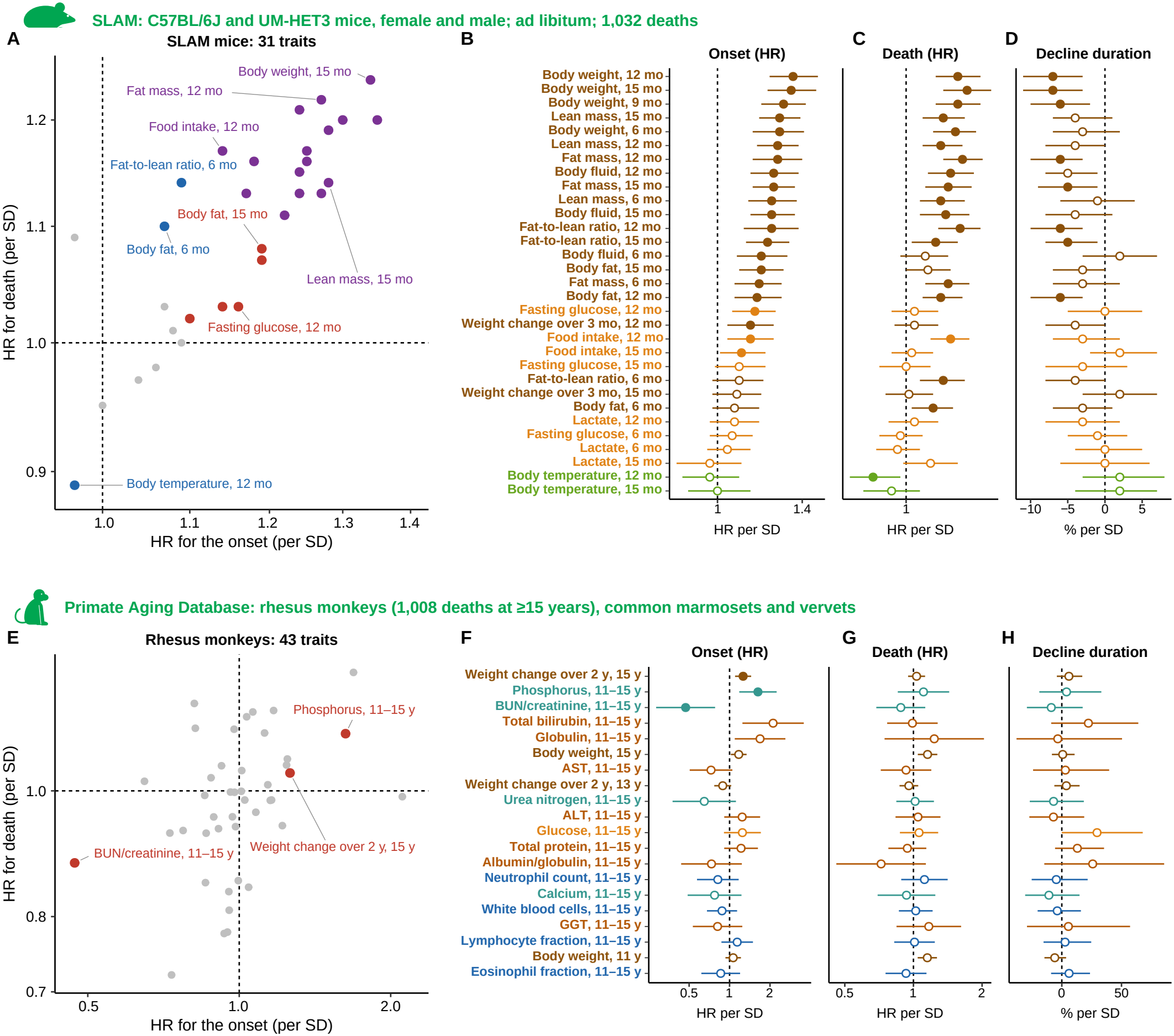
Predictors of the onset, lifespan and decline duration in SLAM mice and rhesus monkeys. (A) Hazard ratios per SD increase of each of 31 traits in SLAM mice that died, for the onset of terminal decline and for death: Cox models (one trait per model) of time from a 17-month landmark, stratified by strain and sex, with standard errors clustered by cage and traits standardized within strain and sex (789 mice and 572 onsets after the landmark; 363–779 mice per trait). Colors as in Figure 6A, p.adj < 0.05 (Benjamini–Hochberg across the 31 traits) for onset only (5), death only (3) or both (16); labels, four traits significant for both outcomes, two significant for onset only and the three significant for death only. (B–D) Hazard ratios (95% CI) for onset (B) and death (C) and change in decline duration (D; % per SD, 95% CI; linear models of the logarithm of the time from onset to death with strain and sex, among mice with an onset after the landmark) for all 31 SLAM traits, sorted by the effect on onset; colors, physiological groups as in Figure 2; filled symbols, p.adj < 0.05 (8 traits for decline duration); open symbols, p.adj ≥ 0.05. (E) Hazard ratios per SD increase of each of 43 traits measured before 15 years of age in rhesus monkeys of the Primate Aging Database (body weight at 11, 13 and 15 years and its change over the 2 years before 13 and 15 years; every other measurement, the mean of the values between 11 and 15 years; measurements with at least 50 monkeys; right-skewed measurements on the log scale), for the onset and for death: Cox models of time from a 15-year landmark, stratified by center and sex, with traits standardized within center and sex and robust standard errors (489 monkeys and 245 onsets after the landmark; 50–448 monkeys per trait). Colors as in Figure 6A, p.adj < 0.05 (Benjamini–Hochberg across the 43 traits) for onset only (3); no trait was significant for death (body weight at 11 and 15 years and hemoglobin, p.adj = 0.07); labels, the three significant traits. (F–H) Hazard ratios (95% CI) for onset (F) and death (G) and change in decline duration (H; linear models of the logarithm of the time from onset to death with center and sex, among monkeys with an onset after the landmark) for the 20 monkey traits with the smallest p values for the onset, in the same order; colors, physiological groups as in Figures 2 and 4; filled symbols, p.adj < 0.05; open symbols, p.adj ≥ 0.05 (no trait for decline duration). Hazard ratios above 1 mean that higher values go with an earlier onset or earlier death. Traits are shown with the age at measurement (months in mice, years in monkeys). AST and ALT, aspartate and alanine aminotransferase; GGT, γ-glutamyl transferase; BUN, blood urea nitrogen; body fluid, NMR fluid mass. The full results are given in Tables S6B and S6C.

**Figure S14.**
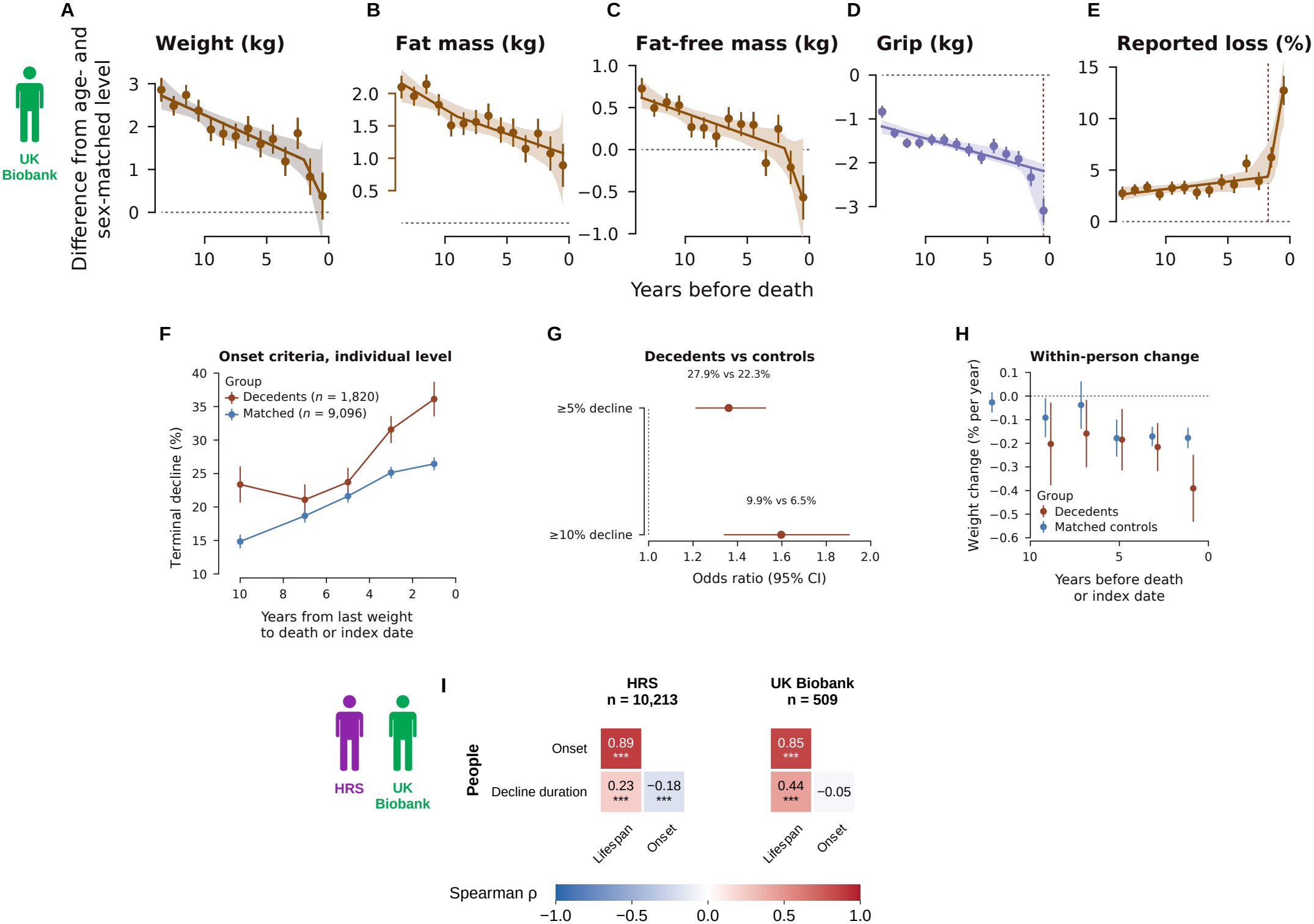
Terminal changes and individual declines in the UK Biobank, and how lifespan, onset and decline duration relate in people. (A–E) Difference of body weight (A), impedance fat mass (B), fat-free mass (C), grip strength (better hand; D) and self-reported weight loss over the preceding year (E) from the age- and sex-matched level of participants with no recorded death, by years before death (assessment-center measurements; deaths to 19 December 2022, deaths from external causes excluded). Points, lines and colors as in Figures 7A–7E; dotted red line, where the decline steepens (D and E). n = 43,386 decedents with 45,519 measurements. (F) Percentage of decedents and matched controls with a terminal decline (± SEM), by the time from the last weight to death or to the index date; onset rule and matching as in Figure 7, with a window of 3% around the peak for measured weights; n = 1,820 matched decedents (of the 1,822 with at least two measured weights) and 9,096 matched controls. (G) Mantel–Haenszel odds ratios (95% CI) for a decline of at least 5% and of at least 10% in decedents vs matched controls across the 1,820 matched sets; percentages above each estimate, prevalence in decedents and controls. (H) Within-person rate of weight change between consecutive visits (% per year; means with 95% CI, 1.96 × SEM), placed at the later of the two visits, by time before death or before the index date. (I) Spearman correlations of lifespan, age at onset and decline duration in decedents of the Health and Retirement Study (HRS) and the UK Biobank with an onset (a fall of at least 5% from the peak). Onset, the last weight within 5% (HRS, self-reported) or 3% (UK Biobank, measured) of the person’s peak; in the UK Biobank the onset falls on an assessment visit, and visits were 4 to 9 years apart. Numbers, Spearman ρ; color, sign and size of ρ; asterisks, Benjamini–Hochberg adjusted (*p.adj < 0.05, **p.adj < 0.01, ***p.adj < 0.001); n, number of decedents with an onset. The same correlations in mice and monkeys are shown in Figures S11I–S11K.

**Figure S15.**
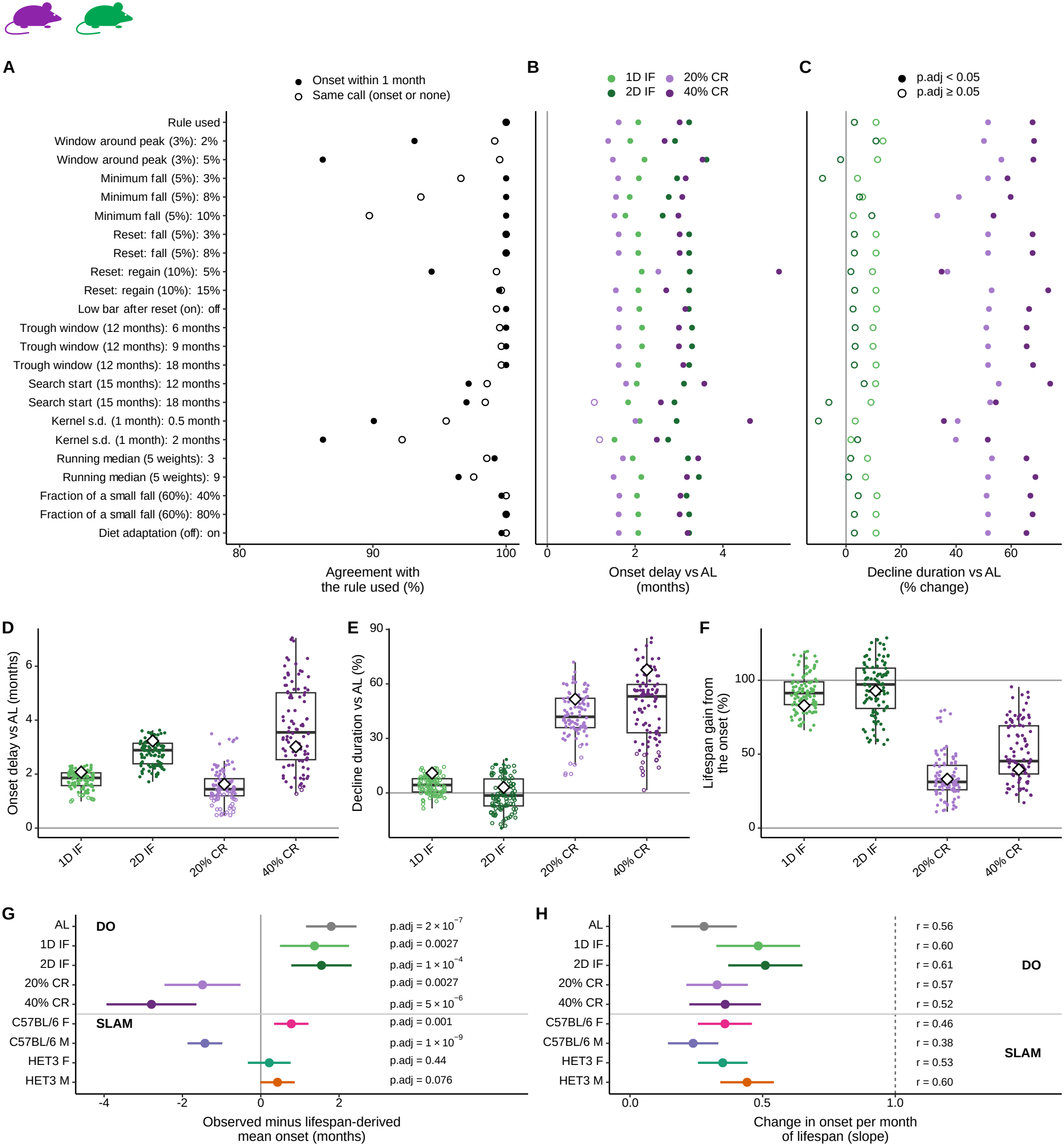
The onset is robust to the parameters of the rule and is not a fixed time before death. (A–C) DO mice (863 analyzed) with each parameter of the onset rule changed one at a time (value used in parentheses). (A) Agreement with the rule used: mice given the same call (onset or no onset), among mice with an onset or no onset under both versions, and mice whose onset was within 1 month of that under the rule used, among mice with an onset under both. (B) Difference in mean onset between each DR diet and AL. (C) Difference in decline duration between each DR diet and AL (% change in the geometric mean). (D–F) 100 random combinations of all parameters (STAR Methods): difference in mean onset (D) and in decline duration (E) between each DR diet and AL, and share of the lifespan gain of mice with an onset that came from the later onset, ΔA/ΔL (F; equation (2)). Points, combinations; diamonds, rule used; boxes, median and interquartile range; whiskers, 1.5 times the interquartile range. In (B)–(E), filled symbols, p.adj < 0.05 (Benjamini–Hochberg across the ten pairs of diets; linear models with standard errors clustered by box); open symbols, p.adj ≥ 0.05. (G) Mean onset minus the onset expected from lifespan alone, in each DO diet and each SLAM strain and sex. The expected onset is the group’s mean lifespan minus the mean decline duration of all animals with an onset in the same study (9.1 months in DO, 6.9 months in SLAM), that is, the onset if every group declined for the same time. Means ± 95% CI, standard errors clustered by box or cage; p.adj, Benjamini–Hochberg within each study. (H) Change in onset per month of lifespan within each group (slope ± 95% CI, standard errors clustered by box or cage) and Pearson r; dashed line, slope of 1, expected if onsets were a fixed time before death. In (G) and (H), n = 578 DO and 586 SLAM mice with an onset.

**Figure S16.**
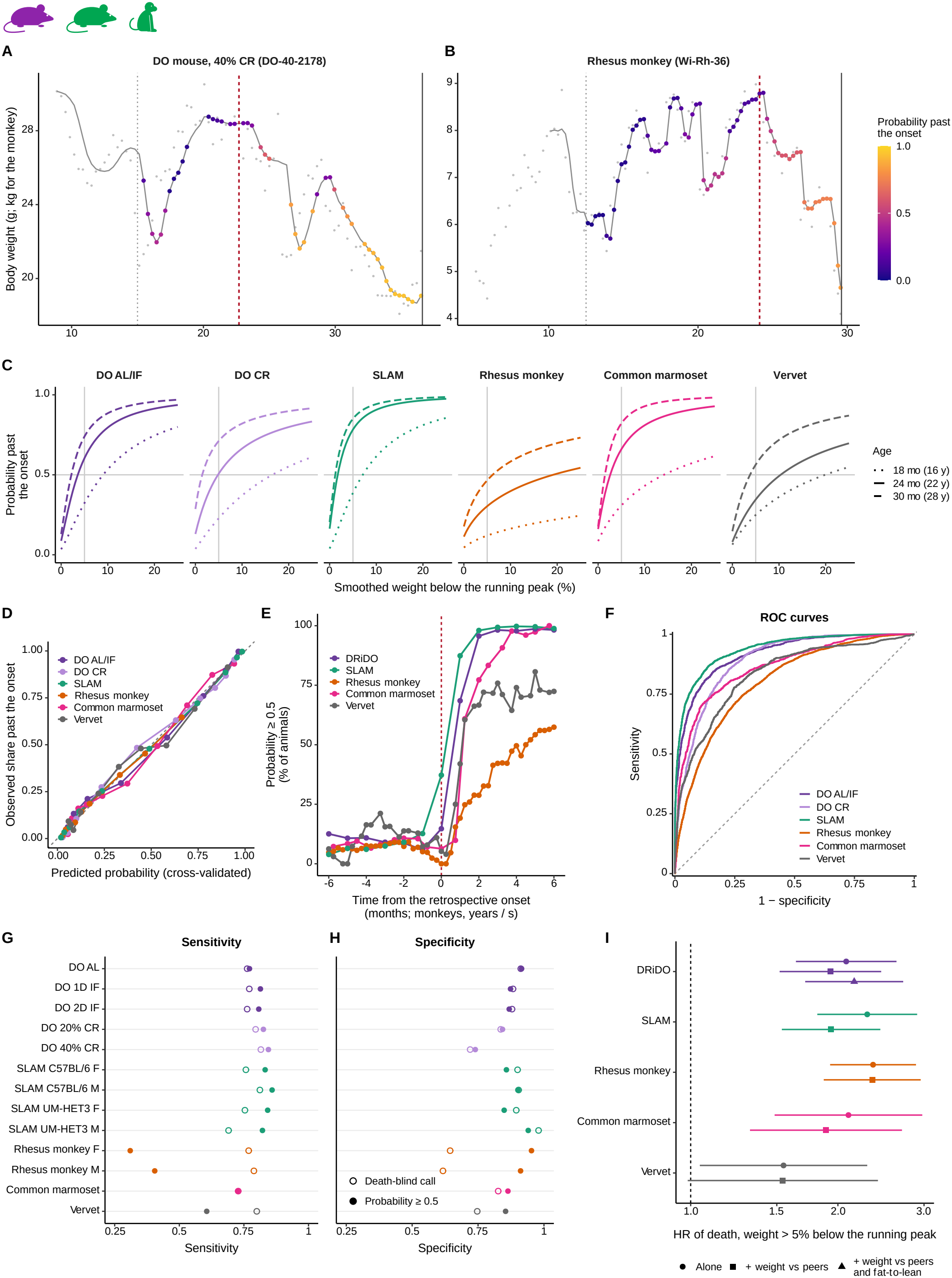
A death-blind reading of the onset in mice and monkeys. At each weighing, only the weights recorded up to that day were used: a trailing median of the last 5 (DRiDO) or 3 (SLAM and monkeys) log weights, then a one-sided Gaussian kernel (SD 0.5 month in mice and 0.125 s years in monkeys). Monitoring started where the retrospective search starts, at 15 months of age in mice and at 12.5 s years in monkeys (s = 1 for rhesus monkeys, 0.395 for common marmosets and 0.75 for vervets). The depth of smoothed weight below its running peak (reset by a regain of 10% after a fall of more than 5%, as in the retrospective rule) and age gave the probability of being past the onset, from a logistic regression of the state given by the retrospective rule on log(1 + depth), age, their product and age squared, fitted in each set of animals (DO mice on AL or IF, DO mice on CR, SLAM mice, rhesus monkeys, marmosets and vervets). The estimated onset is the last weighing at which smoothed weight was within 3% of the running peak. Animals with at least 12 weights: 878 DO mice (863 natural deaths), 1,864 SLAM mice (950 deaths), 959 rhesus monkeys (867 deaths), 221 marmosets (200) and 276 vervets (171). (A and B) Weight of one DO mouse (40% CR; A) and one rhesus monkey (B), drawn at random with a fixed seed among animals that died with a retrospective onset and had a fall of more than 5% below the running peak that was reversed before the onset (the monkey among those whose probability reached 0.5 after the onset). Gray points, weights; line, smoothed weight available on each day; colored points, probability of being past the onset at each weighing (model fitted to all animals of the set); dotted line, start of monitoring; red dashed line, retrospective onset; solid line, death. (C) Probability of being past the onset by depth below the running peak at three ages (18, 24 and 30 months in mice; 16, 22 and 28 years in rhesus monkeys, multiplied by s in marmosets and vervets), from the models fitted to all animals of each set (left to right, as above); vertical line, 5% below the peak; horizontal line, probability 0.5. (D–H) Landmarks every month from 15 months of age in mice and every quarter from 12.5 s years in monkeys, in animals with a retrospective onset or no onset weighed within the previous month (0.5 years in monkeys); probabilities cross-validated (fivefold, by animal). (D) Observed share of landmarks past the retrospective onset by decile of the predicted probability in each set; dashed line, identity. (E) Share of animals with a probability of at least 0.5 by time from the retrospective onset, in animals that died with an onset (monthly bins in mice; quarterly in monkeys, with time divided by s; bins with at least 20 animals); red dashed line, retrospective onset. (F–H) Receiver operating characteristic (ROC) curves of the cross-validated probability for the retrospective state (F) in each set, and sensitivity (G) and specificity (H) of a probability of at least 0.5 (filled) and of the death-blind call (open), by group, across landmarks; dashed line in (F), chance. The AUC with 95% CI from 300 bootstrap resamples of animals, the AUC of depth alone and all values of (G) and (H) are given in Table S5G. (I) Hazard ratios (95% CI) of death for smoothed weight more than 5% below the running peak (the death-blind call, ending when weight returned to within 3% of the peak or regained 10% from its low), from time-varying Cox models on the age scale; covariates at each weighing applied until the next weighing, and animals not weighed within 1 month (0.5 years in monkeys) before death or censoring censored at that point. Alone; with weight vs peers, smoothed weight relative to animals of the same group weighed at the same age (per SD); and in DRiDO also with the log fat-to-lean ratio at the last DXA scan relative to mice of the same diet in the same scan round (per SD). Strata: diet (DRiDO), strain and sex (SLAM), center and sex (rhesus monkeys) or sex (marmosets and vervets); standard errors clustered by housing box (DRiDO) or cage (SLAM), robust standard errors in monkeys.

**Figure S17.**
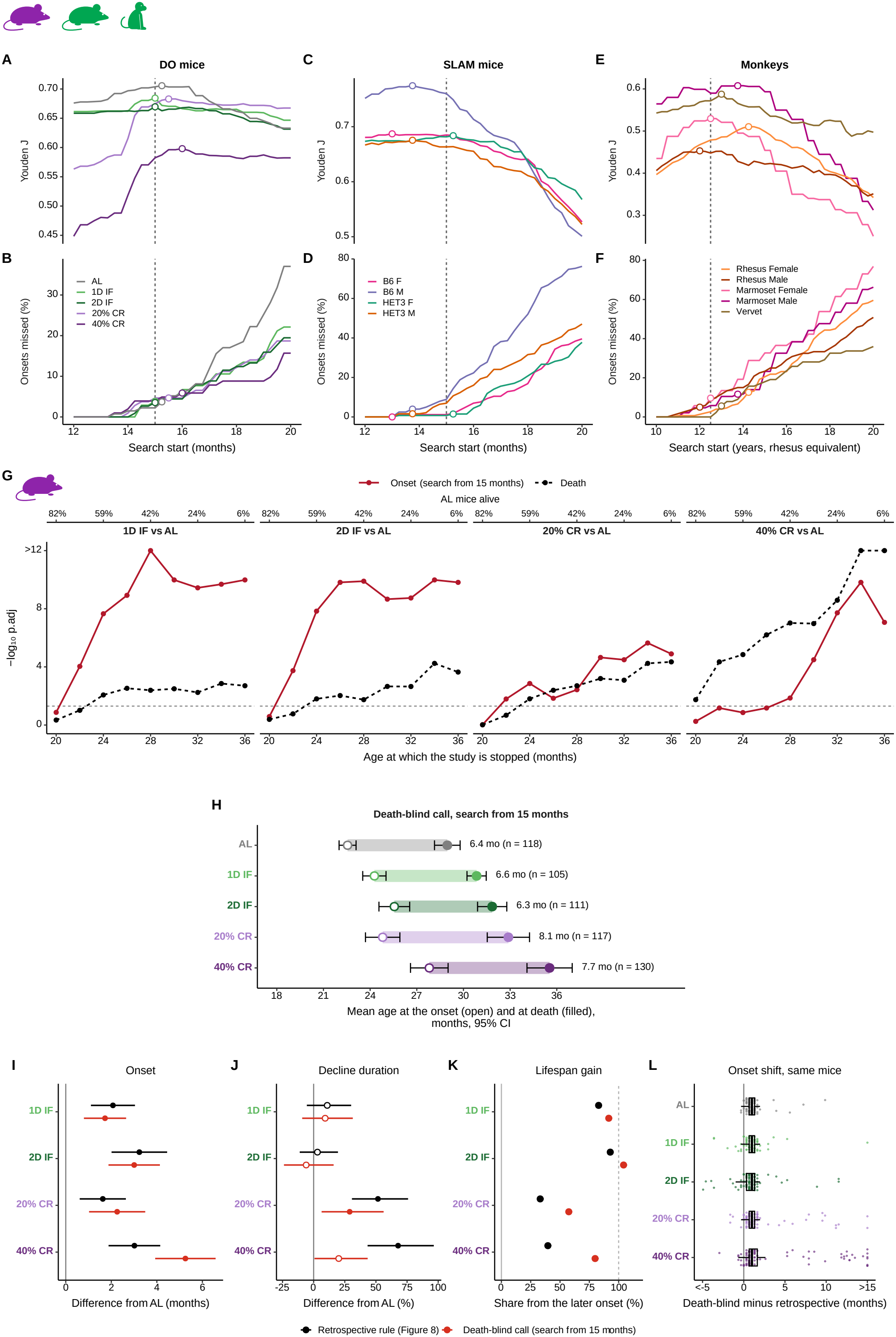
Dietary restriction: the start of the death-blind search, an interim analysis, and the death-blind call. (A–F) The death-blind call of Figure S16 (smoothed weight more than 5% below the running peak) rerun with monitoring from each start age on a grid of 12–26 months in mice and 10–22 years in monkeys (multiplied by s in marmosets and vervets), in steps of 0.25, with the same smoothed weights; no call could be made before the start. Each start was scored against retrospective onsets found with an early search (from 12 months in mice and 10 s years in monkeys), so that the start of the retrospective search did not decide the result. Youden J (A, C and E), sensitivity + specificity − 1 of the call against the retrospective state at landmarks from the early start (landmarks before the start counted as no call); onsets missed (B, D and F), share of retrospective onsets before the start. Groups: DO mice by diet (A and B), SLAM mice by strain and sex (C and D), and rhesus monkeys and marmosets by sex and vervets of both sexes (E and F); ages up to 20 shown. Dashed line, start used (15 months in mice, 12.5 years in monkeys); open circles, start with the highest J in each group. (G) The DRiDO study stopped at age T (878 mice). Onset of each mouse from the data available at T: in mice that died by T, the retrospective onset (death without an onset censored; mice still declining when the search started left out); in mice alive at T, the estimated onset when smoothed weight at T was more than 5% below the running peak, otherwise censored at T; search from 15 months. Each DR diet against AL (1D IF, 2D IF, 20% CR and 40% CR, left to right): Cox models of the onset and of death censored at T, standard errors clustered by housing box, Benjamini–Hochberg across the four diets and ten stop ages (20–36 months and the end of the study) within each endpoint. All hazard ratios with p.adj < 0.05 were below 1 (0.27–0.77). Top axis, share of AL mice alive at T; dashed line, p.adj = 0.05; values of −log10 p.adj above 12 are shown at 12. (H) Mean age at onset (open circles) and at death (filled circles), as in Figure 8G, with the onsets of the death-blind call: DO mice that died with smoothed weight more than 5% below the running peak at their last weighing, with the onset at the estimated onset of that call (search from 15 months; onsets within 2 months of the first monitored weighing left out, as in the retrospective rule); n = 118, 105, 111, 117 and 130 for AL, 1D IF, 2D IF, 20% CR and 40% CR. Whiskers, 95% CI (standard errors clustered by housing box); numbers, mean decline duration. (I and J) Difference from AL in mean onset (I) and in decline duration (J; % change in the geometric mean) with the retrospective rule (Figure 8; n = 578 mice with an onset) and with the death-blind call (mice of H); bars, 95% CI; filled symbols, p.adj < 0.05 (Benjamini–Hochberg across the ten pairs of diets; linear models with standard errors clustered by box; decline duration on the log scale); open symbols, p.adj ≥ 0.05. (K) Share of the lifespan gain of mice with an onset that came from the later onset, ΔA/ΔL (equation (2)), with the retrospective rule and with the death-blind call; dashed line, 100%. (L) Death-blind onset minus retrospective onset in mice with both (n = 112, 96, 100, 108 and 117); points, individual mice; boxes, median and IQR; differences beyond −5 and 15 months are shown at the axis limits. The death-blind onset came a median of 1.0 month later in every diet. Full statistics are given in Table S7.

